# Chemerin system and energy metabolism in mule ducks: focus on RARRES2 sequence features

**DOI:** 10.64898/2026.12.14.773779

**Authors:** Lisa E. Bluy, Mathilda Walch, Laure Gress, Pamela Pawua, Mireille Morisson, Joëlle Dupont, Cécile MD Bonnefont

**Author notes:** Corresponding author: Cécile Bonnefont. co-last authors (Joëlle Dupont, Cécile MD Bonnefont).

## Abstract

Chemerin, encoded by the *RARRES2* gene, regulates glucose and lipid metabolism. It is linked to obesity and related diseases like non-alcoholic fatty liver disease (NAFLD) in humans, where circulating chemerin levels are elevated. While the chemerin system (chemerin and its receptors) is well-described in humans and chickens, data on ducks remain scarce. This study investigated *RARRES2* gene expression and plasma chemerin levels in mule ducks, the sterile offspring of female common ducks (*Anas platyrhynchos*) and male Muscovy ducks (*Cairina moschata*) used for fatty liver production, during the rearing and overfeeding periods based on their fattening status. We also assessed whether plasma chemerin could serve as a non-invasive biomarker for fatty liver quality. In the first experiment, three groups of twelve ducks each were evaluated at three different developmental stages (newly hatched, non-overfed and overfed). In a second experiment, four groups of twelve ducks each were monitored at four different time points throughout a 12-day overfeeding period. Plasma chemerin levels significantly increased during the overfeeding period, in line with lipid metabolism shifts similar to those observed in human NAFLD. Notably, chemerin levels correlated strongly with liver weight (r = 0.91, p < 0.05). In ducks overfed during 12 days, plasma chemerin also correlated with one of the main fatty liver quality parameter: the technological cooking yield of the fatty liver, suggesting that chemerin is a promising predictor of fatty liver quality. Concurrently, hepatic expression of the two chemerin receptors, *CMKLR1* and *GPR1*, increased during overfeeding. Furthermore, we sequenced the *RARRES2* gene in *Cairina moschata* and identified three characteristics shared by ducks and chickens: i) high GC content, ii) G-quadruplex (G4) motif presence, and iii) guanine/cytosine stretches forming stable intrachain secondary structures. Additionally, we identified a duck-specific feature: a long sequence containing repeated cytosine stretches upstream of exon 1. We hypothesized this sequence regulates *RARRES2* gene expression in ducks, explaining a major finding of our study: the correlation between fattening status and plasma chemerin is positive in ducks, but negative in chickens.

**Implications:** Chemerin, the product of the *RARRES2* gene, plays a role in lipid metabolism. Our study aimed to analyze the chemerin in mule ducks, which are the offspring of female Pekin ducks and male Muscovy ducks, raised and overfed for fatty liver production. We demonstrated that plasma chemerin levels could serve as a reliable indicator of fatty liver quality. Additionally, we sequenced the *RARRES2* gene in Muscovy ducks for the first time and discovered a specific sequence present in ducks, but absent in chickens. Its presence could explain the differing correlations between fattening status and plasma chemerin levels, which are positive in ducks, but negative in chickens.

## Introduction

Chemerin is an adipokine encoded by the retinoic acid receptor responder protein 2 (***RARRES2***) gene. In humans, it is mainly produced by the adipose tissue and the liver and is initially secreted as pre-pro-chemerin, a 163 amino-acid peptide. This precursor is first converted into pro-chemerin (143 amino-acids) by cleavage of the 20 amino-acid N-terminal signal peptides. Further C-terminal cleavages by various proteases are required to generate protein isoforms with different bioactivities within circulating or local environments (Yu et al., 2022). Chemerin induces cell signaling by binding to the Chemerin Chemokine-Like Receptor 1 (**CMKLR1**) and to the Chemerin Chemokine-Like Receptor 2 (CMKLR2), the latter also known as G protein-coupled receptor 1 (**GPR1**). It also binds to a third receptor called C-C Motif Chemokine Receptor 2 or C-C Motif Chemokine Receptor Like 2 (**CCRL2**), albeit with a lower affinity and without transmitting a signal. However, CCRL2 receptor increases local chemerin concentration and thus enhances CMKLR1 signaling (De Henau et al., 2016; Imiela et al., 2025; Liu et al., 2024). The role of chemerin in glucose metabolism, lipid metabolism, obesity and associated diseases such as non-alcoholic fatty liver disease (**NAFLD**), has been widely reported (Bozaoglu et al., 2009; Fatima et al., 2013; Helfer and Wu, 2018). Consequently, the level of circulating chemerin is higher in patients with NAFLD, making it a potential non-invasive biomarker (Ren et al., 2022). However, it should be noted that the pro-chemerin, which exhibits low biological activity, is the dominant form in the circulation. Thus, high levels of circulating chemerin do not necessarily imply higher biological activity and specific bioassays, such as the Tango Bioassay, are required to measure the bioactivity of chemerin in plasma (Buechler et al., 2019). Moreover, although plasma chemerin concentrations and hepatic chemerin mRNA are both positively associated with NAFLD, no correlation has been found between them (Döcke et al., 2013; Krautbauer et al., 2013; Levin et al., 2019).

In chickens and turkeys, chemerin system (chemerin and its receptors) is expressed in adipose tissue, liver and muscle and is involved in energy metabolism (Estienne et al., 2020). Contrary to in humans, plasma chemerin levels in these avian species are negatively correlated with fattening status (Bernardi et al., 2021; Diot et al., 2015; Mellouk et al., 2018b, 2018a, 2018c). To date, knowledge regarding ducks remains lacking, thus the aim of this study was to start gathering information in mule ducks - used for fatty liver production - that are sterile offspring of female common ducks (*Anas platyrhynchos*) and male Muscovy ducks (*Cairina moschata*). They are raised until 12 weeks of age before being subjected to a 12-day period of overfeeding, which causes the development of a reversible hepatic steatosis (Marie-Etancelin et al., 2008). During this overfeeding period, the liver weight increases steadily, as does its lipid content and the technological cooking yield strongly decreases (Bonnefont et al., 2019). This indicator is the ratio of the cooked fatty liver weight on the raw fatty liver weight and that represents one of the main fatty liver quality parameters). Consequently, we hypothesized that chemerin levels and the expression of R*ARRES2* and chemerin receptors are promising predictors of duck fatty liver quality.

In order to study the expression of chemerin system (chemerin and its two main receptors CMKLR1 and GPR1) in mule ducks, we used available samples of liver, abdominal adipose tissue and plasma, obtained from two previous experimental studies, called OPTICAN3 (Bonnefont et al., 2019) and MetEpiC (Sécula et al., 2025). The data obtained during this new study were integrated to the parameters already measured in the same individuals during the two previous experimental studies, which allowed us to search for correlations and assess whether plasma chemerin levels could be a non-invasive biomarker of liver weight and liver quality in mule ducks.

One of the key findings of our study was that the correlation between plasma chemerin levels and fattening status was positive in mule ducks, whereas it had previously been reported as negative in chickens. Assuming differential regulation of the *RARRES2* gene between ducks and chickens, we proceeded to sequence it. We chose to sequence the *RARRES2* gene in the parental lines of the MetEpiC experimental design. We used the *RARRES2* gene sequences from *Anas platyrhynchos* and *Aythya fuligula* available in the NCBI database to sequence the gene in *Cairina moschata*. We discovered that a distinguishing feature of the *RARRES2* gene in ducks compared to that in chickens was the presence of a long sequence containing repeated cytosine stretches and located upstream Exon 1.

## Material et methods

### Ethical issues

For this project, we reused tissue samples that had already been collected during the MetEpiC and OPTICAN3 projects. The MetEpiC experiment was conducted at AVIPOLE-Palmiped Farming Systems Facility – INRAE (Benquet, France, accreditation number: B40-037-1) and received the French Minister of Higher Education, Research and Innovation authorization (APAFIS#1847-2015092213418825v2). The OPTICAN3 project was conducted at the Geese and Duck experimental station (Coulaures, Dordogne, France, accreditation number: A24-137-1). Therefore, this new project did not require the production or sacrifice of supplementary animals and respected the 3R recommendations.

### MetEpiC and OPTICAN3 experimental designs

The MetEpiC project studied the effects of a methionine-restricted maternal diet on fatty liver production in mule ducks. The restricted (Group R) and control (Group C) female common ducks were fed diets containing either 2.5 or 4.0 g/kg of methionine, respectively. The effects of the maternal diet on newly hatched ducklings (Bodin et al., 2019) and then on older ducks, before and after overfeeding (Sécula et al., 2025), were already reported. The diets of the mother and of their offspring are presented in Bodin et al. (2019) and Sécula et al. (2025). The live weights of ducks were recorded on the day of hatching, then at 29 and 57 days into the rearing period, at 80 days (corresponding to the first day of the period of overfeeding) and after a 12-day period of overfeeding. Three groups of twelve male ducks of the control group were slaughtered at the three stages of interest, i.e. in the newly hatched ducks (**NHD**), the non-overfed ducks (**NOFD**) and the ducks that were overfed during 12 days (overfed ducks: **OFD12**). Their liver was eviscerated and main liver characteristics were recorded (weight, dry matter content (DM) and lipid content). For OFD12 livers, the livers were cooked. Briefly, 60 g of liver were filed into tin cans and cooked in an autoclave at 85 °C for 60 min and the melting rate at cooking was determined (Sécula et al., 2025). The melting rate was calculated as 100% minus the technological yield. The abdominal adipose tissue (AAT) and the skin of the pectoral muscle were weighed to estimate the energetic reserves of the animal. Blood was collected and plasma was isolated to measure the plasmatic characteristics (ALP, ALT, AST, cholesterol, glucose, triglycerides and free fatty acids). In this new study, we measured the abundance of hepatic and plasma chemerin, as well as the hepatic transcript level of *RARRES2*, *CMKLR1* and *GPR1*. We also measured the transcript level of *RARRES2*, *CMKLR1* and *GPR1* in abdominal adipose tissue of the same NOFD and OFD12 (Figure 1).

**Fig. 1.**
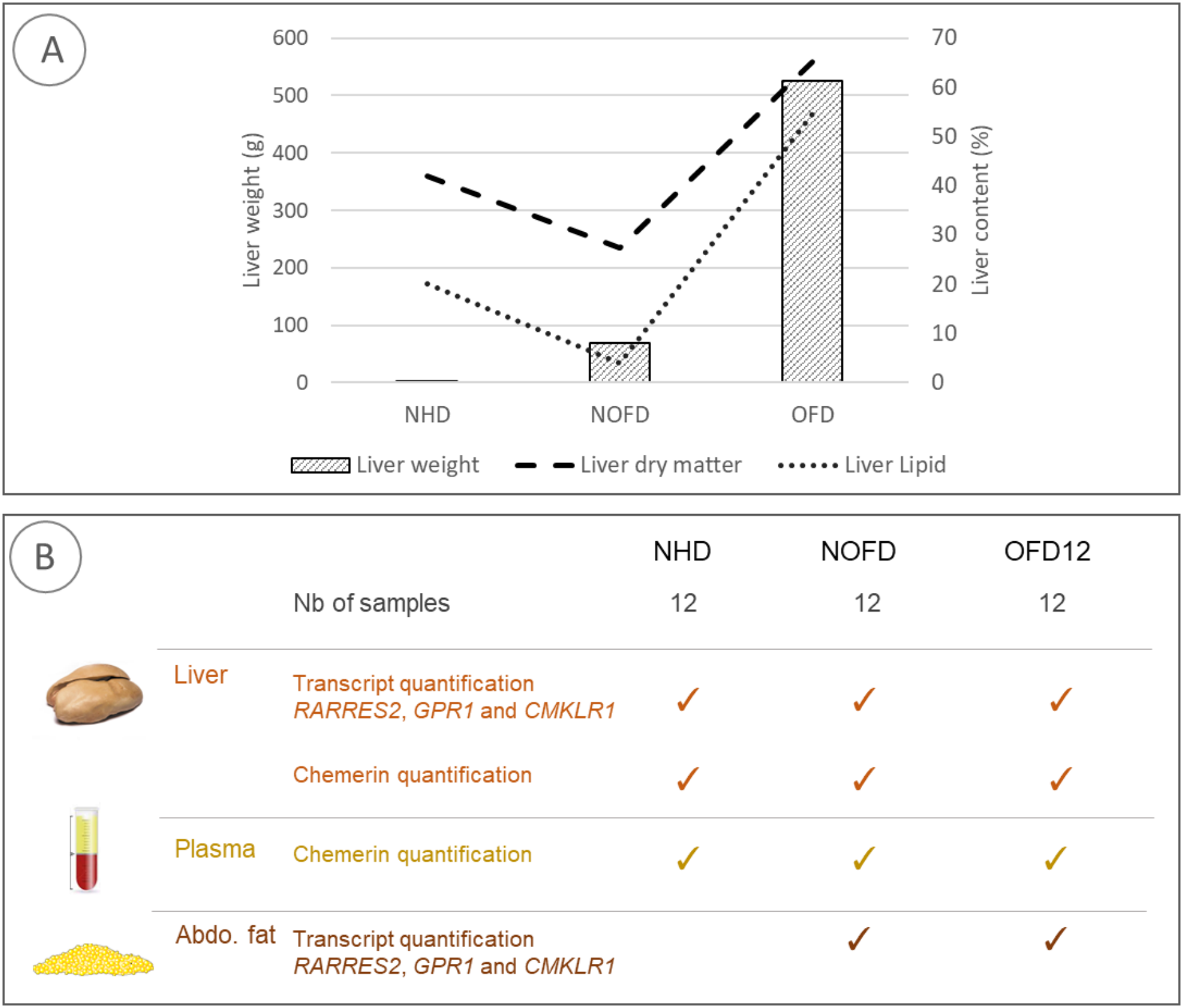
Parameters measured on the MetEpiC mule ducks. A: Liver characteristics at three stages (adapted from Bodin et al. 2019, Secula et al 2022a et b). B: Parameters measured on samples of 12 male mule ducks during this new study. NHD = Newly Hatched Duck; NOFD = Non OverFed duck; OFD12 = OverFed Duck for 12 days.

During the OPTICAN3 project, four groups of 12 ducks were reared. The weights of ducks were measured at 28, 56, 70 and 80 days. For the non-overfed ducks (**NOFD**), the ducks were slaughtered at 81 days of age. For the **OFD4**, **OFD8**, and **OFD12**, the ducks were overfed during 4, 8 and 12 days, respectively (Figure 2). The diet and the kinetics of feed intake are described in Bonnefont et al. (2019). Different indicators were registered as the corn intake, the duck weight, the carcass weight, the AAT weight, the skin of the pectoral muscle weight and also liver characteristics as weight, technological yield at cooking, DM, lipid, crude protein, lactate, total glucose, free glucose and glycogen contents and CIELAB color values with lightness (L*), red-green value (a*) and yellow-blue value (b*) systems contents (Bonnefont et al., 2019). The hepatic and plasma levels of chemerin were analyzed, as well as the hepatic transcript of *RARRES2*.

**Fig. 2.**
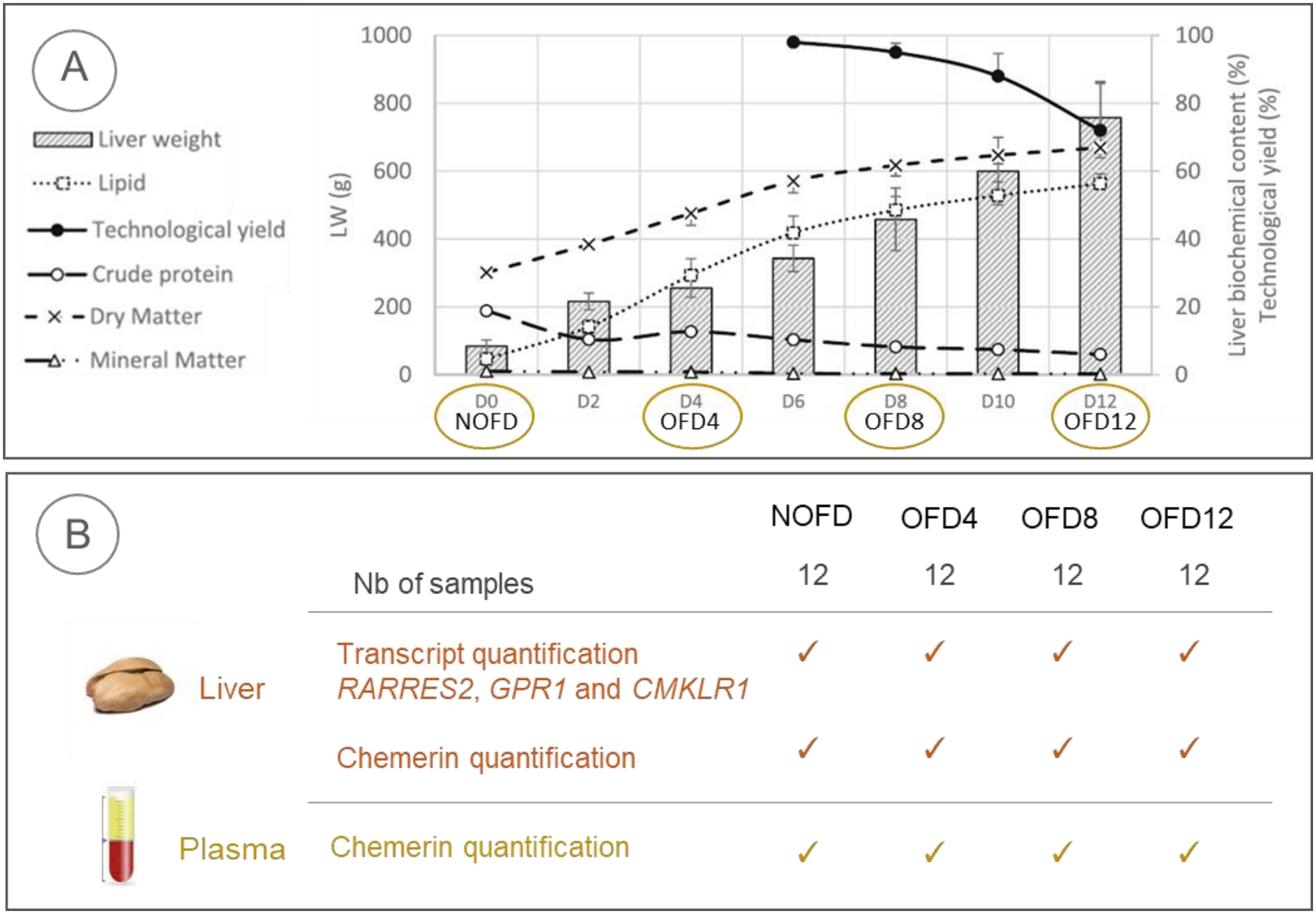
Parameters measured on OPTICAN3 mule ducks during the overfeeding period. A: Liver characteristics previously measured every 2 days (From Bonnefont et al., 2019). B: Parameters measured on 12 samples of liver and plasma during this new study. LW = Liver weight in g; biochemical analysis results expressed as a percentage: Lipid = Liver lipid content; Technological yield = Technological yield of the liver during cooking; Crude protein = Crude protein content of the liver; Dry matter = Dry matter content of the liver; Mineral matter = Mineral matter content of the liver. D0, D2, D4, D6, D8, D10, D12 = 0, 2, 4, 6, 8, 10, 12 days respectively after the start of the overfeeding; NOFD = Non OverFed Duck; OFD4, OFD8 and OFD12 = OverFed Ducks for 4, 8 and 12 days respectively.

The two protocols were therefore complementary with the MetEpic project that focused more on the animal’s lifespan and the OPTICAN3 project on the overfeeding phase.

### Tissue samples

The liver samples of male mule ducks from the OPTICAN3 project and the liver and abdominal fat samples of male mule ducks from the MetEpiC project, had previously been collected at slaughter and quickly immersed in liquid nitrogen before being stored in a freezer at -80°C. Liver and abdominal fat samples were ground into powder using a Retsch grinder at 30 Hz for 45 s in liquid nitrogen and either used for Western-blot analysis or for gene expression analysis. In this study, 36 liver samples and 24 abdominal fat samples from the MetEpiC project (Figure 1) and 48 liver samples from the OPTICAN3 project (Figure 2) were used to access the abundance of chemerin and the *RARRES2, CMKLR1 and GPR1* gene transcript. In addition, blood was collected and centrifuged for 15 min at 1,700 g at 4 °C to isolate the plasma. The plasma samples were then stored at -20°C. Finally, we measured plasma chemerin levels in the 48 samples from the OPTICAN3 project and the 36 samples of the MetEpiC project (84 samples in total), using ELISA tests (Figure 1 and Figure 2).

### Western blots and ELISA tests

Western blots were performed as previously described (Mellouk et al., 2018b). Briefly, the previously grounded liver and abdominal adipose tissue samples were subjected to lysis in lysis buffer (Tris 1 M (pH 7.4), NaCl 0.15 M, EDTA 1.3 mM, EGTA 1 mM, VO4^3-^ 23 mM, NaF 0.1 M, NH2PO4 1%, Triton 0.5%) prior to centrifugation for 20 min at 16,000 x g and 4°C. The supernatants were stored on ice and protein concentrations were assessed using the bicinchoninic acid (BCA) protein assay (Interchim, Montluçon, France). The proteins were denatured before being subjected to electrophoresis and then transferred to a nitrocellulose membrane. Chemerin was detected using a primary antibody targeting chicken chemerin developed in mice (Agrobio) followed by a secondary anti-mouse antibody developed in rabbit. Chemerin was detected by enhanced chemiluminescence (Western Lightning Plus-ECL, Perkin Elmer, Villebon-sur-Yvette, France) with a G-box SynGene and GeneSnap software (Ozyme, St Quentin-en-Yvelines, France). Then, chemerin was quantified with GeneTools software. The results were expressed as the intensity signal in arbitrary units after normalization, as previously described (Mellouk et al., 2018b).

ELISA tests were conducted on the 84 plasma samples in 96-well microtiter plates, using a commercial Chicken Chemerin ELISA Kit (CHEM) and according to the manufacturer’s instructions. Absorbance was measured at 450 nm using a Microplate Reader (Tecan, Magellan, Männedorf, Switzerland). Chemerin levels were determined using a standard curve.

### Quantitative PCR and gene expression analysis

Quantification of *RARRES2*, *GPR1* et *CMKLR1* transcripts in liver and abdominal fat was performed on the OPTICAN3 and MetEpiC samples. For this, 80–100 mg of tissue powder was processed for RNA extraction and reverse transcription as previously reported (Sécula et al., 2022). Briefly, RNA was extracted using the TRIzol method (Invitrogen, California, USA), followed by a column purification from Nucleospin RNA kit (Macherey Nagel, France), following the manufacturer’s instructions. Reverse transcription was done using the RNase H-MMLV reverse transcriptase SuperScriptTM II (Invitrogen, California, USA), RNasin® Ribonuclease inhibitor (Promega Corporation, USA) and oligo (dT)15 (Sigma Aldrich, France).

The stability of the expressions of five potential reference genes (*GAPDH*, *HMBS*, *NDUFA10*, *RPS13*, *TBP*) was tested by qPCR on 28 cDNA from the liver and abdominal fat, with SYBR green fluorescence detection (Applied Biosystems) on a QuantStudio6 (Thermo Fisher Scientific). The primer sequences were designed either in *Anas platyrhynchos* for the *GAPDH*, *NDUFA10*, and *RPS13* genes (Chapman et al., 2016) or in *Gallus gallus* for the *HMBS* and *TBP* genes (Staines et al., 2016). The selection of the 2 most stable genes (*RPS13* and *TBP* for the liver samples ; *RPS13* and *NDUFA10* for the abdominal fat samples) was done with the package SLqPCR on RStudio (Vandesompele et al., 2002). For quantification of *RARRES2*, *CMKLR1* and *GPR1* transcripts, the primer sequences were already published (Mellouk et al., 2018b) and qPCR were done using SYBR green fluorescence detection (Applied Biosystems) with a QuantStudio6 (Thermo Fisher Scientific). cDNA were diluted at 1/20 in RNase free water, primers were used at 0,3µM final concentration. The conditions were: 50 °C for 2 min, denaturation at 95 °C for 10 min, 40 cycles of 15 s at 95 °C and 1 min at 60 °C. A gradual temperature increasing from 60°C to 95°C was added to analyze the melting curves and detect primer dimers. The Cq values and the PCR efficiency were obtained directly from the QuantStudio Real-Time PCR software v1.3. For each gene, five serial dilutions of a pool of cDNA (cDNA of NOFD and OFD animals) were used to obtain a standard curve and check the PCR efficiency, each point being done in duplicate. A duck genomic DNA control, and a negative control (water) were used in each run. The relative expression (RE(i,j)) for each gene (i) and each sample (j) was calculated as proposed by (Pfaffl, 2001): RE(i,j) = Eff(i)^(Cq(i,cal) – Cq(i,j)) where Cq(i,cal) is the Cq for the gene (i) determined for the calibrator sample (the pool of 48 cDNA samples). Finally, the relative expression (RE(i,j)) for each gene (i) and each sample (j) was normalized with the geometric average expression of the two reference genes as proposed by Vandesompele et al. (Vandesompele et al., 2002). The primer sequences used for these analyses are listed in Supplementary Table S1.

### Statistical analyses of results

The statistical analyses were performed with R software (version 4.3.3) (R Core Team, 2024). The quantification of chemerin in plasma and liver and the expression of *RARRES2*, *CMKLR1* and *GPR1* in liver and AAT were log2 transformed to improve the normal distribution of the data. Then, an ANOVA was performed to analyze the effect of the slaughter day, followed by a Tukey Honest Significant Differences test to compare all the days two by two. For the OPTICAN3 dataset, the days corresponded to NOFD, OFD4, OFD8 and OFD12 and for the MetEpiC dataset the days corresponded to NHD, NOFD and OFD12. The p-values were corrected for the multiple tests and the p-values inferior to 0.05 were considered as significant.

Matrices of correlation between the chemerin system and the previous registered performances were performed with the package corrplot using the raw data and the Pearson correlations. A threshold of 0.05 was used to identify significant correlations.

### Sanger sequencing of the RARRES2 gene in 3 female common ducks and 3 male Muscovy ducks

Liver samples of 3 female common ducks (*Anas platyrhynchos*) and blood samples of 3 male Muscovy ducks (*Cairina moschata*) were used for genomic DNA extraction using standard protocols. The DNAs were quantified using a Nanodrop 8000 spectrophotometer (ThermoFisher, Illkirch, France) and controlled by electrophoresis. Sanger sequencing was performed using the DNA samples of the 3 female common ducks (Met4830, Met4832, and Met4885) and the 3 male Muscovy ducks (Met7301, Met7318 and Met7490). For this, primer pairs were designed using Primer3 Plus or LightCycler® Probe Design Software 2.0 (Roche Applied Science) and using the *RARRES2* gene sequences of *Anas platyrhynchos* and *Aythya fuligula* available in the NBCI database as reference sequences (Supplementary Material S1). Primer pairs were developed to cover the whole gene, with amplicons overlapping each other to avoid gaps in the final sequence. PCR were performed using different kits (Promega goTaq Flexi DNA polymerase M8291; Roche GC-RICH PCR System dNTPack Cat. No. 04 743 784 001; PrimeSTAR® GXL DNA Polymerase Takara Cat. # R050A) and at different temperature conditions, depending on the amplicon. PCR products were controlled by electrophoresis and Sanger sequencing was performed by Genewiz company from Azenta Life Sciences (Leipzig, Germany). Amplicon sequences were then blasted either to *Anas platyrhynchos* or *Aythya fuligula* reference sequence to confirm their specificity. All the reads obtained from the 3 female common ducks (Met4830, Met4832, and Met4885) were assembled into contigs without using a reference sequence, by using the Assemble sequences tool in Qiagen’s CLC Main Workbench 7.9.1 software (https://digitalinsights.qiagen.com). The contigs were then manually assembled into a complete sequence that was called PekinSangerDeNovo (Supplementary Material S2). The same work was made for the 3 male Muscovy ducks (Met7301, Met7318 and Met7490) and the complete sequence was called MuscovySangerDeNovo (Supplementary Material S2).

### Nanopore sequencing of the RARRES2 gene

A second DNA sequencing of 6 animals (Met4830, Met4832, Met4885, Met7301, Met7318 and Met7490) was performed using the Oxford Nanopore Technology®. For this, overlapping amplicons were generated for each individual and processed individually (Supplementary Figure S1, Supplementary Table S2). DNA libraries were prepared using the SQK-NBD114-96 native barcoding kit (Oxford Nanopore Technologies, Oxford) according to the manufacturer’s instructions. Libraries were loaded on a FLO-MIN114 flow cell mounted on a MinION Mk1C device (ONT). Real-time high-accuracy base calling was performed with Guppy (v6.5.7) embedded in MinKNOW (v23.04.5).

### Sequencing data analysis and variant calling for the 3 female common ducks

Reads obtained from the common duck Met4832 were used to construct a high-quality reference sequence of the target gene. For this, raw reads were assembled *de novo* using Canu (v2.2), and the resulting contigs were aligned with the original read set using minimap2 (v2.28). Consensus polishing was performed iteratively with Racon (v1.5.0) and Medaka (v1.9). For the 3′ region of the *RARRES2* gene, individual consensus sequences were obtained for six overlapping amplicons (S24F/S24R, S29F/S29R, S19F/S18R, S4F/S4R, S21F/S21R, and S25F/S26R; Supplementary Figure S1) and manually concatenated. To optimize coverage for the 5′ region, all reads from the 3 female common ducks were combined for the amplicons S66A-F/S84R, S66A-F/S37R, and S37F/S37R (Supplementary Figure S1) prior to assembly. The resulting 5′ and 3′ consensus sequences were manually merged to generate a complete consensus for the entire gene. This draft consensus sequence was aligned against ANAS_RARRES2_REF and PekinSangerDeNovo sequences to validate polymorphisms and correct discrepancies. Manual curation was then performed in Qiagen’s CLC Genomics Workbench 7.9.1 software (https://digitalinsights.qiagen.com) removing unconfirmed insertions and trimming unvalidated regions, based on the Sanger sequencing data. The resulting curated consensus was used to align nanopore reads from the Met4832 sample and to define the consensus sequence for the animal Met4832. It was called NanoSangerMet4832 (Supplementary Material S3). Nanopore reads from each female common duck (Met4830, Met4832, and Met4885) were mapped against the NanoSangerMet4832 sequence using minimap2 (v2.28). Variant calling was performed independently using three algorithms with different stringency levels: iVar (v1.4.2), bcftools (v1.9), and Clair3 (v1.0.4). Only variants common to iVar and at least one of the other two tools were validated. Variant positions were then manually inspected in CLC Genomics Workbench 7.9.1 (Qiagen) and IGV (v2.8.13).

### Sequencing data analysis and variant calling for the 3 male Muscovy ducks

The strategy was similar to the one used for sequencing data analysis and variant calling in female common ducks. Briefly, reads obtained from the male Muscovy duck Met7301 were used to construct a high-quality reference sequence of the target gene, using Canu (v2.2), minimap2 (v2.28), Racon (v1.5.0) and Medaka (v1.9) as reported above. The draft consensus sequence was aligned against AYHTYA_RARRES2_REF and MuscovySangerDeNovo sequences to validate polymorphisms and correct discrepancies. Manual curation was performed as described above and the resulting curated consensus was called NanoSangerMet7301 (Supplementary Material S3). Nanopore reads from each male Muscovy duck (Met7301, Met7318, and Met7490) were mapped against the NanoSangerMet7301 sequence using minimap2 (v2.28). Again, variant calling was performed independently using: iVar (v1.4.2), bcftools (v1.9), and Clair3 (v1.0.4). Only variants common to iVar and at least one of the other two tools were validated and their positions were then manually inspected in CLC Genomics Workbench 7.9.1 (Qiagen) and IGV (v2.8.13).

## Results

### Evolution of the chemerin system during the lifespan of ducks and the overfeeding period

For the MetEpiC experimental design, plasma and liver samples were collected at hatch in NHD as well as before and after overfeeding (NOFD and OFD12, respectively). The abundance of plasma chemerin was strongly increased throughout the lifespan of ducks (P-value < 0.001; Figure 3A). When focusing on the period of overfeeding in the OPTICAN3 experimental design it was also strongly increased (P-value < 0.001; Figure 3B). As the liver weight increased ninefold during the overfeeding period (Bonnefont et al 2019), there was a strong correlation between plasma chemerin and liver weight (r = 0.91, P < 0.05). Additionally, plasma chemerin was strongly positively correlated with all parameters linked to energy metabolism as live weight on the slaughter day (r = 0.90, P < 0.05), carcass weight, AAT and skin of the pectoral muscle weights (r = 0.76, 0.88 and 0.89, P < 0.05, respectively) and also with corn intake (r = 0.94, P < 0.05) and characteristics of the liver such as DM and lipid content and L* and b* values (r > 0.82, P < 0.05 ; Figure 4).

**Fig. 3.**
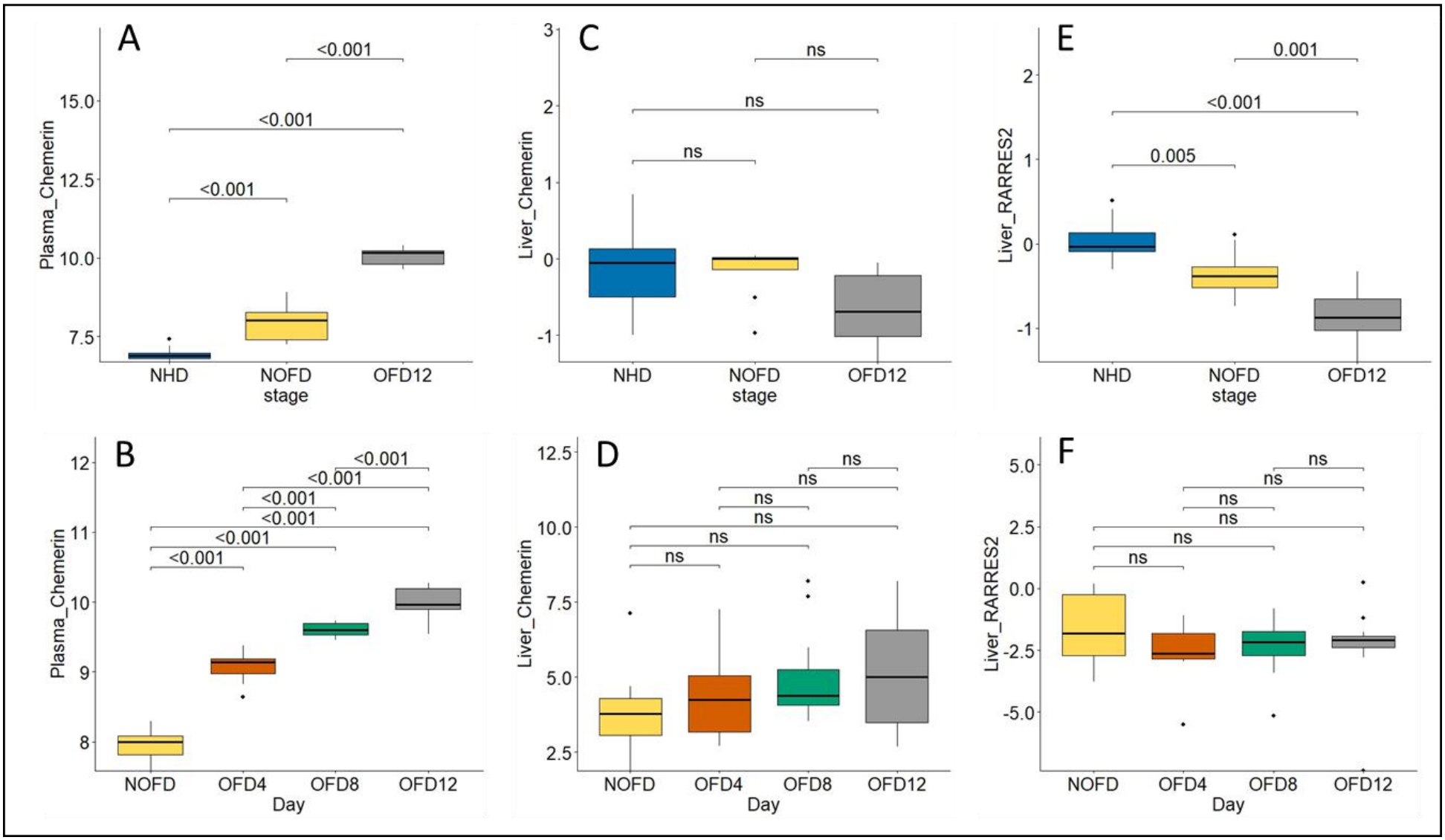
Evolution of plasmatic and hepatic chemerin abundance and evolution of hepatic expression of *RARRES2*. A, C and E: data from the MetEpiC design, 12 ducks at each stage. B, D and F: data from the OPTICAN3 design, 12 ducks at each day. A, B: plasmatic chemerin abundance, C, D: hepatic chemerin abundance and E, F: hepatic expression of *RARRES2*. All the data have been log2 transformed. NHD = Newly Hatched Duck; NOFD = Non OverFed Duck; OFD4, OFD8 and OFD12 = OverFed Ducks for 4, 8 and 12 days respectively.

**Fig. 4.**
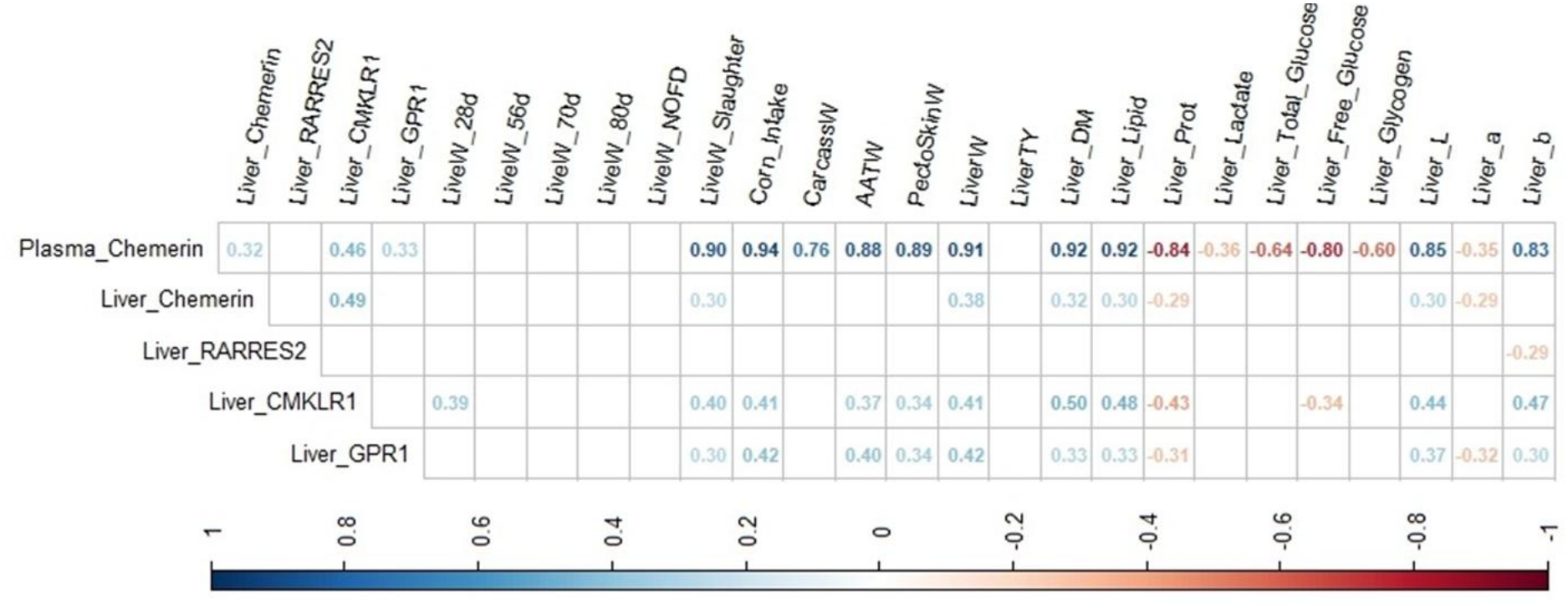
Correlation matrix of chemerin system during the overfeeding. (n = 48 samples, 12 at each day, before the overfeeding and after 4, 8 and 12 days of overfeeding). Data are expressed as raw data. Plasma_Chemerin = plasmatic chemerin abundance; Liver_Chemerin = hepatic chemerin abundance; Liver_RARRES2 = hepatic expression of *RARRES2;* Liver_CMKLR1 = hepatic expression of *CMKLR1*; Liver_GPR1 = hepatic expression of *GPR1*; LiveW_28d, LiveW_56d, LiveW_70d and LiveW_80d = live weights at 28, 56, 70 and 80 days of age, respectively; LiveW_NOFD and LiveW_Slaughter = live weights before overfeeding and the day of the slaughter; Corn_Intake = corn intake during the overfeeding period; CarcassW, AATW, PectoSkinW and LiverW = weights of the carcass, abdominal adipose tissue, skin of the pectoral muscle and liver, respectively; LiverTY = Technological yield of the liver during cooking; Liver_DM, Liver_Lipid and Liver_Prot = dry matter, lipid and protein contents of the liver respectively; Liver_Lactate, Liver_Total_Glucose, Liver_Free_Glucose and Liver_Glycogen = lactate, total glucose, free glucose and glycogen contents of the liver; Liver_L, Liver_a and Liver_b = colour in L*, a* and b* coordinates of the liver, respectively.

In addition, when pooling data of both experimental design and focusing on NOFD, no correlation with plasma chemerin was significant. However, when focusing on only OFD12, a positive correlation with the liver technological yield was shown (r = 0.36; Figure 5).

**Fig. 5.**
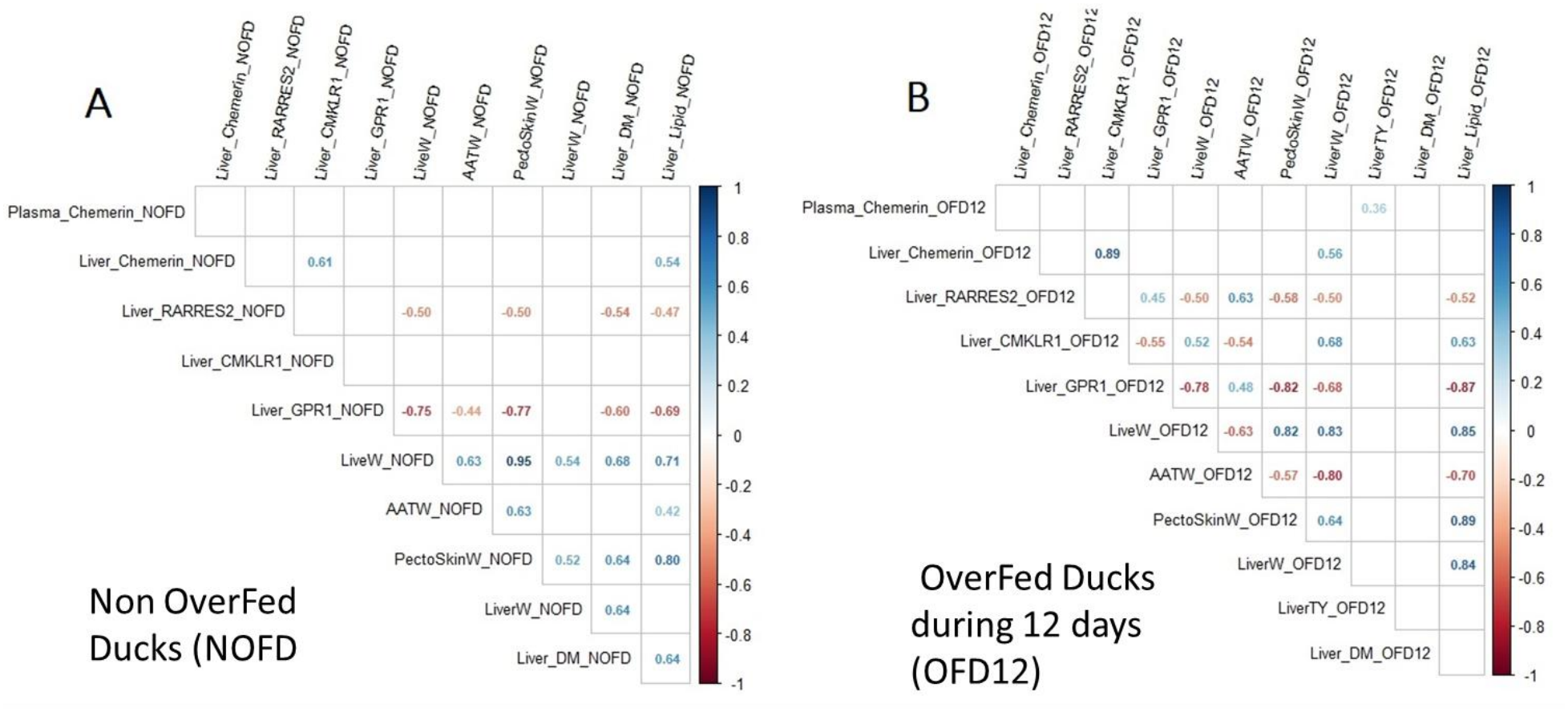
Correlation matrices of chemerin system before and after 12 days of overfeeding. A. Non overfed ducks (n = 24 samples; 12 male mule ducks in MetEpic design and in OPTICAN). B. Overfed ducks during 12 days (n = 24 samples; 12 male mule ducks in MetEpic design and in OPTICAN). Data are expressed as raw data. Plasma_Chemerin = plasmatic chemerin abundance; Liver_Chemerin = hepatic chemerin abundance ; Liver_RARRES2 = hepatic expression of *RARRES2*; Liver_CMKLR1 = hepatic expression of *CMKLR1*; Liver_GPR1 = hepatic expression of *GPR1*; LiveW = live weight; AATW, PectoSkinW and LiverW = weights of the abdominal adipose tissue, skin of the pectoral muscle and liver, respectively; Liver_DM and Liver_Lipid = dry matter and lipid contents of the liver, respectively; LiverTY: Technological yield of the liver during cooking; NOFD = Non OverFed Duck; OFD12 = OverFed Duck for 12 days.

In contrast to plasma, chemerin abundance in the liver was not affected by life span or the overfeeding period (P-value > 0.05; Figure 3C and 3D). However, the correlation of hepatic chemerin abundance with liver expression of *CMKLR1* was significant in the OPTICAN3 design (r = 0.49; Figure 4) as well as in NOFD only samples or OFD12 samples (r = 0.61 and r = 0.89, respectively, Figure 5). The correlation of liver chemerin abundance was also significant with the weight on the slaughter day, liver weight, DM content and lipid content in the liver in the OPTICAN3 design (0.3 < r < 0.4; Figure 4). Additionally, it was significant associated with the liver weight in OFD12 samples (r = 0.56; Figure 5).

The hepatic expression of *RARRES2*, the gene that encodes the chemerin decreased from NHD to NOFD and from NOFD to OFD12 (P-value = 0.005 and P-value = 0.001, respectively; Figure 3E) in the MetEpiC experimental design, but remained unaffected by overfeeding in the OPTICAN3 experimental design (P-value > 0.05; Figure 3F). During the whole overfeeding, only a negative correlation with b* value of the liver was shown (r = -0.29; Figure 4). Nonetheless, when focusing specifically on NOFD or OFD12, negative correlations were highlighted with the weights of live animals and of the skin of the pectoral muscle and with the liver weights only in OFD12 (r ∼ -0.5; Figure 5). Hepatic expression levels of *CMKLR1* increased between NHD and NOFD but showed intermediate levels at OFD12 in the MetEpiC design (P < 0.001; Table 1), but it was lower before the overfeeding (NOFD) than after 4, 8 or 12 days of overfeeding in the OPTICAN3 design (P-value < 0.001; Table 2). The hepatic expression of *GPR1* was the lowest in NHD, and it increased during the overfeeding period in both experimental design (P-value < 0.001 in MetEpiC, Table 1 and P-value = 0.006 in OPTICAN, Table 2). Hepatic expression levels of *CMKLR1* and *GPR1* were positively correlated with the parameters linked to the energy metabolism such as live weight on the slaughter day, AAT, the skin of the pectoral muscle and liver weights (0.3 < r < 0.5; Figure 4). When focusing specifically on NOFD, no significant correlation was shown between hepatic expression of *CMKLR1* and fatty status, but hepatic expression of *GPR1* showed negative correlations with the weight at slaughter (r = -0.75), the weight of the AAT (r = -0.44), the weight of skin of the pectoral muscle (r = -0.77), and with the dry matter and lipid contents of the liver (r = -0.60 and r = -0.69, respectively; Figure 5). When focusing specifically on OFD12, hepatic expression of *CMKLR1* showed significant positive correlations with the weight at slaughter, the liver weight and the lipid content of the liver (r = 0.52, r = 0.68, and r = 0.63, respectively), while hepatic expression of *GPR1* showed negative correlations with live weight (r = -0.78), pectoral muscle skin weight (r = -0.82) and liver weight (r = -0.68; Figure 5).

**Table 1:**
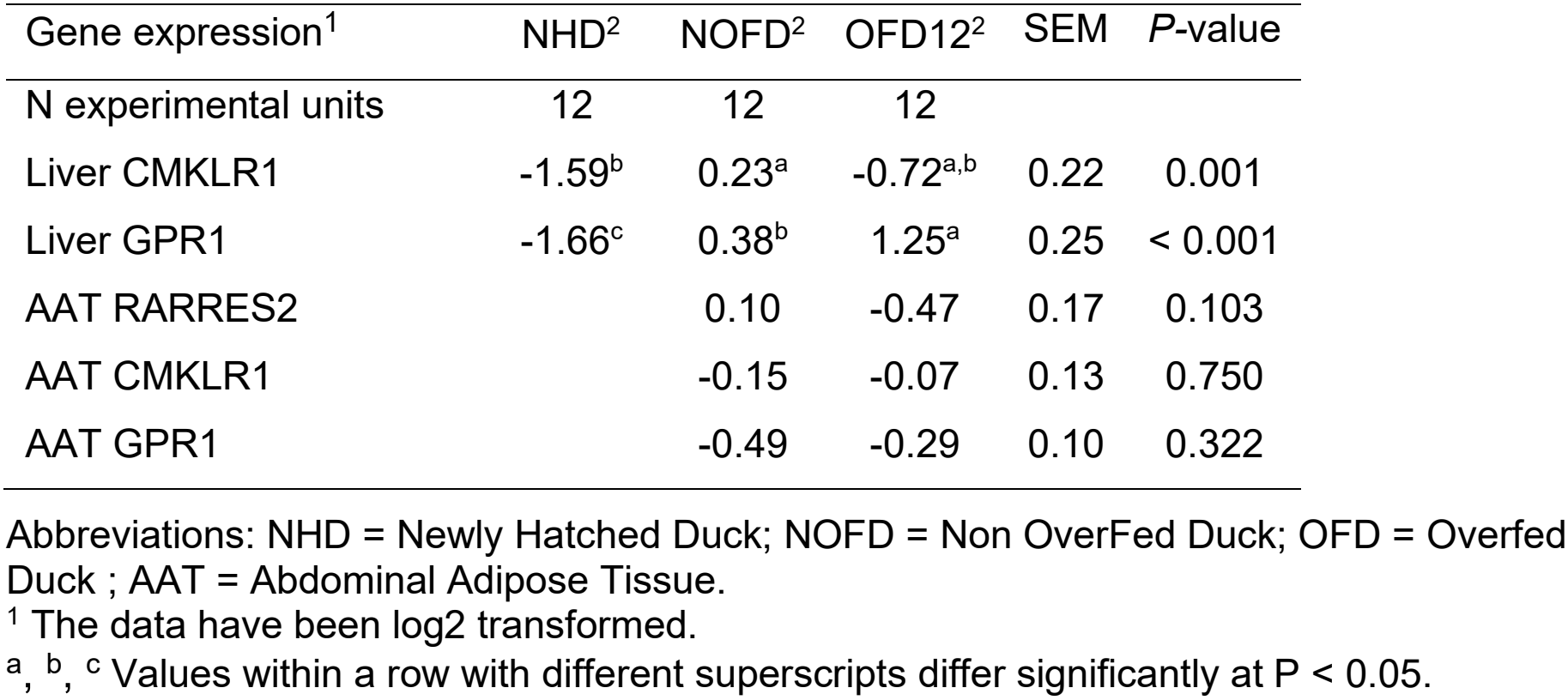
Expression of *RARRES2*, *CMKLR1* and *GPR1* in the liver and abdominal adipose tissue for the MetEpiC design.

**Table 2:**
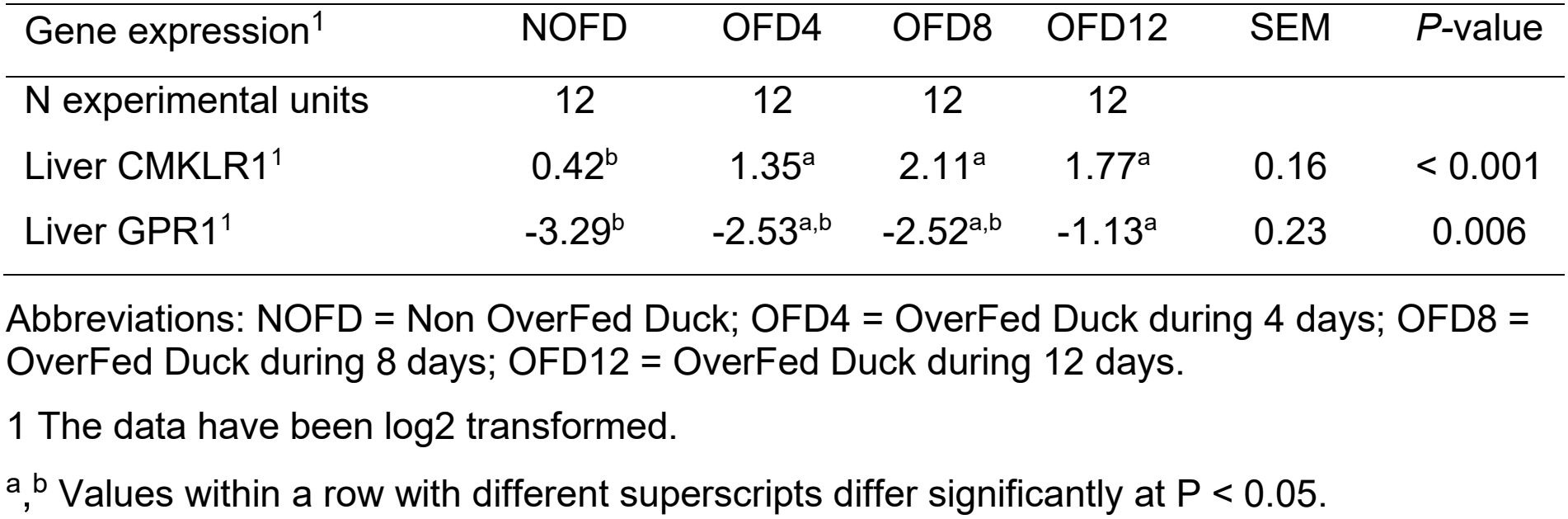
Expression of *RARRES2*, *CMKLR1* and *GPR1* in the liver in the OPTICAN3 design.

### Sequencing of the RARRES2 gene in 3 female common ducks (Anas platyrhynchos) and 3 male Muscovy ducks (Cairina moschata) of the MetEpiC experimental design

The read depth is given for each amplicon and for each individual, in Supplementary Table S2. The amplicons containing the sequence directly upstream of the first exon and the first exon itself showed low read depth in female common ducks (S66A-F/S37R and S37F/S37R), as in male Muscovy ducks (S35F/S31BR).

According to the data available in the NCBI database, the *RARRES2* gene in *Anas platyrhynchos* is 2,374 bp long. It comprises five exons and four introns, with a coding DNA sequence (CDS) length of 597 bp, encoding 198 amino acids (https://www.ncbi.nlm.nih.gov/gene/119715860). The *RARRES2* gene in *Aythya fuligula* is 1,789 bp long, is also composed of five exons and four introns, and features a coding DNA sequence (CDS) of 492 bp encoding 163 amino acids (https://www.ncbi.nlm.nih.gov/gene/?term=aythya+RARRES2). The *RARRES2* gene displays a high GC content of close to 70% in both *Anas platyrhynchos* and in *Aythya fuligula* (Supplementary Material 4; Supplementary Material S5).

To sequence the *RARRES2* gene in the parental lines of the MetEpiC experimental design, we used the *RARRES2* gene sequences of *Anas platyrhynchos* and *Aythya fuligula* available in the NCBI database to design primers pairs for Sanger sequencing and for overlapping amplicons for nanopore sequencing. The sequencing strategy did not use any reference sequence, neither for Sanger sequencing nor for nanopore sequencing. We obtained a complete sequence of the gene in both common ducks (*Anas platyrhynchos*) and Muscovy ducks (*Cairina moschata*).

The sequence obtained for the female common duck Met4832 was 4,049 bp long and was named NanoSangerMet4832. It comprised the entire gene, an upstream sequence of 840 bp, and a downstream sequence of 918 bp. The *RARRES2* gene showed a high GC content of 70.19% (Supplementary Material S6). In the 3 female ducks, only rare variations were detected, as the animals belong to a line closed for several generations. When focusing on the variants located inside the coding sequence, heterozygosity was found at only 5 positions, 3 of them located in Exon 1 and 2 others located in Exon 3. The 3 possible variants located in Exon 1 were situated inside C or G stretches and were not validated by the Sanger data. The fourth variant was located in exon 3 and was not confirmed by the two Sanger reads. It was however present in 29% of the nanopore reads suggesting a heterozygosity that might impact the protein sequence, at position 113, replacing a Lysine (K) by a Glutamic acid (E). Only the fifth variant was confirmed by Sanger sequencing and might impact the protein sequence, at position 114, replacing a Serine (S) by a Tyrosine (Y) (Supplementary Table S3).

The same sequencing strategy, using *de novo* read assembling both for Sanger sequencing and nanopore sequencing, was applied to obtain the *RARRES2* sequence for the male Muscovy duck Met7301. It was 2,665 bp long and was named NanoSangerMet7301 (Supplementary Material S3). It aligned remarkably well with the *Aythya fuligula RARRES2* gene sequence (Figure 6). The alignment of the 5 exon sequences of *Aythya fuligula* on the NanoSangerMet7301 showed no indel inside the coding sequence but a few SNPs were observed (Figure 6). The 5 exons were thus noted on the NanoSangerMet7301 sequence according to the ones described for *RARRES2* gene in *Aythya fuligula* (Supplementary Material S5). The NanoSangerMet7301 sequence described in Supplementary Material S7 thus comprised the entire gene (1,723 bp), an upstream sequence of 683 bp, and a downstream sequence of 259 bp. The *RARRES2* gene showed a high GC content of 72,98% and the deduced mRNA was 710 bases long with a coding sequence of 489 bases, leading to a protein of 163 aa (Supplementary Material S7).

**Fig. 6.**
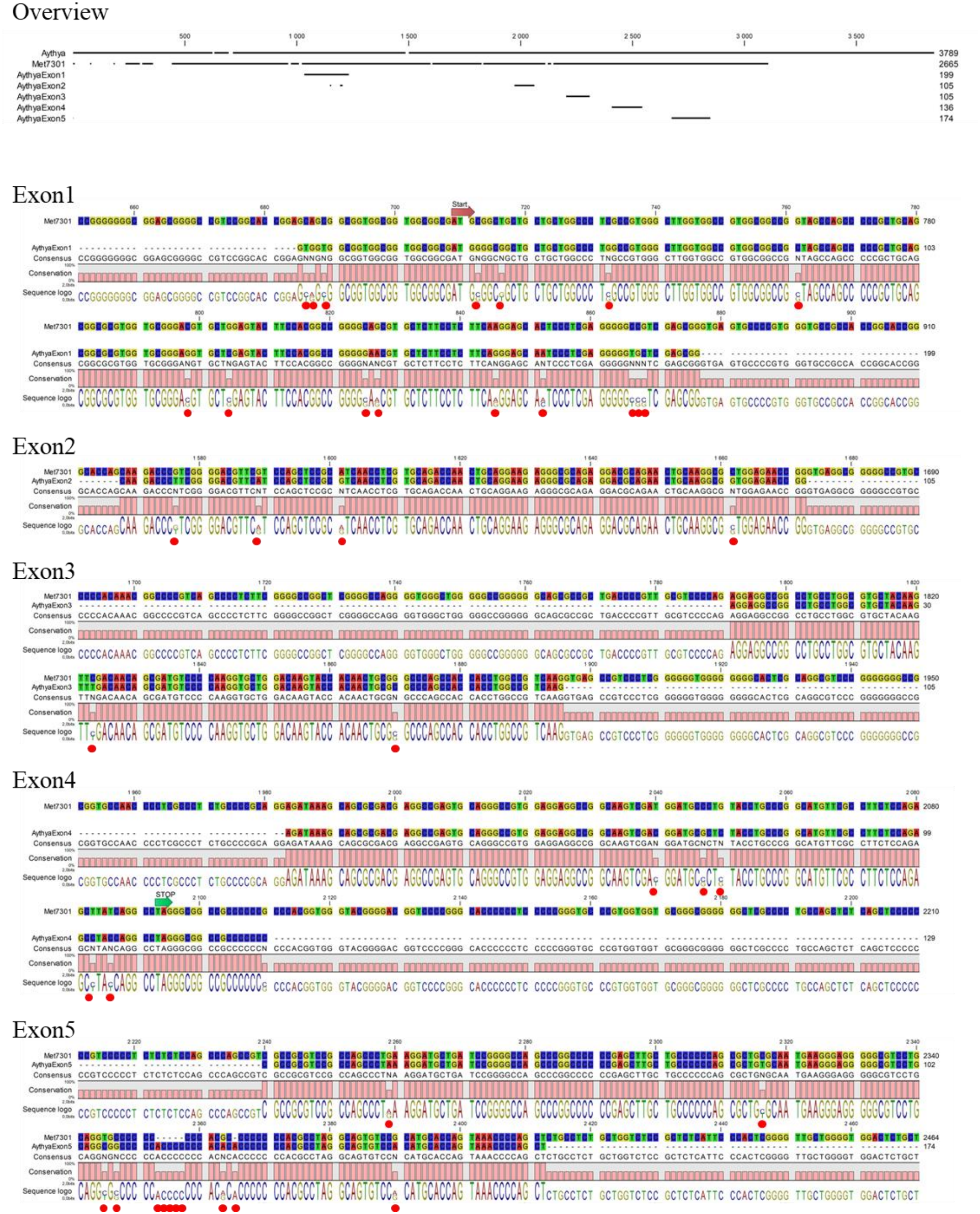
Alignments of the NanoSangerMet7301 sequence (*Cairina moschata*) with the RARRES2 gene sequence and exon sequences of *Aythya fuligula*. Overview: alignments of the sequence of Aythya fuligula RARRES2 gene, the NanoSangerMet7301 sequence (Cairina moschata) and the five exon sequences of Aythya fuligula. Exon 1 to Exon 5: alignment with the NanoSangerMet7301 sequence for each of the five exons of the RARRES2 gene in Aythya fuligula. Positions of the Start and Stop codons are indicated and highlighted in red and green, respectively. SNPs are highlighted by red points.

Only a few variations were detected among the 3 male Muscovy ducks. When focusing on the variants located inside the coding sequence, heterozygosity was found at only 4 positions, 2 of them located in Exon 1 and 2 others located in Exon 3 (Supplementary Table S4). The first variant located in Exon 1 might impact the protein sequence at position 42, replacing a Leucine (L) by a Histidine (H). The second variant might impact the protein sequence at position 46, replacing a Lysine (K) with an Arginine (R). The third variant would not have any impact, maintaining a Phenylalanine (F) at position 102. Finally, the fourth variant might replace a Lysine (K) by a Glutamic acid (E) at position 113.

### Comparison of RARRES2 gene, CDS and protein sequences in four avian species; Gallus gallus, Anas platyrhynchos, Aythya fuligula, and Cairina moschata

Comparisons were performed using the NCBI datasets for the *RARRES2* gene in *Anas platyrhynchos* (Supplementary Material S4), *Aythya fuligula* (Supplementary Material S5) and *Gallus gallus* (Supplementary Material S8). In *Cairina moschata,* the data used were those obtained during this work and described above (Supplementary Material S7).

We first focused on comparing the coding sequences (CDSs) and proteins. In *Gallus gallus*, the CDS was 486 bp long encoding a 162 aa protein. Both in *Aythya fuligula*, and *Cairina moschata,* the CDS was 489 bp long encoding a protein that was 163 aa in length. It should be noted that in *Anas platyrhynchos*, the predicted CDS had a length of 594 bp, which extended the protein by 35 aa with a total size of 198 aa. However, an initiation codon (ATG) located 105 bp downstream could be used to produce a protein of 163aa, as in *Aythya fuligula* and *Cairina moschata* (Supplementary Material S9). We therefore chose to consider this second initiation codon for comparison purposes. This alternative start site was underlined and highlighted in red in the figures and Materials whereas the first initiation codon was marked in orange. In that case, the 3 proteins would show few discrepancies. The protein in *Anas platyrhynchos* would differ from that in *Aythya fuligula* and *Cairina moschata* by 10 and 16 amino acids, respectively (Supplementary Figure S2 A and B). The protein present in *Cairina moschata* differed from that of *Aythya fuligula* by 14 amino acids (Supplementary Figure S2 C).

Next, when comparing the *RARRES2* gene in the four avian species, we observed that this gene was longer in *Anas platyrhynchos* (2,385 bp) than in *Aythya fuligula, Cairina moschata,* and *Gallus gallus* (1,789 bp, 1,722 bp and 1,735 bp, respectively). Furthermore, its GC content was higher in ducks (70.05%, 72.72%, 73.82% in *Anas platyrhynchos, Aythya fuligula* and *Cairina moschata,* respectively), compared to chickens (65,01%). In all four avian species, the *RARRES2* gene and its flanking sequences showed short stretches of guanines, following the consensus sequence G_(2-7)_-N_(1-7)_-G_(2-7)_-N_(1-7)_-G_(2-7)_-N_(1-7)_-G_(2-7)_. These motifs can potentially form four-stranded secondary structures called G-quadruplexes (G4s); they are underlined in Supplementary Material S4, Supplementary Material S5, Supplementary Material S7, and Supplementary Material S8. Moreover, the *RARRES2* gene and its flanking sequences also contained repeated stretches of guanines and of cytosines, mostly 5 to 8 nucleotide long, which are complementary and capable of folding into stable intrastrand secondary structures. They are highlighted in grey and yellow, respectively, in Supplementary Material S4, Supplementary Material S5, Supplementary Material S7, and Supplementary Material S8. Notably, the most striking feature was the presence of a large sequence containing long stretches of cytosines, located in the upstream sequence of the *RARRES2* gene, that was observed in ducks but absent in chicken (Supplementary Material S10). When visiting the UCSC database (https://genome-euro.ucsc.edu/), it appeared that they were organized in repeat unit elements in *Anas platyrhynchos* and other repeat unit elements were also annotated between Exon 1 and Exon 2 in this species (Supplementary Figure S3). The MEME suite was subsequently used to detect statistically significant repeats (https://meme-suite.org/meme/tools/meme) for *RARRES2* gene in *Gallus gallus*, *Anas platyrhynchos*, and *Cairina moschata*, using the sequences described in Supplementary Material S8, Supplementary Material S4, and Supplementary Material S7, respectively. As expected, no statistically significant repeat was found for the *RARRES2* gene in *Gallus gallus*. However, five statistically significant repeats were identified in *Anas platyrhynchos* and described in Figure 7. Each of the five motifs was found at five distinct locations. Three repeated motifs located upstream Exon 1 (Motif 2 in blue, Motif 3 in green, and Motif 5 in orange) whereas the two other ones located between Exon 1 and Exon 2 (Motif 4 in purple and Motif 1 in red). Only one significant repeat motif was found for the *RARRES2* gene in *Cairina moschata,* showing five locations upstream Exon 1 (Figure 7).

**Fig. 7.**
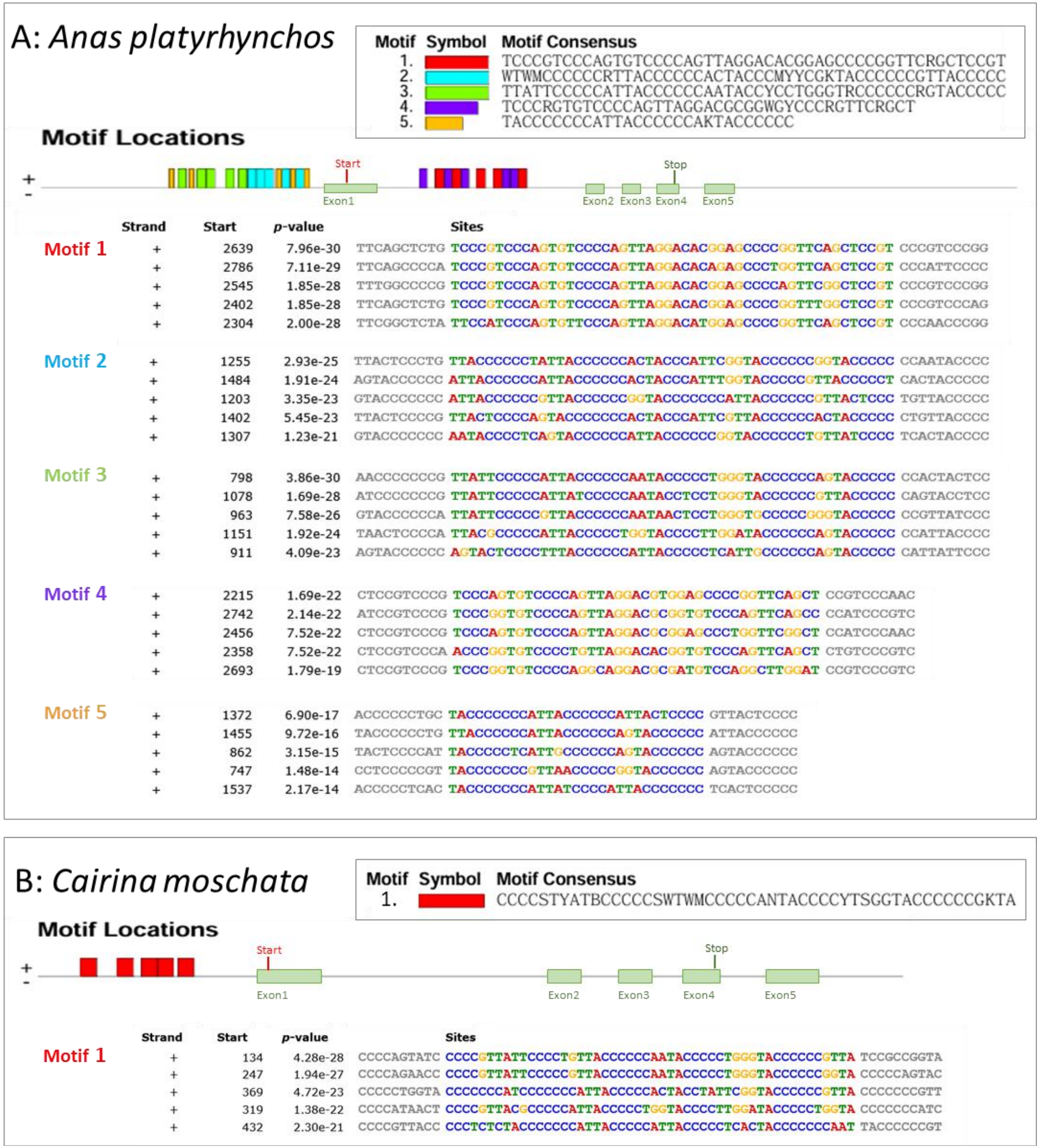
Locations of the motifs identified by the MEME suite software in the RARRES2 gene sequence of Anas platyrhynchos and Cairina moschata. The *RARRES2* gene and its flanking sequences in *Anas platyrhynchos* and *Cairina moschata* described in Supplementary Document 4 and Supplementary Document 7, respectively, were used to search for repeated motifs using the MEME suite software (https://meme-suite.org/meme/tools/meme). In *Anas platyrhynchos* (A), each of the five identified motifs showed five locations. Three repeated motifs located upstream Exon 1 (Motif 2 in blue, Motif 3 in green, and Motif 5 in orange) whereas the two others located between Exon 1 and Exon 2 (Motif 4 in purple and Motif 1 in red). In *Cairina moschata*, a unique motif was identified, showing five locations upstream Exon 1. p-value: The probability that an equal or better site would be found in a random sequence of the same length conforming to the background letter frequencies.

## Discussion

### Plasma chemerin as a biomarker of hepatic steatosis and fatty liver quality in mule ducks

Chemerin is mainly produced by the adipose tissue and the liver. In humans, circulating levels of chemerin are higher in patients with NAFLD (Ren et al. 2022). While the chemerin system is well described in humans and chickens, no data were available in ducks and particularly in mule ducks, which are raised and overfed for fatty liver production. We thus chose to study the expression of the chemerin system (chemerin and its two main receptors CMKLR1 and GPR1) and evaluated its correlation with available parameters linked to lipid metabolism.

Consistent with findings in humans, chemerin abundance strongly increased between non-fatty ducks and high-fatty ducks that mimics NAFLD (P-value < 0.001, in both designs). This result is really robust as it was shown in both designs. It was also strongly positively correlated with the liver weight during the overfeeding period (r = 0.91, Figure 4). These results contrast with the previous work in chickens and turkeys where plasma chemerin was negatively correlated with fattening status (Bernardi 2021, Diot 2015, Mellouk 2018a,b,c). The contrasting results observed in different bird species may be explained by variations in gene structure, which will be discussed later on.

The objective of the study was to analyze if chemerin abundance and the expression of *RARRES2* and chemerin receptors are promising predictors of duck fatty liver quality. By pooling the results of the two designs and increasing the number of samples, the plasmatic chemerin abundance was significantly correlated with technological yield (r = 0.36, Figure 5). Thus, chemerin could be a promising predictor of fatty liver quality. Additionally, the presence of chemerin in the liver of ducks was highlighted, but its abundance did not increase during the overfeeding period in both experimental designs (P > 0.05; Figure 3C and 3D), in accordance with previous results on mice (Krautbauer et al., 2013). It could be hypothesized that the synthesized chemerin is quickly secreted into the circulatory system, thereby preventing its accumulation in the liver.

To better understand the synthesis of chemerin, the expression of the *RARRES2* gene, which encodes the chemerin, was studied in the liver and abdominal adipose tissue, which are the main sites of chemerin production. Hepatic *RARRES2* expression during the overfeeding period was reduced (P-value = 0.001, Figure 3E) and showed a tendency to decrease in the AAT (P = 0.103, Table 1) in the MetEpiC design, whereas it was not affected by the time in the OPTICAN3 design (P > 0.05; Figure 3F). On the contrary, it was associated with NAFLD in humans (Dicke 2013, Krautbauer 2013, Levin 2019) and mice (Krautbauer et al. 2013).

Chemerin induces cell signaling by binding to CMKLR1 and GPR1 receptors. Therefore, the expression of the genes encoding these receptors was studied in the liver and the AAT before and after overfeeding. In the MetEpiC design, the expression of *CMKLR1* was not affected by the overfeeding period in the liver (P > 0.05; Table1). Conversely, in OPTICAN3 design, it increased in the liver (P < 0.001; Table 2). This discrepancy between the two designs may be explained by the different lines of mule duck used in each study. In humans, the role of chemerin in the progress of NAFLD remains controversial. Actually, *CMKLR1* expression was significantly more higher in patients with NAFLD than in controls in a study of Döcke et al. (2013), whereas it was equivalent in controls and in patients with NAFLD in another study (Neumann et al., 2016).

The *GPR1* gene was up-regulated during the overfeeding in both duck designs (P < 0.001 Table1; P = 0.006 Table 2), but remained stable in the AAT (P > 0.05; Table 1). Therefore, the higher expression of the *CMKLR1* and *GPR1* in the liver of overfed ducks could indicate greater sensitivity to circulating chemerin in ducks with NAFLD. However, a negative feed-back regulation of hepatic lipid metabolism via chemerin and its action throughCMKLR1 and GPR1 has also been reported (Zhu et al., 2021).

### In ducks, the RARRES2 gene differs from that of chicken by the presence of a long sequence upstream of exon 1 containing repeated stretches of cytosines

Plasma chemerin levels are known to be negatively correlated with fattening status in chicken (Bernardi et al., 2021; Diot et al., 2015; Mellouk et al., 2018b, 2018a, 2018c). However, our results showed that it is the opposite in mule duck. We therefore decided to compare the *RARRES2* gene features between chickens and ducks. In this attempt, we first sequenced the *RARRES2* gene of the two parental lines of the mule ducks from the MetEpiC experimental design. *De novo* sequencing work carried out on the three female common ducks validated a sequencing strategy without reference sequences. Indeed, the sequence obtained matched perfectly with that of *Anas platyrhynchos* available in the NCBI database. We thus applied the same *de novo* sequencing strategy to sequence the *RARRES2* gene in the three male Muscovy ducks. We were then able to compare the *RARRES2* gene among four avian species namely *Anas platyrhynchos*, *Aythya fuligula*, *Cairina moschata*, and *Gallus gallus.* This analysis demonstrated a high degree of sequence alignment for the *RARRES2* gene between *Aythya fuligula* and *Cairina moschata*. We also noted a high GC content in the *RARRES2* gene for the three duck species we studied, *Anas platyrhynchos*, *Aythya fuligula*, and *Cairina moschata*, as well as in *Gallus gallus*, which showed a more moderate GC content. The high GC content in these four species promotes the presence of numerous motifs that facilitate the formation of G-quadruplexes (G4). These are four-stranded secondary structures that form in guanine-rich regions of single-stranded DNA or RNA. They contain at least four runs of at least two guanines separated by random nucleotides, sharing the consensus sequence G_(2-7)_-N_(1-7)_-G_(2-7)_-N_(1-7)_-G_(2-7)_-N_(1-7)_-G_(2-7)_ (Frasson et al., 2022; Kolesnikova and Curtis, 2019; Obara et al., 2024; Spiegel et al., 2020; Teng et al., 2021). They are known to be present in the 3’ single-stranded overhang of telomeres (Shiekh et al., 2024; Xu and Komiyama, 2023), in replication sites and in promoter regions (Chen et al., 2022; Esain-Garcia et al., 2024; Shen et al., 2021; Varshney et al., 2020). Consequently, they are involved in several critical biological functions such as telomere protection, DNA replication, and gene transcription. Moreover, RNA G-quadruplexes (rG4s) are reported as being involved in translation, alternative splicing modulation, alternative polyadenylation and RNA localization (Cammas and Millevoi, 2016; Fay et al., 2017; Georgakopoulos-Soares et al., 2022; Kharel et al., 2020; Lyu et al., 2021; Razumova et al., 2025). Furthermore, the *RARRES2* gene and its flanking sequences also contained stretches of guanines and of cytosines, able to fold in stable intrastrand secondary structures. These three characteristics (high GC content, motifs capable of forming G4 structures, and guanine and cytosine sequences capable of folding into stable intrachain secondary structures) were common to all four avian species studied, whether ducks or chickens. All three have already been described in avian genes (Abe and Gemmell, 2014; Beauclair et al., 2019). Finally, one feature that distinguished the *RARRES2* gene in ducks from that in chickens was the presence of a long sequence containing repeated stretches of cytosines. Thus, in both *Anas platyrhynchos* and *Cairina moschata*, we were able to identify at least one motif, repeated five times and located upstream of exon 1.

In conclusion, the plasma chemerin could be a promising predictor of fatty liver quality in overfed ducks, although further studies with a larger number of animals are required. Additionally, a strong positive correlation between plasma chemerin and fattening status was observed in ducks, to what was reported in chickens. These differences could be explained by variations in the *RARRES2* gene sequence. Specifically, we identified a unique feature distinguishing the *RARRES2* gene in ducks from that in chickens. It can be assumed that this motif plays a role in regulating *RARRES2* gene expression in ducks, which could explain the observed differences in the correlations between fattening status and plasma chemerin levels compared to chickens. However, further research is needed to elucidate the role of these repeat motifs in *RARRES2* gene expression in ducks.

## Ethics approval

For this project, we reused tissue samples that had already been collected during the MetEpiC and OPTICAN3 projects. The MetEpiC experiment was conducted at AVIPOLE-Palmiped Farming Systems Facility – INRAE (Benquet, France, accreditation number: B40-037-1) and received the French Minister of Higher Education, Research and Innovation authorization (APAFIS#1847-2015092213418825v2). The OPTICAN3 project was conducted at the Ferme expérimentale de l’Oie et du Canard (Coulaures, Dordogne, France, accreditation number: A24-137-1). Therefore, this new project did not require the production or sacrifice of supplementary animals and respected the 3R recommendations.

## Data and Model availability statement

Original FASTQ files from all sequencing runs are available in the NCBI Sequence Read Archive (SRA) under the BioProject accession number PRJNA1474441. All computational scripts used for the bioinformatic analyses are available via GitHub at: https://github.com/walchmathilda-byte/rarres2-ont-amplicon-analysis.git.

The sequences are available with the following GenBank accession numbers:

- SUB16190367 NanoSangerMet4832 PZ544429

- SUB16190367 NanoSangerMet7301 PZ544430

Additional datasets used and analysed during the current study are available from the corresponding author.

## Declaration of Generative AI and AI-assisted technologies in the writing process

The authors did not use any artificial intelligence assisted technologies in the writing process.

## Declaration of interest

None

## Acknowledgements

The authors thank the entire staff of the INRAE-Palmiped Farming Systems (DOI: 10.17180/r1vp-t666) who took care of animal breeding for the MetEpiC experimental protocol. They are very grateful to Aurélie Sécula who was responsible for sample and data traceability of the MetEpiC experimental protocol.

The authors also thank the Ferme expérimentale de l’Oie et du Canard (Coulaures, France) for funding OPTICAN3 experimental design and for rearing and overfeeding the ducks.

## Financial support statement

This work, carried out as part of the Chem-Express project, received financial support from the CIFOG (Comité national interprofessionnel des palmipèdes à foie gras).

## Notes

https://github.com/walchmathilda-byte/rarres2-ont-amplicon-analysis.git

https://www.ncbi.nlm.nih.gov/nuccore/3349172417

https://www.ncbi.nlm.nih.gov/nuccore/3349172419

### Competing Interest Statement

The authors have declared no competing interest.

