## Supplementary file: Figures S1 to S3, Tables S1 to S4 and Materials S1 to S10 for "Chemerin system and energy metabolism in mule ducks: focus on RARRES2 sequence features"


#### Supplementary file content


Supplementary Figure S1. Overview of the overlapping amplicons generated for each individual, for Nanopore sequencing of the *RARRES2* gene ... 2

Supplementary Figure S2. Comparison of protein sequences in 3 duck species: *Anas platyrhynchos*, *Aythya fuligula* and *Cairina moschata* ... 3

Supplementary Figure S3: Visualization of GC percent and Tandem repeats in *RARRES2* gene in *Gallus gallus* (A) and *Anas platyrhynchos* (B) in the UCSC database (https://genome-euro.ucsc.edu/ ; visited on 2026-03-11) ... 4

Supplementary Table S1: Primer pairs used to study the stability of the expressions of five potential reference genes for qPCR analysis and the expression of three genes of interest in the chemerin system ... 6

Supplementary Table S2: Primer pairs used to generate overlapping amplicons for nanopore sequencing and total number of reads obtained for each amplicon in each animal. ... 7

Supplementary Table S3: Variants detected in Exon 1 and Exon 3 among the 3 female common ducks ... 9

Supplementary Table S4: Variants detected in Exon 1 and Exon 3 among the 3 male Muscovy ducks 10

Supplementary Material S1: Sequence of RARRES2 gene in *Anas platyrhynchos* and *Aythya fuligula* 11

Supplementary Material S2: Sequence of the gene *RARRES2* in *Anas platyrhynchos* and in *Cairina moschata* using *de novo* read assembling with Sanger technology ... 17

Supplementary Material S3: Sequence of RARRES2 gene in Anas platyrhynchos and in Cairina moschata using Nanopore technology ... 21

Supplementary Material S4: NCBI datasets for the *RARRES2* gene in *Anas platyrhynchos* ... 24

Supplementary material S5: NCBI datasets for the *RARRES2* gene in *Aythya fuligula* ... 31

Supplementary Material S6: *RARRES2* gene and its flanking sequences in the female common duck Met4832 ... 38

Supplementary Material S7: *RARRES2* gene and its flanking sequences in the male Muscovy duck Met7301 (*Cairina moschata*) ... 43

Supplementary Material S8: NCBI datasets for the *RARRES2* gene in *Gallus gallus* ... 47

Supplementary Material S9: *RARRES2* mRNA and protein sequences in four avian species; *Gallus gallus*, *Anas platyrhynchos*, *Aythya fuligula*, and *Cairina moschata* ... 55

Supplementary Material S10: Presence of a long sequence containing repeated cytosine stretches in the region upstream of the *RARRES2* gene, observed in ducks and absent in chicken ... 59

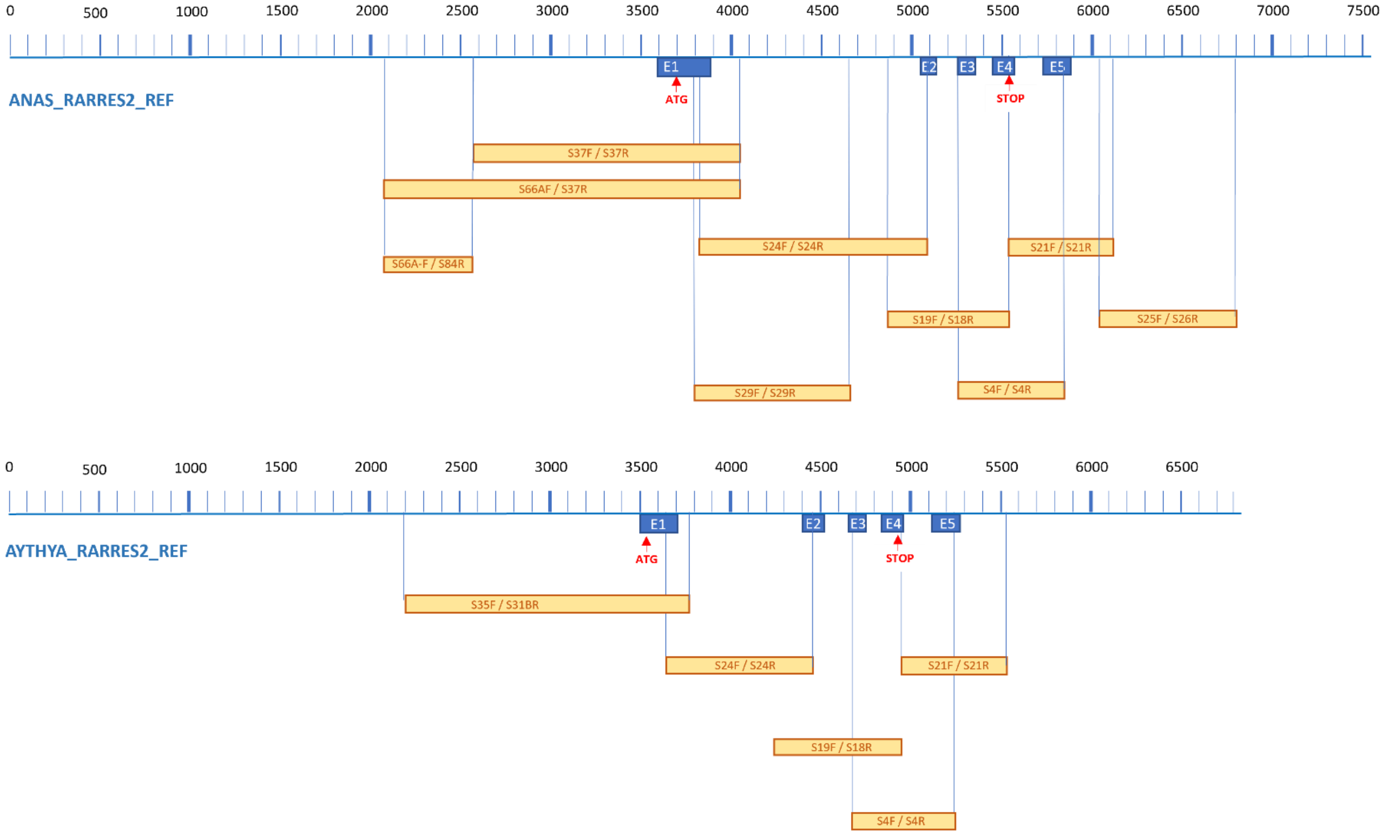


**Supplementary Figure S1. Overview of the overlapping amplicons generated for each individual, for Nanopore sequencing of the *RARRES2* gene**

The two reference sequences were extracted from the NCBI database and called ANAS_RARRES2_REF and AYTHYA_RARRES2_REF. They are both given in Supplementary File 1. The location of the exons is indicated for both of them. For nanopore sequencing of the RARRES2 gene in Pekin ducks and Muscovy ducks, overlapping amplicons were generated for each individual using the primers described in Supplementary table 2. The position of the amplicons is indicated relatively to each of the two reference sequences.

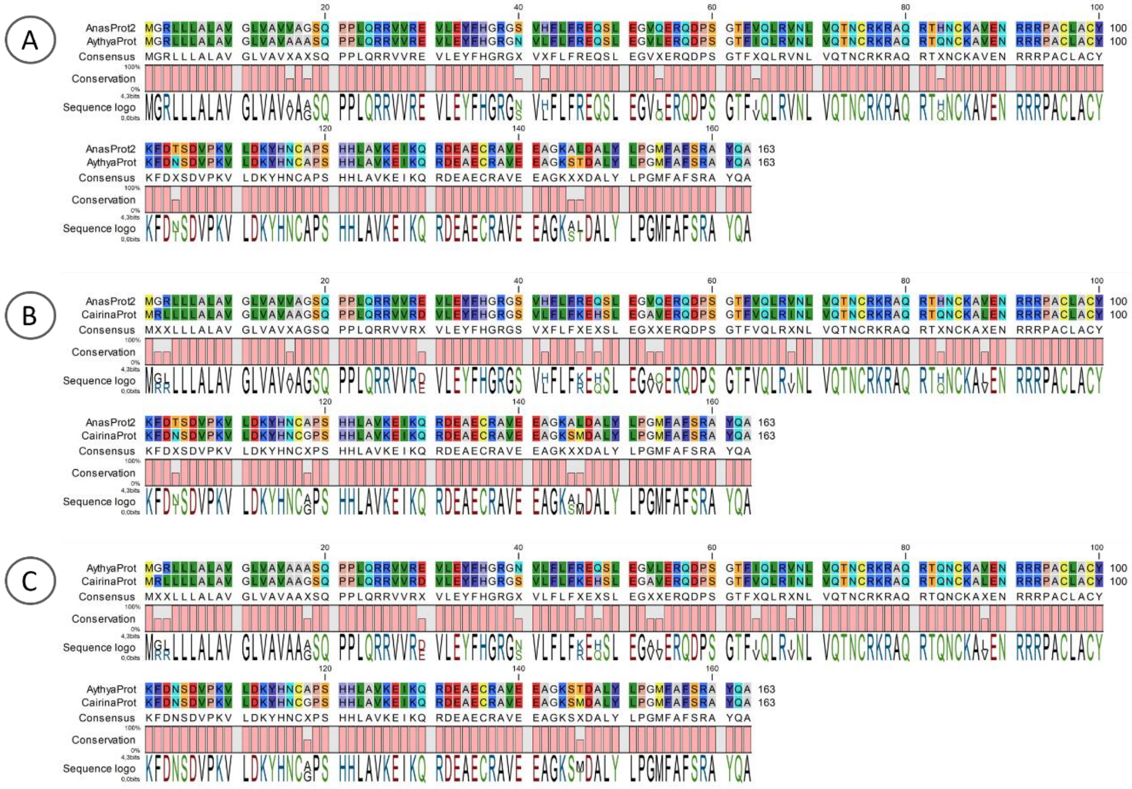


**Supplementary Figure S2. Comparison of protein sequences in 3 duck species: *Anas platyrhynchos*, *Aythya fuligula* and *Cairina moschata***

Alignments were performed using the Create Alignment tool in Qiagen's CLC Main Workbench 7.9.1 software (https://digitalinsights.qiagen.com). Both in *Aythya fuligula*, and *Cairina moschata*, the protein is 163 amino acids (aa) in length. In *Anas platyrhynchos*, the predicted CDS has a length of 594 bases (b), leading to a protein of 198 aa. However, an initiation codon located 105 b downstream could be used to produce a protein of 163 aa, as in *Aythya fuligula* and *Cairina moschata*. This shorter protein sequence was used in *Anas platyrhynchos* for the alignments. A: alignment of *Anas platyrhynchos* and *Aythya fuligula* protein sequences. B: alignment of *Anas platyrhynchos* and *Cairina moschata* protein sequences. C: alignment of *Aythya fuligula* and *Cairina moschata* protein sequences.

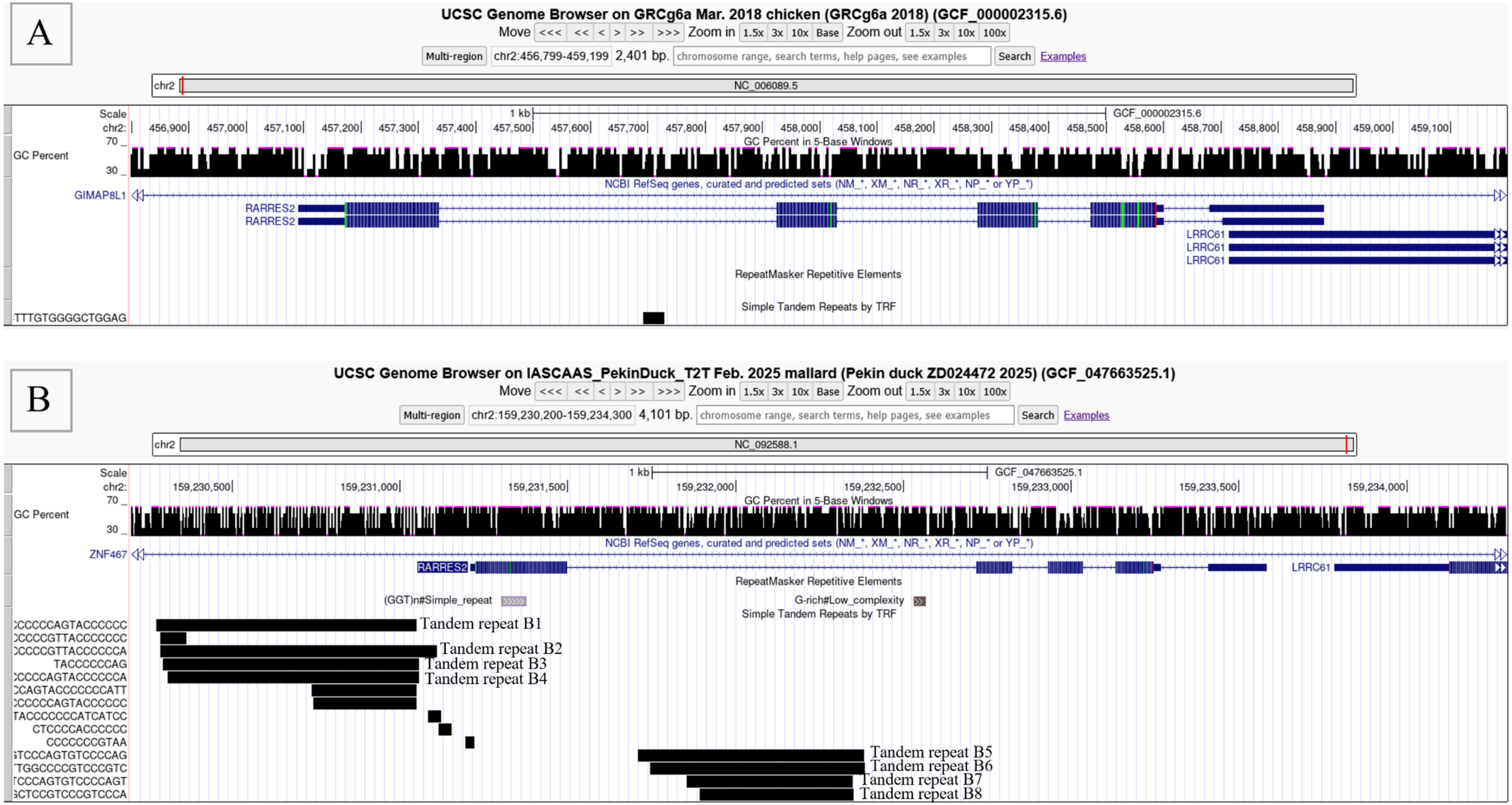


**Supplementary Figure S3: Visualization of GC percent and Tandem repeats in *RARRES2* gene in *Gallus gallus* (A) and *Anas platyrhynchos* (B) in the UCSC database (https://genome-euro.ucsc.edu/ ; visited on 2026-03-11)**

The largest tandem repeats are noted and described here:

Tandem repeat B1: 777 bp long; repeat unit element CCCCCCAGTACCCCCCCGTTACTCCCCCATTACCCCCCAATACCCCCCAGTA.

Tandem repeat B2: 825 bp long, repeat unit element CCCCCGTTACCCCCCAGTACCCCCCCATTAC.

Tandem repeat B3: 764 bp long, repeat unit element TACCCCCCAG.

Tandem repeat B4:750 bp long, repeat unit element CCCCCAGTACCCCCCAGTACC

Tandem repeat B5: 674 bp long; repeat unit element GTCCCAGTGTCCCCAGTTAGGACGCGGTGTCCCGGTTCGGCTCCGTCCC.

Tandem repeat B6: 639 bp long, repeat unit element
TTGGCCCCGTCCCGTCCCAGTGTCCCCAGTTAGGACACGGAGCCCCAGTTCAGCTCCGTCCCAACCCAGTGTCCCCAGGCAGGGGTGTA
CCGGTTCAGCTCTATCCCATCCCAGTGTCCCCAGTTAGGACACGGAGCCCCGGTTCAGCTCCGTCCCAACCCGGTGTCCCCAGGCAGGAC
ACGATGTCCCAGTTCAGATCCGTCCCGTCCCAGTGTCCCCAGTTAGGACACGGAGCCCCAGTTCAGCCCCATCCCGTCCCAGTGTCCCCA
GTTAGGACACAGAGCCCTGGTTCAGCTCCATCCCAACCCGGTGTCCCCAGGCAGGGGTGTCCCAGT.

Tandem repeat B7: 495 bp long, repeat unit element
TCCCAGTGTCCCCAGTTAGGACACGGAGCCCCGGTTCAGCTCCATCCCAACCCGGTGTCCCCTAGGACACGGTGTCCCAGTTCAGCCCCG
TCCCGTCCCAGTGTCCCCAGTTAGGACACGGAGCCCCAGTTCGGCTCCGTCCCG

**Supplementary Table S1: Primer pairs used to study the stability of the expressions of five potential reference genes for qPCR analysis and the expression of three genes of interest in the chemerin system**

| Gene | Species | Accession number | Forward primer | Reverse primer | Reference |
|---|---|---|---|---|---|
| GAPDH | *Anas platyrhynchos* | XM_005016745.3 | GGTTGTCTCCTGCGACTTCA | TCCTTGGATGCCATGTGGAC | Chapman et al., 2016 |
| HMBS | *Gallus gallus* | XM_417846 | GGTTGAGATGCTCCGTGAGTTT | GGCTCTTCTCCCCAATCTTAGAA | Staines et al., 2016 |
| NDUFA10 | *Anas platyrhynchos* | XM_013104392.2 | CCTGAAGTTCAACAAGGGGC | TCTGGAACGAAGTGAGGGAC | Chapman et al., 2016 |
| RPS13 | *Anas platyrhynchos* | XM_005015078.1 | AAGAAAGGCCTGACTCCCTC | TGCCAGTAACAAAGCGAACC | Chapman et al., 2016 |
| TBP | *Gallus gallus* | XM_005020207.3 | CTTCGTGCCCGAAATGCT | GCGCAGTAGTACGTGGTTCTCTT | Staines et al., 2016 |
| RARRES2 | *Gallus gallus* | NM_001277476.1 | CGCGTGGTGAAGGATGTG | CGACTGCTCCCTAAAGAGGAACT | Mellouk et al, 2018 |
| CMKLR1 | *Gallus gallus* | NM_001282407.2 | CGGTCAACGCCATTTGGT | GGGTAGGAAGATGTTGAAGGAA | Mellouk et al, 2018 |
| GPR1 | *Gallus gallus* | NM_001282407.2 | ACCTGCCTGAGGAAGAAGAA | AAAGGCCAGTGGAAGCCCAT | Mellouk et al, 2018 |

**Supplementary Table S2: Primer pairs used to generate overlapping amplicons for nanopore sequencing and total number of reads obtained for each amplicon in each animal.**

| Amplicon | Forward primer / Reverse primer | Animal | Sex[1] / species[2] | Total reads |
| --- | --- | --- | --- | ---: |
| S66AF/S84R | CACCCCCAGTACCGTTATCG / ACATCGGGCAACTCTATGGT | Met4832 | F / CD | 73,190 |
| | | Met4885 | F / CD | 52,409 |
| S66AF/S37R | CACCCCCAGTACCGTTATCG / GCCGTGGTTAATGAGTAGCC | Met4832 | F / CD | 1,250 |
| S37F/S37R | CGCTACCATAGAGTTGCCCG / GCCGTGGTTAATGAGTAGCC | Met4830 | F / CD | 374 |
| | | Met4832 | F / CD | 2,484 |
| | | Met4885 | F / CD | 2,157 |
| S24F/S24R | CACTTCCTCTTCAGGGAGCA / CCTCTTCCTGCAGTTGGTCT | Met4830 | F / CD | 78,690 |
| | | Met4832 | F / CD | 122,345 |
| | | Met4885 | F / CD | 85,559 |
| S29F/S29R | GTGCTCGAGTACTTCCACGG / CCGAACCAGGGCTCTGTG | Met4830 | F / CD | 26,318 |
| | | Met4832 | F / CD | 52,409 |
| | | Met4885 | F / CD | 36,901 |
| S19F/S18R | ACCAACTTTTCGGGTCCCTC / CCGCCCTAGGCCTGATAA | Met4830 | F / CD | 65,763 |
| | | Met4832 | F / CD | 74,016 |
| | | Met4885 | F / CD | 68,195 |
| S4F/S4R | CCTGGCGTGCTACAAGTTTG / TGCATGTGGACACTGCCTAG | Met4830 | F / CD | 77,154 |
| | | Met4832 | F / CD | 75,889 |
| | | Met4885 | F / CD | 58,158 |
| S21F/S21R | TTCGCCTTCTCCAGAGCTTA / GGGCTGTGCAGTAAAGGTGT | Met4830 | F / CD | 68,191 |
| | | Met4832 | F / CD | 51,977 |
| | | Met4885 | F / CD | 75,791 |
| S25F/S26R | CAGGCTCAGGAGGGATGTG / GCTCAGCAACCCCGTCTG | Met4830 | F / CD | 32,990 |
| | | Met4832 | F / CD | 35,463 |
| | | Met4885 | F / CD | 24,663 |

| | | | | |
|---|---|---|---|---|
| S35F/S31BR | TTGCCCGATGTGTGCTAGAG / GGTTCCCCACGGTTCCCC | Met7301 | M / MD | 905 |
| | | Met7318 | M / MD | 8,215 |
| | | Met7490 | M / MD | 1,706 |
| S24F/S24R | CACTTCCTCTTCAGGGAGCA / CCTCTTCCTGCAGTTGGTCT | Met7301 | M / MD | 22,197 |
| | | Met7318 | M / MD | 18,245 |
| | | Met7490 | M / MD | 41,185 |
| S19F/S18R | ACCAACTTTTCGGGTCCCTC / CCGCCCTAGGCCTGATAA | Met7301 | M / MD | 86,457 |
| | | Met7318 | M / MD | 58,159 |
| | | Met7490 | M / MD | 49,695 |
| S4F/S4R | CCTGGCGTGCTACAAGTTTG / TGCATGTGGACACTGCCTAG | Met7301 | M / MD | 31,217 |
| | | Met7318 | M / MD | 58,505 |
| | | Met7490 | M / MD | 46,325 |
| S21F/S21R | TTCGCCTTCTCCAGAGCTTA / GGGCTGTGCAGTAAAGGTGT | Met7301 | M / MD | 34,506 |
| | | Met7318 | M / MD | 27,512 |
| | | Met7490 | M / MD | 48,837 |

[1] Sex of the animal: F for female and M for male.

[2] Species of the animal: CD for common duck and MD for Muscovy duck.

**Supplementary Table S3: Variants detected in Exon 1 and Exon 3 among the 3 female common ducks**

| Position | Exon | Animal | REF_4832_IGV | ALT_IGV | %_REF_IGV | %_ALT_IGV | Nb_counts | bcfTool | Clair3 | iVar | Sanger | Nb_reads Sanger |
|---|---|---|---|---|---|---|---|---|---|---|---|---|
| 964 | Exon 1 | Met4830 | G | C | 56% | 40% | 25 | Yes | Yes | Yes | No | 10 reads/10 : G |
| 1007 | Exon 1 | Met4830 | T | C | 58% | 42% | 26 | Yes | Yes | Yes | No | 10 reads/10 : T |
| 1026 | Exon 1 | Met4830 | C | G | 70% | 26% | 27 | Yes | Yes | Yes | No | 8 reads/8 : C |
| 2552 | Exon 3 | Met4832 | A | G | 68% | 29% | 93298 | No | Yes | Yes | No | 2 reads/2 : A |
| 2556 | Exon 3 | Met4832 | C | A | 30% | 59% | 89282 | Yes | Yes | Yes | Yes | 1 read/1 : A |
| | | Met4830 | | | 30% | 59% | 110307 | Yes | Yes | Yes | Yes | 2 reads/2 : A |
| | | Met4885 | | | 31% | 58% | 96860 | Yes | Yes | Yes | Yes | 4 reads/4 : A |

Nanopore reads from each female common duck (Met4830, Met4832, and Met4885) were mapped against the NanoSangerMet4832 sequence using minimap2 (v2.28). Variant calling was performed independently using three algorithms with different stringency levels: iVar (v1.4.2), bcftools (v1.9), and Clair3 (v1.0.4). Variant positions were then inspected by Sanger sequencing and visualized in CLC Genomics Workbench 7.9.1 (Qiagen) and IGV (v2.8.13). The variants detected in Exon 1 and Exon 3 are highlighted in yellow in Supplementary Material S6.

**Supplementary Table S4: Variants detected in Exon 1 and Exon 3 among the 3 male Muscovy ducks**

| Position | Exon | Animal | REF_7301_IGV | ALT_IGV | %_REF_IGV | %_ALT_IGV | Nb_counts | bcfTool | Clair3 | iVar | Sanger | Nb_reads Sanger |
|---|---|---|---|---|---|---|---|---|---|---|---|---|
| 833 | Exon 1 | Met7301 | T | A | 60% | 37% | 1114 | Yes | No | Yes | No | 1 read T |
| | | Met7490 | T | A | 72% | 24% | 1855 | Yes | No | Yes | No | 1 read T |
| 845 | Exon 1 | Met7301 | A | G | 18% | 82% | 18373 | Yes | Yes | Yes | No | 1 read A |
| | | Met7318 | A | G | 60% | 38% | 22137 | Yes | No | Yes | Yes | 1 read A<br>1 read G |
| | | Met7490 | A | G | 17% | 82% | 33030 | Yes | Yes | Yes | No | 2 reads/2 A |
| 1823 | Exon 3 | Met7490 | C | T | 55% | 41% | 71401 | Yes | Yes | Yes | No | 3 reads/3 C |
| 1854 | Exon 3 | Met7301 | A | G | 63% | 33% | 78195 | No | Yes | Yes | No | 3 reads/3 A |
| | | Met7318 | A | G | 63% | 32% | 81834 | Yes | Yes | Yes | No | 3 reads/3 A |

Nanopore reads from each male Muscovy duck (Met7301, Met7318, and Met7490) were mapped against the NanoSangerMet7301 sequence using minimap2 (v2.28). Variant calling was performed independently using three algorithms with different stringency levels: iVar (v1.4.2), bcftools (v1.9), and Clair3 (v1.0.4). Variant positions were then inspected by Sanger sequencing and visualized in CLC Genomics Workbench 7.9.1 (Qiagen) and IGV (v2.8.13). The variants detected in Exon 1 and Exon 3 are highlighted in yellow in Supplementary Material S7.

### Supplementary Material S1: Sequence of RARRES2 gene in *Anas platyrhynchos* and *Aythya fuligula*

#### ANAS_RARRES2_REF (*Anas platyrhynchos*; 7,501 pb)

>NC_051773.1:164160000-164167500 *Anas platyrhynchos* isolate Z2 breed Pekin duck chromosome 2, ZJU1.0, whole genome shotgun sequence (7501 pb)

GGTGCTCCCCGCTGGCTGCCCTGGCGCCTGTCACAACTTCCCCAAATGCCAACCCCAAAAGGAAAACCTCACACGGGGGCCGAGAGCAG
CCCCCCGGCGACCGGAGGGGGGGGGAGAAAATCACCGGGGGGGGCAGCTCCCGACCCCCAGGAGGCCGCCGGGCGGCACAAAAGGC
AAGGCCGGGCCCCCCCCGCCCCGCACGCGCGCAGCCCTCGGGGCACGGCGGATCCCCGGGGACCCCTCATCCCCCCCACCCCCCAAA
AAAACCTACCTGGGGAGCCCCCCCGGCGGACATGGTGCCCCCACTGGGGGCCGTGGGGCGCGGGGGGGTGGCGGCGGCCGTGTCCTC
CCCCTCCAGCTTCCAGGGCGGGCTCGGCTCTTCCCCAACTTCCTCCAAATGGCTGCGGCGGGGGCCCTGCGGGAGCCGAGGGGAGCGG
TGAGCGCGGTGGGGGCGGTTTGGGGGGGGGCACGGCGGGAGCCCCCCCAAATTCCTCCTCCTGCGAGCTCTCCGAGGGGGGAAGGAA
GGAGCCAGCCCCGGGGTCTGGCCCGAGTTCAGGGGCTCTGTTTACAGGAAAACCTCCCCGCGGCCCGCGCGCCGAGCGCTGCCGGGAG
TTGTAGTCCTGCAGCTGGGGGGGGGGGGACGGGGGGGGGATAAAATGCGGCCCCCGTGGCTCCGGGTTCAAACCCATTTAGGGTTTTGG
GGGGTTTGGGGGGTTTGGGGGGGGTCCCCGAGCCGGCCCCGCAGCCCTGAGCGTGTTTTGGGGTGGTTTTTGGGGGGGGTTGGCAGGC
ATGGCTGCGGGGGGGGTCGGATGGCTGCAGTCCCCCACCCTATATCCCTTTTTTTCTCTTTTCTGCCCCATTTTTAGGGACGCCCGGGCTG
GATTTGCCCCGAATGATGCAACCAGCACCAAATTGGGGGATTCAGGTCTCCAAGCACCCGCGGGGGCAGCAGGGGGTCCCCAAATAGTG
ACCAGGGCGGGACAGATCCTACAGACCCCAAAACTGCCCCGGGCTCCTCGGGGACCCCTCCCCATATTTTGGGGGGGGGTTGATGAGCC
CCTGGACTCTTTTGGGATCGTTTTTGGGGCCCTGGTTGGAGCCGCCCTGGCAGCTCGCCGGGACCGAGGGCTGGGACTGGGAGTGGTGC
GCCCGGGGTGCTGCAGGCACCGGTATCGCGATACTGGGAGCTACTGGGAGCTACTGGTGTCACAGCACCGAGGGGCTCGCTGCTAGGT
GCTGGTGTCGCGATACTGAGCACCCGCTATTAGCCACTGGTATCGTGATACTGGGAGACTCATCGTTAGGCACTGGTATTGTGACACTGAG
CACCCAACCGTTAGGCATCGGTATCGTGACACCGAGGACCCACTGTGAGCCACGAGTATCGTGACACGGGTATCGTGCTAGGCACAGGTA
TCGTGATACTGAGCGATTCACCAATAGCCACCGGTATCGTGACAGCAAGGGATCCACCACTAGGCAGTGGTATCACGATATTGAGCACCCA
TTAGCCACTGGTATCATGACACCAAGAGACCCAGCATTAGGCACTGGTATCGCGATATTGAGCACCCATCAGCCACCGGTATCACGATTCT
GGGGGACCCAGCATCAGGCACTGGTATGGTACTGGGAGACTCTGTTGTGATACTGGGAGACTCTATCGTGATACTGGGTGACTCACCGTT
AGGCACTGCTATCGTGATACTGAGCACCCAGTGTTACTCTGCGTTATCACGACACTGAGCACCCATCAGCCACCGCTATCACGATTCTGGG
GACCCAGCGTCAGGCACTGGCATGACACTGGGTGACTCTATCGCGATACTGGCTGACTCACCATTACCCACTGGTATGACACTGGGCGAC
CATATCGCGATATGAGGGACTCACCGACAGCCCCCGGTACCTCAGTGCCGATGGATTCACCATTAGCCCCTACTATCGCGATAACAGCTGA
CTCACCATCACCCCCAGTACCATTATCGCGACATCGATCCCCCCGTTTCCCCTTCTATCACCCCCCCACCCCCCCCAGCCGGTACCGGGA
CCGCCCCCGGCCACACACAGAGGCCGCGGGGGGGGCCTCGGGGGCTCCGCTCCGGCAGCCGCAGGCCCGGGGGCTCCGGGGGCGGG
CGGGGGCGGCGGCTCCGCGATACGGGGGGCACCGGGGCCCCTCCCCCCGCCGCTCCCCCCCCCCCCCCCCCACCGGGCCCCGTTCCC
CGCCCCCCCCCCCCCACGGCCCCGGGGCCGCCTCCCCGGGGGACTCACGGCCGCCGGCGTCCCGCGGCGTGATGACGTCGCCGCGGC

GTGCTGACGTCGCCGCGGCGCGGTGACGCCGCCGCGACGATGACGTCAGCGCGGCGGCGACGCCGGCTGGGTGTGAAGGGGGGGGG
GGGGGGGGGGGGGGGGGGGGGTTAAAGCCGCGCCCGCCGCGGGGGCTGCTGGGAGTTGTAGTTCCCGCCCATCCCGCCCGCCACAGC
ACTTCCGGGTCACCCTCCCCAACCCAGGGGCGGGCCGGAAGTAGCGCGCGGCACCATAGAGCGCGCACCTAGAGCGGCGCTACCATAG
AGTTGCCCGATGTGTGCTAGAGCGCCCCCTGCCGGCCCCCTCAGTCCTCCCCCCTTACCCCCCCGTTAACCCCCGGTACCCCCCCAGTAC
CCCCCCCGTTATTCCCCCAGTACCCCCCAATGCCCCCTGGGTACCCCCCATTACCCCCCCACTACCCCCATTACTCCCCATTACCCCCTCA
TTGCCCCCCAGTACCCCCAGTACCCCCAGTACCCCCAGTACTCCCCTTTACCCCCCATTACCCCCTCATTGCCCCCAGTACCCCCCATTAT
TCCCCCGTTACCCCCCAATAACTCCTGGGTGCCCCCGGGTACCCCCCGTTATCCCCTGTACCCCCCGGGACCCCTCGGTACCCCCCCATT
CCCCCCCCAGATCCCCCCGTTATTCCCCCATTATCCCCCAATACCTCCTGGGTACCCCCCGTTACCCCCAGTACCTCCCCGTAACTCCCCA
TTACGCCCCCATTACCCCCTGGTACCCCTTGGATACCCCCCAGTACCCCCCCATTACCCCCGTTACCCCGGTACCCCCCATTACCCCCCGT
TACTCCCTGTTACCCCCCTATTACCCCCACTACCCATTCGGTACCCCCGGTACCCCCCAATACCCCTCAGTACCCCCATTACCCCCCGGTA
CCCCCCTGTTATCCCCTCACTACCCCCCTGCTACCCCCCCATTACCCCCCATTACTCCCCGTTACTCCCCAGTACCCCCCCACTACCCATT
CGTTACCCCCCACTACCCCCCTGTTACCCCCCATTACCCCCCATTACCTCCCAGTACCCTCCAGTACCCCCCATTACCCCCCACTACCCATT
TGGTACCCCCGTTACCCCCCTGTTACCCCCCCGTTACCCCCTCACTACCCCCCCATTACCCCCATTACCCCCCCATTACCCCCCTCACTCC
CCCCCGCACCCCCCCCTCCCCCTCCACCCCCTCCTCCCCATCCCCCCTTTCCCCCACCCCGTGCCCGCCGCCCTCCCGCTCCCAACACCT
CCCCATAACCCCCCCGTAACCCCCCCCATGGGTGCGCCTCCTCCCGGGGGGGCGGAGCGGGGCCGTTCGGGGCCGTTTGGGACCGGAG
AAGAAGCAGCGGCGGCGGTGGCGGTGGTGGCGGTGGTGGCGGTGGCGGCGATGGGGCGGCTGCTGCTGGCCCTCGCCGTGGGCTTGG
TGGCCGTGGTGGCCGGTAGCCAGCCCCCCCTGCAGCGGCGCGTGGTGCGGGACGTGCTCGAGTACTTCCACGGCCGGGGCTCCGTGCA
CTTCCTCTTCAGGGAGCAATCCCTCGAGGGGGTGCAAGAGCGGGTGAGTGCCCCGCGGGTACCGTTACCGGCACCGGGGGGGGGGGAC
CCTACCCGTGACCCCGTGACCCCTGCGGGGGTCGTGGTGGGGAGCGCCGGGGGTTTGGGGGTGTCCCGGTGGTGCTGGCCGTGCCCG
TTGGCACGGGGCAGGGTGCGCCGGCGGGGTTCGGCTACTCATTAACCACGGCACCACCGGGAGTGGACTCGGGGACGCCGGGTCCCGG
TGTCCCCGGGCAGGACGCGGTGTCCCAGTTCAGCTCCGTCCTGTCCCAGTGTCCCCAGTTAGGACACGGAGTCCCGGTTCAGCTCCGTC
CCAACCCAGTGTCCCCAGGCAGGGGTGTACCGGTTCGGCTCTATCCCATCCCAGTGTTCCCAGTTAGGACGCGGAGTCCCGGTTCAGCTC
CGTCCCAGTGTTCCCAGTTAGGACGCGGAGCCCCGGTTCAGCTCCGTCCCAGTGTTCCCAGTTAGGACGCGGAGCCCCGGTTCGGCTCC
GTCCCATCCCGGTGTCCCCAGTTAGGACGCGGAGCCCCAGTTCGGCTCCGTCCCAACCCAGTGTCCCCAGGCAGGGGTGTACCGGTTCG
GCTCTATCCCATCCCAGTGTTCCCAGTTAGGACGCGGAGCCCCAGTTCAGCTCCGTCCCAGTGTTCCCAGTTAGGACGTGGAGCCCCGGT
TTGGCTCCGTCCCGTCCCAGTGTCCCCAGTTAGGACGTGGAGCCCCGGTTCGGCTCCGTCCCAGCCCGGTGTCCCCAGGCAGGGGTGTC
CCAGTTCGGCCCCGTCCCATCCCAGTGTCCCCAGTTAGGACACAGAGCCCTGGTTCGGCTCCGTCCCATTCCCCCGGAGCTCCCCCCAG
GCGCTGCCGGTGCTCACGGGGGGTTTGGGGTTGTAGGGACGCCCCCCTCGGAGCCGCTCACCCCTCACGGGGCCTCGGGTTGATTTGG
GGCTGGGTTCGCCCTCGGGGCCGTTGTCCCTGCGCCCATGGGGACGGTGGCAGCAGGAGGGGGCAGGGGGCAGCACAAATTTTCGGGT
CCCTCCTGCTCCTTCCTCGCTACACCCAGGCGGATCCTGCCTCTCCTCACCCCGTGGGCACCCCAAAATATCCCCCCGTGCCCCCCGCGT
CCCCCCCTCCCCGCCTCTTATGGGGTCGTTTCCCTCCCCGCACCAGCAAGACCCCTCGGGGACGTTCGTCCAGCTCCGCGTCAACCTGGT
GCAGACCAACTGCAGGAAGAGGGCGCAGAGGACGCACAACTGCAAGGCGGTGGAGAACCGGGTGAGATTTATGGTTTGGCCCCAAAAAC
GACCCCGTGAACCCCCCCCCCCTCTTTGGGTGGGCTTGGGGTGGGGGGGGGGGCAGCGCCGCTGACCCCGTTGTGTCCCCAGAGGCGG

CCGGCCTGCCTGGCGTGCTACAAGTTTGACACCAGCGATGTCCCCAAAGTGCTGGACAAGTACCACAACTGCGCGCCCAGCCACCACCTG
GCCGTCAAGGTGAGCTATGGGGGGGGCTCCTGGGGGGGCTGCGGGGCACTCATGGGGGTCCCGGAGGTGCCCCGGTGCCACCCCCCT
CGCCCTCTGCCCCGCAGGAGATAAAGCAGCGCGACGAGGCCGAGTGTAGGGCCGTGGAGGAGGCCGGCAAGGCGCTGGATGCCCTCTA
CCTGCCCGGCATGTTCGCCTTCTCCAGAGCTTATCAAGCCTAGGGCGGCTGCCCCAAAACCACGGTGGGTACGGGGACGGCCCCCCCGG
CCCCCCCGGGCACCCACCTCCCTCCCCTGGGTGCCCCTAAACGGGGAGGTGCGGGCGGGGGGCTCGCCCCGCAGCCAGCTTTCAGCTC
CCCCCCTGTCCCCCTCTTTTTCCAGGCCAGCCCTAAAGGATGCTGATCCGGGGCCAGCCCGGCCCCCCGAGCTTGCTGCCCCCCCCAGC
GCTGTGCAATGAAGGGAGGGGGCGTCCTGCAGGCGGCCCCCCCCCCATCCCCCAAAACCCACGCCTAGGCAGTATCCGCACGCACCAGT
AAACCCCAGCTCTGCCTCTGCTGGTCTCCGCTCTCATTCCCACTCGGGGTTGCTGGGGCGGGCTGGGCTCCACGTCCCCCCTCCTGTGG
GTGTCTGGGGGGGGCTCTGCCGAGGCTGTGACCCCCCCTGCACGCTGCCCCCGTGGGTCTTGCACCCCTGGCAGGCTCAGGAGGGATG
TGGGATGCACCGGGACGCAGCACAAAGCAGCGGGGACCTCGAGGACAGCCCCACACCTTTAATGCACAGCCCCATAACACCCCCCCCGC
CCTGCAGCCCCCATCCCCACCGTGCCGGGGGGGTCGGGGACAGCTCCAAAATCCGCCAGGCGTTTGGATGAGCTGCTCCTCTGCTGCTG
CGGCGGCGGTGGGGGGGACGGGGGGCCCGGGTACCCATGGGTGCCATGAGCTTGGGACCCCACGGAGCACCACGAGGCGGATGAAGG
AGCCGGAGCGCAGTGGGATTTGGGCACCGCAGCAGCTTGGAGGCGAGGTCGGCCCCGTGGCTCCTTGGGGGCAGCTGGAATTGGGACG
GGGGCGCACGGGGCTCCGGGACCGGGAGCCCTCAGAAGACGAAGGAGCCCGTGGGGTCCGTGCGGACGCTGAGCGCCCGCTCCGCCT
GGGCGATGGTGTCGTCGGCGCGCCGGCTGAGCTCGCGGCACTCCTGCAGCACCTCCCCAAACTGCTTGTACGCCTCCTCGATGATGGAG
CTGCGCCGGGGCGGCGGCGGCTCCCAAAAACTCGCCTGCACCCAAGGCTGGGCGGCGCGGGGAGGCGCGGGACCGGGACCGGCACC
CGGCGAACCGTCCAGGTCGCGGCACAGCTGGAAGAGCTCGCTGCCCCGACCCGAAACCCGCTCGCCATCAATGGCCTTGAGGCCGGGC
AGCGCCTCGGCCAGCGCGGCGCGGTAGGCGGCGGAGGCGGCGCAGACGGGGTTGCTGAGCTGGCCCAGGGCGTCGCGCAGCCGCAG
GCTCTCCAAGCGCCGCAAGCCGGCCAGGCAGCGCAGCTGCTGCAGGCTGCTCACCAGGTTCCCGGCCAGGTTGAGGCTCTGGAGGTTCT
CGCAGGAACCCAGCGGCTCCAGGCTGGAGACGCGGTTGCGGGAGAGGTTGAGGACGGCCAGCTGCTTGAGGCCGGCCAGCGGGCCCA
GCTGCGAGATGGAGTTGCCGGAGAGGTCGAGCCACTCCAGGTGGGCGCAGTCGCCCAAGCAGCCCAGGTCGGCGATGCCGCGGCCCCG
CAGGCGCAGCAGGAGGATGGAGTCGAGGGCGAACTGCCCGCTGCTCGCCTTCAGCAGCTGCGCCGTGATCCGCAGCCCCGCGCCCTCC
TCGCCCTTCTCCCCGTGCGCCTCCATCCGCGCCGTGCGCCCTGCGGGGACCCCGAGGGTTGGCACCGGCACAGCCCCCCCAAGACCCC
CCTATGGGGCTCAAATCCCCCCCGTGAAGCTCAGACCCCCCCCGTGGGACCCCCTCCTGACCTCCCCGGGGCTCTCCGTGGGGTGCTCG
GGGCAGGCGGTGGGGAGACACCGGGGACCCCCCCCCACCTCTCCAAGCACCGGGACCCCCTCCCCGCGCGCTCACCAAACGGTGGCTC
CTGGTGGCCCCCTCGGCTCCGCCTCCCGTTGCCACGGTGATGGA

#### AYTHYA_RARRES2_REF (*Aythya fuligula*; 6,893 pb)

>NC_045560.1:c538922-532030 *Aythya fuligula* isolate bAytFul2 chromosome 2, bAytFul2.pri, whole genome shotgun sequence (6893 pb)
CAGCCCCGGGGTCTGGCCCGAGTTCAGCGCCTGTGTTTACAGGAAAGCCTCCCCGCGGCCCGCGCGCCGAGCGCTGCCGGGAGTTGTA
GTCCTGCAGCTGGGTGTGGAGGGGGGGGGGGGGAGAAACTGCGGCCCCGCAGCTCCGGGTTAAAACCCATTTGGGGTTTGGGGGGGGT
CCCCGAGCCGGCCCCGCAGCCCTGAGCACGTTTTGGGGTGGTTGGGGGTGGCTGTCGTGGGGGGAGCAGCCCCTGTCCGTGCCCCTGC
CAAGGGGAGGGCTGCAGGGTGGGGGGTGTGATGGCTGCAGCACCCCAGCAGGGCCCCCCCTTTTCTCTATCCCTTTTTTTTTTTCTCCTTT
CTGCCCCATTTTTCGGGCCGCCAGGGCTCGGATTCGCCCCGACTGACGCGGCCAGCACCAGATCGGGGCATTCACTCCTCGCAGCACCC
GAGGGGGCAGCGCGGTGTCCCCAAGCAGTGCCCAGGGCGGGACGGATCCCACAGAACCCAAAAGCCACCCCGGGGTGCAGGGACCCC
CCCAATGGGCAACAACGGGGCGAGGAATCGGCCCCCCCACGGGATTTGGTGTGGAAACGGCCGGCGGAGAGCTGGGGGAGCAGCTGTG
GGAGGAGGGGGTGGCACCGGGGGGTGACACCGGGGGGGTGGCACCGGGGGGGTGGCACCGGGGGTCCCCACAGCGACCTCGGGGAC
CTCTCCCCGTGTGGTTTGGGGGGGGGGGTTGATGGGCCCCCAGCCTCTTTTGGGATCATTTTTGGGGCTCTGGTTGGAGCCGCCCCTGG
CAGCTCGCCGGGACCGAGGCCTGGGACTGGGAGAGGTGTGCCCAGGGTGATGCCAGGCACCAGTATCGCGATACTGGGAGCTACTGGG
AGCTACTGGTGTCACGACACCGAGGGACTCACTGCTAGGTGCTGGTATCGCGATACTGAGTACCTGTTATTAGCCACCGGTATCGTGATAC
TGGGAGACTCATCATTAGGCACTGGTATTGTGATATTGAGGGGCTCACTGTTAGCCAGCGGTATCGCGATATTGAGCACCCAAGCGTTAGC
CATCGGTATCGTGACACCGAGGACCCACTGTGAGCCACGGGTATCGTGACACCAAGGGATCCACTGCTAGGCACTGGTATTGTGATACTG
AGCGATTCACCGTTAGCCACCGGTATCATGACACCAAGGGACCCACCGTTAGGCAGTGGTATCGCGATATTGAGCACCCATCAGCCACTG
CTATCACGATTCTGCAGGACCCAGCGTCAGGCACTGGTACGATACTGGGAGACTCTATCATGATACTGGGTGACTCTGTCGTGATGCTGGG
TGACTCACCGTTAGGCACTGGTATCGTGAAACTGAGCCCCCAGTGTTACTCAGCGTTATCACGACACTGAGCACCCATTTGCCATCGGTAT
CACGACTTTGGGGACCTGGCGTCAGGCACTGGTATGATACTGGGTGACTCTGTATCGTGATACTGGGTGACTCTATCGCGATATGAAGGAC
CCACCGTCAGCCACTGCTACCTCAACACCGCGGGATTCACCATTAGCCCCCGCTATCGCGACAGCAGCTGACTCACCGCCACCCCCAGTA
CCGTTATCGCGACATCGATCCCCCCGTTCCCCCTCTATCACCCCCCACCCCCCCCAGCCGGTACCGGGCCGCCCCCGGCCACACACGGG
GGCCGCGGGGGGGCCTCGGGGTTTCCGCTCCGGCAGCCGCAGGCCCGGGGGCTCCGGGGGCGGGCGGGGGCGGCGGCTCCGCGATA
TGGGGGGCGCGGGACCCCTCCCCCCGCCGCCCCCCCCCCCTTCCCGGGCCCCGTTCCTCGCCCCCCCCCCCCCAGGCCCCGGGGCCG
CCTCCCCGGGGGACTCACGGCCGCCGGCGTCCCGCGGCGTGCTGACGTCGCCGCGGCGTGCTGACGTCGCCGCGGCGCGGTGACGCC
GCCGCGACGATGACGTCAGCGCGGCGGCGACGCCGGCTGGATGTGGGAGGGGGAAAGGGGAGGGGGAGGGGGTAAAGCCGCGCCCG
CCGCGGGGGCTGCTGGGAGTTGTAGTTCTCGCCCGCCCGCCCGCCACAGCACTTCCGGGTCACCGCGTGACCCGCGGCGGCACCCCCC
CTGCCCTCCGAGGGGCGGGCCGGAAGTAGCGCGCGGTACCATAGAGCGCACGGCTAGAGCGGCGCTACCATCGAGTTGCCCGCTGTGT
GCTAGAGCGCCCCCTGCCGGCCCCCGCAGTCCTCCCCCGTTACCCCCCCCGGGCGGTACCGGGGGCGCCGAGCCCCTGCCCCTGCCCC
TGCCCCTGCCCGGGCGGGGGGGCGACCCCCAGTACCCCCCCGTTAACCCCCGGTACCCCCCGGTAACCCCCCCGGTACCCCCCAGTAC
CCCCTAGGTGCCCCCCAGTAACCCCCAGCACCCCCCCGTTATTCCCCGGTGCCCCCCGGTACACCCCAGTACCCCCCGTTATTCCCCCAT
TACCCCCCCATACCCCCTGGGTACCCCCCGTACCCCTTTGGTACCCCCCAGAACCCCCCCGTTATTCCCCTGTTACCCCCCAATACCCCCT
GGGTACCCCCCAGTACCCCCCCAGTACTCTCCTGTTACCCCCCATTACCCCCCCATTACCCCCCAGTACCCCCAATTATTCCCCTGTTACC
CCCCAATACCCCCTGGGTACCCCCAGTTATCCCCCGTTACCCCCCCAGTACCCCTCAGTACCCCTCGGTACCCCCATTACCCCCCAGAAC
CCCCCCGTTATTCCCCCGTTACCCCCCAATACCCCCTGGGTACCCCCCATTACCCCCCCCATTACCTCCCCAGTATCCCCCATTACCCCCC
AGTACCCTCTGGTACCCCCCATTATTCCCCTGTTACCCCCCAATACCCCCTAGGTACCCCCCGGTACCCCCCCATTAACCCCTGTTACCCC

CCCAGTACCTCCCCGTTATTCCCCCATTACCCCCCAATACCCCCTGGGTACCCCCCAGTACCTCCCCGTAACTCCCCATTACATCCCCATTA
CCCCCTGGTACCCCCTGGATACCCCCCGTTACCCCCCCATTACCCCCTGTTACCCTCCAGTACCCCCTAGGTACCCCCCATTACACCCACC
ATTACCCCCCATTACCCCCATTACCCCCCATTACCCCCCATTACCCCCCAGTACCCCCCACTACCCATTCGGCACCCCCAGTTACCCCCTG
TTACCCCCTCCCTACTCCCCCATTACCCCCGTTACCCCCTCACTACCCCCCATTCCCCCCCCATTACCCCCCCTCACCCCCCTCCCCACCC
CAAACCCTCCCCCTCCCCCCCCCCCCCCCCCCCCCACCCCCTCCCCACCCCCCCTTTCCCACCCCGTCCCCGCTGCCCTCTCCCTCCCAG
CCCCGCTCCGTGACCCCCCCAACCCCCCCCCCACCCCTCCCCATGGGTGCGCCTCCTCCCGGGGGGGCGGAGCGGGGGCCGTTTCGGG
GCCGTTTCGGGACCGGAGCAGCGGTGGTGGCGGTGGCGGTGGCGGCGATGGGGCGGCTGCTGCTGGCCCTGGCCGTGGGCTTGGTGG
CCGTGGCGGCCGCTAGCCAGCCCCCGCTGCAGCGGCGCGTGGTGCGGGAGGTGCTCGAGTACTTCCACGGCCGGGGGAACGTGCTCTT
CCTCTTCAGGGAGCAATCCCTCGAGGGGGTGCTCGAGCGGGTGAGTGCCCCGTGGCTACCGCTACCGGCACCGTGGGATGGGGAGTGG
GGGGGACGGGGACCCTGCCCGTGACCCCGCGGGGGTCGTGCTGGGGAACCGCGGGGTGTGGGTAGGGGCTGGGGGTTGGGGGTGCC
CCGCGGTGCCCCGCGGTGTCCCGGTGGGGCCGGCCGTGCCCGTTGGCACGGGGCAGGGTGCGCTGGCGGGGCTCGGCTACTCATTAA
CCACGGCACCACCGGGAGCGGACACGGGGCAGGACGCGGTGGCCCAGTCCGGCTCCGTCCCGTCCCAGTGTCCCCAGTTAGGACGCGG
AGCCCCGGTTCGGCTCCGTCCCGTTCCCCCCGGAGCTCTCCCCCCCCCCCCGGGTGCTGCCCGGTGCTCACGGGGGTTTGGGGACCCT
AGGGACGCCCCCCTTGGGGCCGCTCACCCCTCACGGGGCCTCGGGTTGATTTGGGGCTGGGTTTGCCCTCGGGGCCGTTGTCCCTGCG
CCCACGGGGACGGTGGCAGCAGGAGGGGGCAGGGGGCGGTGGGAGGGGGCAGCACCAACTTTTCGGGTCCCTCCTGGTCCTTCCTCCC
TGACCCAAGGCACCCAGGCGGATCCTGCCTCTCTCACCCCGTGGGCACCCCAAAATATCCCCCCAGCCAGCCGCCCGTGCCCCCCGTGT
CCCCCTCCCTGCCTCTTACGGGGTCGTTTCCCTCCCGCACCAGCAAGACCCTTCGGGGACGTTCATCCAGCTCCGCGTCAACCTCGTGCA
GACCAACTGCAGGAAGAGGGCGCAGAGGACGCAGAACTGCAAGGCGGTGGAGAACCGGGTGAGGTTTGCGGGTTTGTCCCCCCAAAAC
GGCCCCGCGAACCCCTTTTTGGGGCAGGCACGGGGCCGGCGGGGATCAGGGGTGAGCCGGGGGTGGGCTGGGGGCTTGGGGGGCAG
CGCCGCTGACCCCGTTGTGTCCCCAGAGGAGGCCGGCCTGCCTGGCGTGCTACAAGTTTGACAACAGCGATGTCCCCAAGGTGCTGGAC
AAGTACCACAACTGCGCGCCCAGCCACCACCTGGCCGTCAAGGTGAGCCGTGGGGGGGGGGGTTCTGGGGGGCTGCGGGGCACTCACA
GGGGTCCCGGAGGTGCCCCCCCCGGTGCCACCCCCTCGCCCTCTGCCCCGCAGGAGATAAAGCAGCGCGACGAGGCCGAGTGCAGGG
CCGTGGAGGAGGCCGGCAAGTCGACGGATGCGCTCTACCTGCCCGGCATGTTCGCCTTCTCCAGAGCCTACCAGGCCTAGGGCGGCCG
CCCCCCCGGCCACGGTGGGTACGGGGACGGCCCCCCCCCAAGGCACCCACCTCCCCCCGGGTGCCCCTGCCTGGGGTGGGGGGGCTC
GTCCCGCAGCCGGCTCTCAGCTCCCCCCCCCGTCCCCCTCTCTCTTTCCAGGCGCCGCGTCCGCCAGCCCTAAAGGATGCTGATCCGGG
GCCAGCCCGGCCCCCCGAGCTTGCTGCCCCCCAGCGCTGTGCAATGAAGGGAGGGGGCGTCCTGCAGGCGGCCCCCACCCCCCCACAC
ACCCCCCCACGCCTAGGCAGTGTCCACATGCACCAGTAAACCCCAGCTCTGCCTCTGCTGGTCTCCGCTCTCATTCCCACTCAGGGTTGCT
GGGGCGCACTGGGCTCCACATCCCCACTCCTGTGGGTGCCCGGGGGGGCTCTGCCGAAGCTGTCCCCCCCCCCCGCACGCTGCCCCCA
GCCCGGGGCACGCTCTGCTCCATGGGTCTTGCACCCTGGCATGCTCAGGAGGGATGTGGGATGCACCGGGACGCAGCACAAAGCAGCA
GGGACCTCGAGGACAGCCCCACACCTTTACTGCACAGCCCCGTGACACCCCTCCAGCCCCACCCGCAGCCCCCCACCCTGCAGCCCCCA
TCCCCACCTCGCAGCACGGCTCCTCCACCGTGCCGGGGGGGTCGGGGACAGCTCCAAAATCTGCCAGACGTGGAGGTGAGCAGCTCCTC
TGCTGCGGTGGGAGGGACGGGGAGCCCGGGTACCCATGGGTGCCGTGAGCTCGGGACCCTCCGGGATCTGCCCCAGGGTCTGAGGGC
ACGGAGCACAACGAGGCGGATGAAGGAACCAGAGCGGAGTGGGGCTCGGGCACCGCAGCAGCCCGGAGGCGAGGTCGGCCCCGTGGC
TCCTCGGGGGCGGCTGGAATTGGGCCGGGGGCGCGCGGGGCTCCGGGACCAGGAGCACTCAGAAGACGAAGGAGCCGGGGTCCGCGC
GGACGCTCAGCGCCCGCTCCGCCTGGGCGATGGTGTCGTCGGCGCGCCGGCTGAGCTCGCGGCACTCCTGCAGCGCCTCCCCGAACTG

CTTGTAGGCCTCCTCGATGATGGAGCTGCGCCGGGGCGGCGGCGGCTCCCAAAAACTCGCCTGCACCCAGGGCTGGGCGGCGCGGGGC
GGCGCGGGGCCGGGGCCGGCACCCGGCGAACCGTCGAGGTCGCGGCAGAGCTGGAAGAGCTCGCTGCCCCGGCCCGACACCCGCTCG
CCGTCGATGGCCTTGAGGCCGGGCAGCGCCTCGGCCAGCGCGGCGCGGTAGGCGGCGGCGGCGGCGCAGACGGGGTTGCTGAGCTGG
CCCAGGGGGTCGCGCAGCCGCAGGCTCTCCAGGCGCCGCAGGCCGGCCAGGCAGCGCAGCTGCTGCAGGCTGCTGACCAGGTTGCCC
GCCAGGTTGAGGCTCTGGAGGCTCTCGCAGGAGCCCAGCGGCTCCAGGCTGGAGACGCGGTTGCGGGAGAGGTTGAGGACGGCCAGCT
GCTTGAGGCCGGCCAGCGGGCCCAGCTGCGAGATGGCGTTGCCGGAGAGGTCCAGCCACTCCAGGTGGGCGCAGTCGCCCAGGCAGC
CCAGGTCGGCGATGCCGCGGCCCCGCAGCCGCAGCAGCAGGATGGAGTCCAGGGCGAACTGCCCGCTGCTGGCCTTCAGCAGCTGCGC
CGTGATCCGCAGCCCCGCGCCCTCCTCGCCCTTCTCCCCGTGCGCCTCCATCCGCGCCCTGCGCCCTGCGGGGACCCCGAGGGTTGGC
ACCGGCACAGCGCCCCCCAAAAGACCCCCCTATGGGGCTCGGATCCCCCCCGTGAGGCTCAGACGCCCCCCGTGGGACCCCCTCCTGC
CCTCCCCGGGGCTCCCCGTGGGGTGCTCGGGGCGGGCGGTGGGGAGACACCGGGGTCCCCCCCCCACCTCTCC

### Supplementary Material S2: Sequence of the gene *RARRES2* in *Anas platyrhynchos* and in *Cairina moschata* using *de novo* read assembling with Sanger technology

#### PekinSangerDeNovo (*Anas platyrhynchos;* 4,757 pb)

GTTACCCCCCCGTTAACCCCCGGTACCCCCCGGTACCCCCCAGAACCCCCCCGTTATTCCCCCATTACCCCCCAATACCCCCTGGGTACC
CCCCAGTACCCCCCCACTACTCCCCATTACCCCCTCATTGCCCCCCAGTACCCCCCAGTACCCCCCAGTACTCCCCTTTACCCCCCATTAC
CCCCTCATTGCCCCCCAGGACCCCCCATTATTCCCCCATTACCCCCCAATAACTCCTGGGTGCCCCCGGGTACCCCCCCGTTATCCCCCT
GTACCCCCCCGGTACCCCTCGGGACCCCCATTCCCCCCTCAAAACCCCCCCGTTATTCCCCCGTTATCCCCCAACACCCCCTGGGTACCC
CCCCATTACCCCCCAGTACTCCCCCATTACCCCCTGTTACCCCCCCAGAACCCCCCCGTTATTCCCCCATTATCCCCCAACACCCCCTGGG
TACCCCCTGTGACCCCCCAGTACCTCCCCGTAACTCCCCATTACCCCCCCATTACCCCCTGGTACCCCTTGGCCCCTGTTTCCCCTCACTA
CCCCCCTGCTACCCCCCCATTACCCCCCATTACTCCCCGTTACTCCCCAGTACCCCCCCACTACCCATTCGTTACCCCCCACTACCCCCCT
GTTACCCCCCATTACCCCCCAGTACCCCCCATTACCCCCCATTACCCCCCACTACCCATTTGGTACCCCCGTTACCCCCTCACTACCCCCC
CATTATCCCCATTACCCCCCCTCACTCCCCACCCCCCCCCTCCACCCCCCCCTCCCCACCCTCCCTTTCCCCCACCCCGTGCCCGCTGCC
CTCCCGCTCCCAACCCCCCCCCATAACCCCCCCGTAACCCCCCCCCATGGGTGCGCCTCCTCCCGGGGGGGCGGAGCGGGGCCGTTCG
GGGCCGTTTGGGACCGGAGAAGAAGCAGCGGCAGCGGTGGTGGCGGTGGCGGTGGTGGCGGTGGCGGCGATGGGGCGGCTGCTGCTG
GCCCTCGCCGTGGGCTTGGTGGCCGTGGTGGCCGGTAGCCAGCCCCCCCTGCAGCGGCGCGTGGTGCGGGAGGTGCTCGAGTACTTCC
ACGGCCGGGGCTCCGTGCACTTCCTTTTCAGGGAGCAATCCCTTGAGGGGGTGCAAGAGCGGGTGAGTGCCCCGTGGGTACCGTTACCG
GCACCGGGGGGGGGGGACCCTACCCGTGACCCCGTGACCCCTGCGGGGGTCGTGGTGGGGAACGCCGGGGGTTTGGGGGTGTCCCGG
TGGTGCTGGCCGTGCCCGTTGGCACGGGGCAGGGTGCGCCGGCGGGGTTCGGCTACTCATTAACCACGGCACCACCGGGAGTGGACTC
GGGGACGCCGGGTCCCGGTGTCCCCGGGCAGGACGCGGTGTCCCAGTTCAGCTCCGTCCTGTCCCAGTGTCCCCAGTTAGGACACGGA
GTCCCGGTTCAGCTCCGTCCCAACCCAGTGTCCCCAGGCAGGGGTGTACCGGTTCGGCTCTATCCCATCCCAGTGTTCCCAGTTAGGACG
CGGAGTCCCGGTTCAGCTCCGTCCCAGTGTTCCCAGTTAGGACGCGGAGCCCCGGTTCAGCTCCGTCCCAGTGTTCCCAGTTAGGACGC
GGAGCCCCGGTTCGGCTCCGTCCCATCCCGGTGTCCCCAGTTAGGACGCGGAGCCCCAGTTCGGCTCCGTCCCAACCCAGTGTCCCCAG
GCAGGGGTGTACCGGTTCGGCTCTATCCCATCCCAGTGTTCCCAGTTAGGACGCGGAGCCCCAGTTCAGCTCCGTCCCAGTGTTCCCAGT
TAGGACGTGGAGCCCCGGTTTGGCTCCGTCCCGTCCCAGTGTCCCCAGTTAGGACGTGGAGCCCCGGTTCGGCTCCGTCCCAGCCCGGT
GTCCCCAGGCAGGGGTGTCCCAGTTCGGCCCCGTCCCATCCCAGTGTCCCCAGTTAGGACACAGAGCCCTGGTTCGGCTCCGTCCCATT
CCCTCAGAGCTCCCCCCAGGCGCTGCCGGTGCTCACGGGGGGTTTGGGGTTGTAGGGACGCCCCCCTCGGAGCCGCTCACCCCTCACG
GGGCCTCGGGTTGATTTGGGGCTGGGTTCGCCCTCGGGGCCGTTGTCCCTGCGCCCATGGGGACGGTGGCAGCAGGAGGGGGCAGGG
GGCAGCACAAATTTTCGGGTCCCTCCTGCTCCTTCCTCGCTACACCCAGGCGGATCCTGCCTCTCCTCACCCCGTGGGCACCCCAAAATAT
CCCCCCGTGCCCCCCGCGTCCCCCCCTCCCCGCCTCTTATGGGGTCGTTTCCCTCCCCGCACCAGCAAGACCCCTCGGGGACGTTCGTC
CAGCTCCGCGTCAACCTGGTGCAGACCAACTGCAGGAAGAGGGCGCAGAGGACGCACAACTGCAAGGCGGTGGAGAACCGGGTGAGATT
TATGGGTTTGGCCCCAAAAACGACCCCGTGAACCCCCCCCCCTTTTTTGGGTGGGTTTGGGTGGGGGGGGGGGGGCAGCGCCGCTGACC
CCGTTGTGTCCCCAGAGGCGGCCGGCCTGCCTGGCGTGCTACAAGTTTGACACCAGCGATGTCCCCAAAGTGCTGGACAAGTACCACAAC
TGCGCGCCCAGCCACCACCTGGCCGTCAAGGTGAGCTATGGGGGGGGGCTCTTGGGGGGGCTGCGGGGCACTCATGGGGGTCCCGGA

GGGTGCCCCGGTGCCACCCCCCTCGCCCTCTGCCCCGCAGGAAATAAAGCASCGCGACGAGGCCGAGTGTAGGGCCGTGGAGGAGGCC
GGCAAGGCGCTGGATGCCCTCTACCTGCCCGGCATGTTCGCCTTCTCCAGAGCTTATCAGGCCTAGGGCGGCTGCCCCAAAACCACGGT
GGGTACGGGGACGGCCCCCCCGGCCCCCCCGGGCACCCACCTCCCTCCCCTGGGTGCCCCTAAACGGGGAGGTGCGGGTAGGGGGGG
STCGTCCCGCAGCCAGCTTTCAACTCCCCCCCTGTCCCCCTCTTTTTCCAGGCCASCCCTAAAGGATGCTGATCCGGGGCCAGCCCGGCC
CCCCGAGCTTGCTGCCGCCCCCCCAGCGCTGTGCAATGAAGGGAGGGGGCGTCCTGCAGGCGGCCCCCCCCCCACCCCCCAAACCCCC
ACGCCTAGGCAGTGTCCGCATGCACCAGTAAACCCCAGCTCTGCCTCTGCTGGTCTCCGCTCTCATTCCCACTCGGGGTTGCTGGGGCGG
ACTGGGCTCCACGTCCCCTTTCCTGTGGGTGCCCGGGGGGGGGCTCTGCCAAGGCTGTGACCCCCCCTGCATGCTGCCCCCGTGGGTCT
TGCACCCCTGGCAGGCTCAGGAGGGATTTGGGATGCACCGGGACGCAGCACAAAGCAGCGGGGGACCTCGAGAACAGCCCCCACACCTT
TACTGCACAGCCCCATAACACCCCCCCCGCCCTGCAGCCCCCATCCCCACCGTGCCGGGGGGGTCGGGGACAGCTCCAAAATCCGCCAG
ACGTTTGGATGAGCTGCTCCTCTGCTGCTGCGGCGGCGGTGGGGGGGACGGGGAGCCCGGGTACCCATGGGTGCCATGAGCTTGGGAC
CCCACGGAGCACAACGAGGTGGATAAAGGAGCCGGAGCGCAGTGGGATTCGGGCACCGCAGCAGCTTGGAGGCGAGGTCGGCCCCGTG
GCTCCTTGGGGGTGGCTGGAATTGGGATGGGGGCGCACGGGGCTCCGGGACCAGGAGCCTTCAGAAGACGAAGGAGCCCGTGGGGTCC
GTGCGGACGCTGAGCGCCCGCTCCGCCTGGGCGATGGTGTCGTCGGCGCGCCGGCTGAGCTCGCGGCACTCCTGCAGCACCTCCCCAA
ACTGCTTGTACGCCTCCTCGATGATGGAGCTGCGCCGGGGCGGCGGCGGCTCCCAAAAACTCGCCTGCACCCAAGGCTGGGCGGCGCG
GGGAGGCGCGGGACCGGGACCGGCACCCGGCGAACCGTCCAGGTCGCGGCACAGCTGGAAGAGCTCGCTGCCCCGACCCGAAACCCG
CTCGCCGTCGATGGCCTTGAGGCCGGGCAGCGCCTCGGCCAGCGCGGCGCGGTAGGCGGCGGAGGCGGCGCAAACGGGGTTGCTGAG
CTGGCCCAGGGCGTCGCGCAGCCGCAGGCTTTCCAAGCGCCGCAAGCCGGCCAGGCAGCGCAGCTGCTGCAGGCTGCTCACCAGGTTC
CCGGCCAGGTTGAGGCTCTGGAGGTTCTCGCAGGAACCCAGCGGCTCCAGGCTGGAGACGCGGTTGCGGGAGAGGTTGAGGACGGCCA
GCTGCTTGAGGCCGGCCAGCGGGCCCAGCTGCGAGATGGAGTTGCCGGAGAGGTCGAGCCACTCCAGGTGGGCGCAGTCGCCCAAGCA
GCCCAGGTCGGCGATGCCGCGGCCCCGCAGGCGCAGCAGGAGGATGGAGTCGAGGGCGAACTGCCCGCTGCTGGCCTTCAGCAGCTG
CGCCGTGATCCGCAGCCCCGCGCCCTCCTCGCCCTTCTCCCCGTGCGCCTCCATCCGCGCCGTGCGCCCTGCGGGGACCCCGAGGGTT
GGCACCGGCACAGCCCCCCCAAGACCCCCCTATGGGGCTCAAATCCCCCCCGTGAAGCTCAGACCCCCCCCGTGGGACCCCCTCCTGAC
CCCCCCGGGGCTCTCCGTGGGGTGCTCGGGGCAGGCGGTGGGGAGACACCGGGGACCCCCCCCCACCTCTCCAAGCACCGGGACCCC
CTCCCCGCGCGCTCACCAAACGTTGGCTCCTGGTGGCCCCCTCGGCTCCGCCT

**MuscovySangerDeNovo (*Cairina moschata;* 3,328pb)**

CCCCCCAGCCCCCCCCCCCCCGGGGGCGCCTCCTCCCGGGGGGGCGGAGCGGGGCCGTCCGGCACCGGAGCAGCGGCGGTGGCGGT
GGCGGCGATGCGGCTGCTGCTGCTGGCCCTCGCCGTGGGCTTGGTGGCCGTGGCGGCCGGTAGCCAGCCCCCGCTGCAGCGGCGCGT
GGTGCGGGACGTGCTGGAGTACTTCCACGGCCGGGGCAGCGTGCTCTTCCTCTTCAAGGAGCACTCCCTCGAGGGGGCCGTCGAGCGG
GTGAGTGCCCCGTGGGTGCCGCCACCGGCACCGGGAGGGGGACCCCTGCCCGTGACCCCCGTGACCCCGCGGGGTTCGTGCGGGGAA
CCGTGGGGAACCGCGGGCACGGAGGCGGCTGGGGGTTGGGGGTGCCCCGCGGTGCCCCGGTGGTGCTGGCCGTGCCCGTTGGCATGG
GGCAGGGTGCGCTGGCGGGGCTCGGCTACTCATTAACCACAGCACCACCGGGAGTGGACACCGGGGCCGCTGTCCCCGGGCAGGACGC
GGTGTCCCGGTTCGGCTCCGTCCCGTCCCAGTGTCCCCAGTTAGGACGCGGAGCCCCGGTTCGGCTCCGTCCCGTTCCCCCGGAGCTCC
CCCCGGGCGCTGCCGGTGCTCACGGGGGTTTGGGGGCTGTAGGGACGCCCCCCTTGGAGCCGCTCGCCCCTCACGGGGCCTCGGGTTG
ATTTGGGGCTGGGTTTGCGCTCGGGGCCGTTGTCCCTGCACCCACGGGGACGGGGGCAGCAGGAGGGGCAGGGGGCGGTGGGACGGG
GCAGCACAAACTTTTCGCGTCCCTCCTGATCCTTCCTCGCTGCACCCGGGCGCATCCTGCCTCTCCTCACCCCGTGGGCACCCCAAAATAT
CCCCCCAGCCAGCCGCCCGTGCCCCCCGGTCCCCCCTCCCCGCTCCTCACGGGGCCGTTTCCCTCCCGCACCAGCAAGACCCGTCGGG
GACGTTCGTCCAGCTCCGCATCAACCTCGTGCAGACCAACTGCAGGAAGAGGGCGCAGAGGACGCAGAACTGCAAGGCGCTGGAGAACC
GGGTGAGGCGGGGGCCGTGCCCCCACAAACGGCCCCGTCAGCCCCTCTTCGGGGCCGGCTCGGGGCCAGGGGTGGGCTGGGGGCCG
GGGGGCAGCGCCGCTGACCCCGTTGCGTCCCCAGAGGAGGCCGGCCTGCCTGGCGTGCTACAAGTTCGACAACAGCGATGTCCCCAAG
GTGCTGGACAAGTACCACAACTGCGGGCCCAGCCACCACCTGGCCGTCAAGGTGAGCCGTCCCTCGGGGGGTGGGGGGGGCACTCGCA
GGCGTCCCGGGGGGGCCGCGGTGCCAACCCCTCGCCCTCTGCCCCGCAGGAGATAAAGCAGCGCGACGAGGCCGAGTGCAGGGCCGT
GGAGGAGGCCGGCAAGTCGATGGATGCCCTGTACCTGCCCGGCATGTTCGCCTTCTCCAGAGCTTATCAGGCCTAGGGCGGCCGCCCCC
CGCCCACGGTGGGTACGGGGACGGTCCCTGGGCACCTCCCTCCCCCGGGTGCCCGTGGTGGTGCGGGCGGGGGGCTCGCCCCTGCCA
GCTCTCAGCTCCCCCCCGTCCCCCTCTCTCTCCAGCCCAGCCGTCGCCGCGTCCGCCAGCCCTGAAGGATGCTGATCCGGGGCCAGCCC
GGCCCCCCGAGCTTGCTGCCCCCCAGCGCTGCGCAATGAAGGGAGGGGGCGTCCTGCAGGTGCCCCCCCCCACGCCCCCCCCACGCCT
AGGCAGTGTCCGCATGCACCAGTAAACCCCAGCTCTGCCTCTGCTGGTCTCCGCTCTCATTCCCACTCGGGGTTGCTGGGGTGGACTCTG
CTCCATGTCCCCCCTCCTATGGGTGCCTGGGGGGGCTCTGCCGAGGCTGTCACCCCCCCCTGCACGCTGCCCCCAGCCCGGGGCACGC
TCTGCTCCGTGGGTCTGGCACCCTGGCAGGCTCAGGAGGGATGTGGGATGCACCGGGACGCAGCACAAAGCAGCGGGGACCTCGAGGA
GAGCAGCACGCCTTTACTGCACAGCCCCCACCGCCCCGTGACACCCCTCCAGCCCTGCCCGCAGCCCCCCGCCCTGCAGCCCCCGTCCC
CACCGTGCCGGGGGGGTCGGGGACAACTCCAAAATCCGCCAGGCATGGAGGTGAGCTGCTCCTCCGCTGCTGCGGCGGCGGCGGGAG
GGACGGGGAGCCCGGGTACCCGTGGGTGCCGTGAGCTCGGGACCCTCGGGGGGTCCCCAGGGCACGGAGCACAACGAGGCGGGTGAA
GTGGGGCTCAGGCACCGCAGCAGCCCGGAGGCGAGGTCGGCCCCGTGGCTCCTCGGGGGCATTCTGAAATTGGGACGGGGGCGCGCG
GGGCTCCGGGACCACTCAGAAGACGAAGGAGCTGGGGTCGGTGCGGACGCTCAGCGCCCGCTCCGCCTGGGCGATGGTGTCGTCGGCG
CGCCGGCTGAGCTCGCGGCACTCCTGCAGCGCCTCCCCGAACTGCTTGTAGGCCTCCTCGATGATGGAGCTGCGCCGGGGCGGCGGCG
GCTCCCAGAAACTCGCCTGCACCCAGGGCTGGGCGGCGCGGGGCGGCGCGGGGCCGCCGGCACCCGGCGAGCCGTCGAGGTCGCGG
CAGAGCTGGAAGAGCTCGCTGCCCCGGCCCGACACCCGCTCACCGTCGATGGCCTTGAGGCCGGGCAGCGCCTCGGCCAGCGCGGCGC
GGTAGGCGGCGGCGGCGGCGCAGACGGGGTTGCTGAGCTGGCCCAGGGCGTCGCGCAGCCGCAGGCTCTCCAGGCGCCGCAGGCCG
GCCAGGCAGCGCAGCTGCTGCAGGCTGCTGACCAGGTTGCCCGCCAGGTTGAGGCTCTGGAGGCTCTCGCAGGAGCCCAGCGGCTCCA

GGCTGGAGACGCGGTTGCGGGAGAGGTTGAGCACGGCCAGCTGCTTGAGGCCGGCCAGCGGGCCCAGCTGCGAGATGGCGTTGCCGG
AGAGGTCCAGCCACTCCAGGTGGGCGCAGTCGCCCAGGCAGCCCAGGTCGGCGATGCCGCGGCCCCGCAGCCGCAGCAGCAGGATGG
AGTCGAGGGCGAACTGCCCGCTGCTGGCCTTCAGCAGCTGCGCCGTGATCCGCAGCCCCGCGCCCTCCTCGCCCTTCTCCCCGTGCGCC
TCCATCCGCGCCCTGCGGGGACCCCGAGGGTGGGCGCCGGCACAACCCCCCCGGGACCCTCCCCGGGACCCCCCTGTGGGGCTCAGAT
CCCCCCCACGAGGCTCAGCCCCCCCCCGTGGGACCCCCTCCTGCCCCCCCTGGGGCTCCCCAAGGGGTGCTCGGGGCAGG

### Supplementary Material S3: Sequence of RARRES2 gene in Anas platyrhynchos and in Cairina moschata using Nanopore technology

#### NanoSangerMet4832 (*Anas platyrhynchos*; 4,049 bp)

GNNACCCCCCCGTTAACCCCCGGTACCCCCCAGTACCCCCCAGAACCCCCCCGTTATTCCCCATTACCCCCCAATACCCCCTGGGTACCC
CCCAGTACCCCCCCACTACTCCCCATTACCCCCTCATTGCCCCCCAGTACCCCCAGTACCCCCCAGTACTCCCCTTTACCCCCATTACCCC
CTCATTGCCCCCCAGTACCCCCCATTATTCCCCATTACCCCCCAATAACTCCTGGGTGCCCCCGGGTACCCCCCCGTTATCCCCCTGTACC
CCCCCGGTACCCCTTGGTACCCCCATTCCCCCCTCAGACCCCCCGTTATTCCCCCGTTATCCCCCAACACCCCCTGGGTACCCCCCATTAC
CCCCCAGTACTCCCCATTACCCCCTGTTACCCCCCAGAACCCCCCCGTTATTCCCCATTATCCCCCAACACCCCCTGGGTACCCCCTGTTA
CCCCCCAGTACCTCCCCGTAACTCCCCATTACCCCCCCATTACCCCCTGGTACCCCTTCCCCTGTTTCCCCTCACTACCCCCCTGCTACCC
CCCCATTACCCCCCATTACTCCCCGTTACTCCCCAGTACCCCCCCACTACCCATTCGTTACCCCCCACTACCCCCCTGTTACCCCCCATTAC
CCCCCAGTACCCCCCATTACCCCCCATTACCCCCCACTACCCATTTGGTACCCCCGTTACCCCCTCACTACCCCCCCATTACCCCCATTAC
CCCCCCTCACTCCCCCCCGCACCCCCCCTCCACCTCTCCACCCCCCCCCACCCTCCCTTTCCCCCACCCCGTGCCCGCTGCCCTCCCGCT
CCCAACCCCCCCCCATAACCCCCCCGTAACCCCCCCCCATGGGTGCGCCTCCTCCCGGGGGGCGGAGCGGGGCCGTTCGGGGCCGTTT
GGGACCGGAGAAGAAGCAGCGGCAGCGGTGGTGGCGGTGGCGGTGGTGGCGGCGATGGGGCGGCTGCTGCTGGCCCTCGCCGTGGG
CTTGGTGGCCGTGGTGGCCGGTAGCCAGCCCCCCCTGCAGCGGCGCGTGGTGCGGGAGGTGCTCGAGTACTTCCACGGCCGGGGCTCC
GTGCACTTCCTCTTCAGGGAGCAATCCCTCGAGGGGGTGCAAGAGCGGGTGAGTGCCCCGCGGGTACCGTTACCGGCACCGGGGGGGG
GGGACCCTACCCGTGACCCGTGACCCCTGCGGGGGTCGTGGTGGGGAGCGCCGGGGGTTTGGGGGTGTCCCGGTGGTGCTGGCCGTG
CCCGTTGGCACGGGGCAGGGTGCGCCGGCGGGGTTCGGCTACTCATTAACCACGGCACCACCGGGAGTGGACTCGGGGACGCCGGGTC
CCGGTGTCCCCGGGCAGGACGCGGTGTCCCAGTTCAGCTCCGTCCTGTCCAGTGTCCCAGTTAGGACACGGAGTCCCGGTTCAGCTCCG
TCCCAACCCAGTGTCCCCAGGCAGGGGTGTACCGGTTCGGCTCTATCCCATCCCAGTGTTCCCAGTTAGGACGCGGAGTCCCGGTTCAGC
TCCGTCCCAGTGTTCCCAGTTAGGACGCGGAGCCCCGGTTCAGCTCCGTCCAGTGTTCCCAGTTAGGACGCGGAGCCCCGGTTCGGCTC
CGTCCCATCCCGGTGTCCCCAGTTAGGACGCGGAGCCCCAGTTCGGCTCCGTCCCAACCCAGTGTCCCCAGGCAGGGGTGTACCGGTTC
GGCTCTATCCCATCCCAGTGTTCCCAGTTAGGACGCGGAGCCCCAGTTCAGCTCCGTCCAGTGTTCCCAGTTAGGACGTGGAGCCCCGGT
TTGGCTCCGTCCCGTCCCAGTGTCCCCAGTTAGGACGTGGAGCCCCGGTTCGGCTCCGTCCAGCCCGGTGTCCCCAGGCAGGGGTGTCC
CAGTTCGGCCCCGTCCATCCCAGTGTCCCCAGTTAGGACACAGAGCCCTGGTTCGGCTCCGTCCCATTCCCCCGGAGCTCCCCCCGGGC
GCTGCCGGTGCTCACGGGGGTTTGGGGCCGTAGGGACGCCCCCCTTGGAGCCGCTCGCCCCTCACGGGGCCTCGGGTTGATTTGGGGC
TGGGTTTGCGCTCGGGGCCGTTGTCCCTGCGCCCACGGGGACGGGGCAGCAGGAGGGGGCAGGGGGCAGCACAACTTTTCGGGTCCCT
CCTGCTCCTTCCTCGCTACACCCAGGCGGATCCTGCCTCTCCTCACCCCGTGGGCACCCCAAAATATCCCCCCGTGCCCCCCGCGTCCCC
CCTCCCCGCCTCTTATGGGGTCGTTTCCCTCCCGCACCAGCAAGACCCCTCGGGGACGTTCGTCCAGCTCCGCGTCAACCTGGTGCAGAC
CAACTGCAGGAAGAGGGCGCAGAGGACGCACAACTGCAAGGCGGTGGAGAACCGGGTGAGATTTATGGGTTTGGCCCCAAAAACGACCC
CGTGAACCCCCCCCCCTTTTTGGGTGGGCTTGGGGGGGGGGGGGGGGCAGCGCCGCTGACCCGTTGTGTCCCCAGAGGCGGCCGGCC

TGCCTGGCGTGCTACAAGTTTGACACCAGCGATGTCCCCAAAGTGCTGGACAAGTCCCACAACTGCGCGCCCAGCCACCACCTGGCCGTC
AAGGTGAGCTATGGGGGGGGGCTCCTGGGGGGGCTGCGGGGCGCTCATGGGGGTCCCGGAGGTGCCCCGGTGCCACCCCCCTCGCCC
TCTGCCCCGCAGGAGATAAAGCAGCGCGACGAGGCCGAGTGTAGGGCCGTGGAGGAGGCCGGCAAGGCGCTGGATGCCCTCTACCTGC
CCGGCATGTTCGCCTTCTCCAGAGCTTATCAGGCCTAGGGCGGCTGCCCCAAAACCACGGTGGGTACGGGGACGGCCCCCCGGCCCCCC
CGGGCACCCACCTCCCTCCCCCGGGTGCCCCTAAACGGGGAGGTGCGGGCGGGGGCTCGTCCCGCAGCCAGCTTTCAGCTCCCCCCTG
TCCCCCTCTTTTCCAGGCCAGCCCTAAAGGATGCTGATCCGGGGCCAGCCCGGCCCCCCGAGCTTGCTGCCGCCCCCCCAGCGCTGTGC
AATGAAGGGAGGGGGCGTCCTGCAGGCGGCCCCCCCCCACCCCCCAAAACCCACGCCTAGGCAGTGTCCGCATGCACCAGTAAACCCCA
GCTCTGCCTCTGCTGGTCTCCGCTCTCATTCCCACTCGGGGTTGCTGGGGAGGACTGGGCTCCACGTCCCCTCTCCTGTGGGTGCCCGG
GGGGGCTCTGCCGAGGCTGTGACCCCCCCTGCACGCTGCCCCCGTGGGTCTGGCACCCTGGCAGGCTCAGGAGGGATGTGGGATGCAC
CGGGACGCAGCACAAAGCAGCGGGGACCTCGAGGACAGCCCCACACCTTTAATGCACAGCCCCATAACACCCCCCCGCCCTGCAGCCCC
CATCCCCACCGTGCCGGGGGGGTCGGGGACAGCTCCAAAATCCGCCAGACGTTTGGATGAGCTGCTCCTCTGCTGCTGCGGCGGCGGTG
GGGGGGACGGGGAGCCCGGGTACCCATGGGTGCCATGAGCTTGGGACCCCACGGAGCACAACGAGGTGGATAAAGGAGCCGGAGCGC
AGTGGGATTCGGGCACCGCAGCAGCCCGGAGGCGAGGTCGGCCCCGTGGCTCCTCGGGGGTGGCTGGAATTGGGATGGGGGCGCTCG
GGGCTCCGGGACCAGGAGCCTTCAGAAGACGAAGGAGCCCGTGGGGTCCGTGCGGACGCTGAGCGCCCGCTCCGCCTGGGCGATGGT
GTCGTCGGCGCGCCGGCTGAGCTCGCGGCACTCCTGCAGCACCTCCCCAAACTGCTTGTACGCCTCCTCGATGATGGAGCTGCGCCGGG
GCGGCGGCGGCTCCCAAAAACTCGCCTGCACCCAAGGCTGGGCGGCGCGGGGAGGCGCGGGACCGGGACCGGCACCCGGCGAACCGT
CCAGGTCGCGGCACAGCTGGAAGAGCTCGCTGCCCCGACCCGAAACCCGCTCGCCGTCGATGGCCTTGAGGCCGGGCAGCGCCTCGGC
CAGCGCGGCGCGGTAGGCGGCGGAGGCGGCGCAGACGGGGTTGCTGAGC

**NanoSangerMet7301 (*Cairina moschata,* 2,665 bp)**

GGCGGGGCCGGGCCGGGCGGTACAGGGGGCGCCGGGCGGGGGGGCCACGCCCCCGTTAACCCCCGATACCCCCCGGTAACCCCCCC
GGTACCCCCCCAGTACCCCCCATTACTCCCCAGTACCCCCCAGTATCCCCCGTTATTCCCCTGTTACCCCCCAATACCCCCTGGGTACCCC
CCGTTATCCGCCGGTACCCCCTGGGTACCCCCCGGTACCCCTTGGTACCCCCGTTCCCCCCCCAGAACCCCCCGTTATTCCCCCGTTACC
CCCCAATACCCCCTGGGTACCCCCCGGTACCCCCAGTACCTCCCCATAACTCCCCGTTACGCCCCCATTACCCCCTGGTACCCCTTGGATA
CCCCCTGGTACCCCCCCATCCCCCCCATTACCCCCACTACCTATTCGGTACCCCCCGTTACCCCCCCGTTACCCCCTCTCTACCCCCCCAT
TACCCCCATTACCCCCTCACTACCCCCCCAATTACCCCCCGTTACCCCCCCTCGCCCCACGCCCCACCCCAAACCCTCTCCCTTCCCCCCC
TCCCCTCCCCATCCCCTCCCCGTTTCCCCGTGCCCGTCCCGTGCCCGCTGCCCTCTCGCTCCCAGCCCCCGCCGTGACCCCCCCCCCCC
CCCCCCCGGGGGCGCCTCCTCCCGGGGGGGCGGAGCGGGGCCGTCCGGCACCGGAGCAGCGGCGGTGGCGGTGGCGGCGATGCGGC
TGCTGCTGCTGGCCCTCGCCGTGGGCTTGGTGGCCGTGGCGGCCGGTAGCCAGCCCCCGCTGCAGCGGCGCGTGGTGCGGGACGTGC
TGGAGTACTTCCACGGCCGGGGCAGCGTGCTCTTCCTCTTCAAGGAGCACTCCCTCGAGGGGGCCGTCGAGCGGGTGAGTGCCCCGTGG
GTGCCGCCACCGGCACCGGGAGGGGGACCCCTGCCCGTGACCCCCGTGACCCCGCGGGGTTCGTGCGGGGAACCGTGGGGAACCGCG
GGCACGGAGGCGGCTGGGGGTTGGGGGTGCCCCGCGGTGCCCCGGTGGTGCTGGCCGTGCCCGTTGGCATGGGGCAGGGTGCGCTGG
CGGGGCTCGGCTACTCATTAACCACAGCACCACCGGGAGTGGACACCGGGGCCGCTGTCCCCGGGCAGGACGCGGTGTCCCGGTTCGG
CTCCGTCCCGTCCCAGTGTCCCCAGTTAGGACGCGGAGCCCCGGTTCGGCTCCGTCCCGTTCCCCCGGAGCTCCCCCCGGGCGCTGCC
GGTGCTCACGGGGGTTTGGGGGCCGTAGGGACGCCCCCCTTGGAGCCGCTCGCCCCTCACGGGGCCTCGGGTTGATTTGGGGCTGGGT
TTGCGCTCGGGGCCGTTGTCCCTGCGCCCACGGGGACGGGGGCAGCAGGAGGGGCAGGGGGCGGTGGGACGGGGCAGCACAAACTTT
TCGCGTCCCTCCTGATCCTTCCTCGCTGCACCCGGGCGCATCCTGCCTCTCCTCACCCCGTGGGCACCCCAAAATATCCCCCCAGCCAGC
CGCCCGTGCCCCCCGGTCCCCCCTCCCCGCTCCTCACGGGGCCGTTTCCCTCCCGCACCAGCAAGACCCGTCGGGGACGTTCGTCCAGC
TCCGCATCAACCTCGTGCAGACCAACTGCAGGAAGAGGGCGCAGAGGACGCAGAACTGCAAGGCGCTGGAGAACCGGGTGAGGCGGGG
GCCGTGCCCCCACAAACGGCCCCGTCAGCCCCTCTTCGGGGCCGGCTCGGGGCCAGGGGTGGGCTGGGGGCCGGGGGGCAGCGCCG
CTGACCCCGTTGCGTCCCCAGAGGAGGCCGGCCTGCCTGGCGTGCTACAAGTTCGACAACAGCGATGTCCCCAAGGTGCTGGACAAGTA
CCACAACTGCGGGCCCAGCCACCACCTGGCCGTCAAGGTGAGCCGTCCCTCGGGGGGTGGGGGGGGCACTCGCAGGCGTCCCGGGGG
GGCCGCGGTGCCAACCCCTCGCCCTCTGCCCCGCAGGAGATAAAGCAGCGCGACGAGGCCGAGTGCAGGGCCGTGGAGGAGGCCGGC
AAGTCGATGGATGCCCTGTACCTGCCCGGCATGTTCGCCTTCTCCAGAGCTTATCAGGCCTAGGGCGGCCGCCCCCCGCCCACGGTGGG
TACGGGGACGGTCCCCGGGCACCCCCCTCCCCCGGGTGCCCGTGGTGGTGCGGGCGGGGGGCTCGCCCCTGCCAGCTCTCAGCTCCC
CCCCGTCCCCCTCTCTCTCCAGCCCAGCCGTCGCCGCGTCCGCCAGCCCTGAAGGATGCTGATCCGGGGCCAGCCCGGCCCCCCGAGC
TTGCTGCCCCCCAGCGCTGCGCAATGAAGGGAGGGGGCGTCCTGCAGGTGCCCCCCCCCACGCCCCCCCCACGCCTAGGCAGTGTCCG
CATGCACCAGTAAACCCCAGCTCTGCCTCTGCTGGTCTCCGCTCTCATTCCCACTCGGGGTTGCTGGGGTGGACTCTGCTCCATGTCCCC
CCTCCTATGGGTGCCTGGGGGGGCTCTGCCGAGGCTGTCACCCCCCCCTGCACGCTGCCCCCAGCCCGGGGCACGCTCTGCTCCGTGG
GTCTGGCACCCTGGCAGGCTCAGGAGGGATGTGGGATGCACCGGGACGCAGCACAAAGCAGCGGGGACCTCGAGGAGAGCAGCACGCC
TTTACTGCACAGCCC

### Supplementary Material S4: NCBI datasets for the *RARRES2* gene in *Anas platyrhynchos*

The data are from the NCBI database https://www.ncbi.nlm.nih.gov/gene/119715860/ (visited on 2026-02-20). The five exons are shown in blue letters within the genomic sequences. Positions of the Start and Stop codons are underlined and highlighted in red and green, respectively. The predicted initiation codon annotated in the NCBI database is in orange letters. Guanines following the consensus sequence $G_{(2-7)}$-$N_{(1-7)}$-$G_{(2-7)}$-$N_{(1-7)}$-$G_{(2-7)}$-$N_{(1-7)}$-$G_{(2-7)}$ and potentially involved in G4 structures are underlined. Stretches of cytosines and guanines are highlighted in yellow and grey, respectively. The GC content of the sequences is given as obtained from the GC content calculator from vectorBuilder.com (https://en.vectorbuilder.com/tool/gc-content-calculator.html)

#### *Anas platyrhynchos RARRES2 gene and its flanking sequences*

>ref|NC_092588.1|:159229548-159235243 *Anas platyrhynchos* isolate ZD024472 breed Pekin duck chromosome 2, IASCAAS_PekinDuck_T2T, whole genome shotgun sequence

CTGGGCGACCATATCGCGATATGAGGGACTCACCGACAGCCCCCGGTACCTCAGTGCCGATGGATTCACCATTAGCCCCCACTATCGCGA
TAACAGCTGACTCACCATCACCCCCAGTACCATTATCGCGACATCGAGCCCCCCGTTCCCCCTCTATCACCCCCCCCGACCCCCCCCAGC
CGGTACCGGGCCGCCCCCGGCCACACACAGAGGCCGCGGGGGGGCCTCGGGGGCTCCGCTCCGGCAGCCGCAGGCCCGGGGGCTCC
GGGGGCGGGCGAGGGCGGCGGCTCCGCGATACGGGGGGCACCGGGGCCCCTCCCCCCGCTCCCCCCCCCCCCTCCCCGGGCCCCGT
TCCCCGCCCCCCCCCCCCCCCCACGGCCCCGGGGCCGCCTCCCCGGGGGACTCACGGCCGCCGGCGTCCCGCGGCGTGATGACGTCG
CCGCGGCGTGCTGACGTCGCCGCGGCGCGGTGACGCCGCCGCGACGATGACGTCAGCGCGGCGGCGACGCCGGCTGGGTGTGAAGGG
GGGGGGGGGGGGGTTAAGCCGCGCCCGCCGCGGGGGCTGCTGGGAGTTGTAGTTCCCGCCCGCCCGCCCGCCACAGCACTTCCGGGT
CACCCTCCCCAACCCAGGGGCGGGCCGGAAGTAGCGCGCGGCACCATAGAGCGCGCGGCTAGAGCGGCGCTACCATAGAGTTGCCCGA
TGTGTGCTAGAGCGCCCCCTGCCGGCCCCCTCAGTCCTCCCCCGTTACCCCCCCGTTAACCCCCGGTACCCCCCAGTACCCCCCAGAAC
CCCCCCGTTATTCCCCCATTACCCCCCAATACCCCCTGGGTACCCCCCAGTACCCCCCCACTACTCCCCATTACCCCCTCATTGCCCCCCA
GTACCCCCCAGTACCCCCCAGTACCCCCCAGTACTCCCCTTTACCCCCCATTACCCCCTCATTGCCCCCCAGTACCCCCCATTATTCCCCC
GTTACCCCCCAATAACTCCTGGGTGCCCCCGGGTACCCCCCCGTTATCCCCCTGTACCCCCCCGGGACCCCTCGGTACCCCCATTCCCCC
CCCAGATCCCCCCCGTTATTCCCCCATTATCCCCCAATACCTCCTGGGTACCCCCCGTTACCCCCCAGTACCTCCCCGTAACTCCCCATTA
CGCCCCCATTACCCCCTGGTACCCCTTGGATACCCCCCAGTACCCCCCCATTACCCCCCGTTACCCCCCGGTACCCCCCCATTACCCCCC
GTTACTCCCTGTTACCCCCCTATTACCCCCCACTACCCATTCGGTACCCCCCGGTACCCCCCCAATACCCCTCAGTACCCCCCATTACCCC
CCGGTACCCCCCTGTTATCCCCTCACTACCCCCCTGCTACCCCCCCATTACCCCCCATTACTCCCCGTTACTCCCCAGTACCCCCCCACTA
CCCATTCGTTACCCCCCACTACCCCCCTGTTACCCCCCATTACCCCCCAGTACCCCCCATTACCCCCCATTACCCCCCACTACCCATTTGGT
ACCCCCGTTACCCCCTCACTACCCCCCCATTATCCCCATTACCCCCCCTCACTCCCCCACCCCCCCCCTCCACCCCCCCTCCCCACCCCC

CTTTCCCCCACCCCGTGCCCGCCGCCCTCCCGCTCCCAACCCCCC**CCCGTAACCCCCCCGTAACCCCCCCCATGGGTGCGCCTCCTCCC**
**GGGGGGGCGGAGCGGGGCCGTTCGGGGCCGTTTGGGACCGGAGAAGAAGCAGCGGCAGCGGTGGTGGCGGTGGCGGTGGTGGCGG**
**CGATGGGGCGGCTGCTGCTGGCCCTCGCCGTGGGCTTGGTGGCCGTGGTGGCCGGTAGCCAGCCCCCCCTGCAGCGGCGCGTGGTGC**
**GGGAGGTGCTCGAGTACTTCCACGGCCGGGGCTCCGTGCACTTCCTCTTCAGGGAGCAATCCCTCGAGGGGGTGCAAGAGCGG**GTGAG
TGCCCCGCGGGTACCGTTACCGGCACCGGGGGGGGGGGACCCTACCCGTGACCCCGTGACCCCTGCGGGGGTCGTGGTGGGGAGCGC
CGGGGGTTTGGGGGTGTCCCGGTGGTGCTGGCCGTGCCCGTTGGCACGGGGCAGGGTGCGCCGGCGGGGTTCGGCTACTCATTAACCA
CGGCACCACCGGGAGCGGACTCGGGGACGCCGGGTCCCGGTGTCCCCGGGCAGGACGCGGTGTCCGGGCTTGGCTCCGTCCCGTCCC
AGTGTCCCCAGTTAGGACGTGGAGCCCCGGTTCAGCTCCGTCCCAACCCAGTGTCCCCAGGCAGGGGTGTACCGGTTCGGCTCTATTCCA
TCCCAGTGTTCCCAGTTAGGACATGGAGCCCCGGTTCAGCTCCGTCCCAACCCGGTGTCCCCTGTTAGGACACGGTGTCCCAGTTCAGCT
CTGTCCCGTCCCAGTGTCCCCAGTTAGGACACGGAGCCCCGGTTTGGCTCCGTCCCGTCCCAGTGTCCCCAGTTAGGACGCGGAGCCCT
GGTTCGGCTCCATCCCAACCCGGTGTCCCCAGGCAGGGGTGTCCCAGTTTGGCCCCGTCCCGTCCCAGTGTCCCCAGTTAGGACACGGA
GCCCCAGTTCGGCTCCGTCCCGTCCCGGTGTCCCTGGGCAGGGGTGTCCCGGTTCAGCTCTGTCCCGTCCCAGTGTCCCCAGTTAGGAC
ACGGAGCCCCGGTTCAGCTCCGTCCCGTCCCGGTGTCCCCAGGCAGGACGCGATGTCCAGGCTTGGATCCGTCCCGTCCCGGTGTCCCC
AGTTAGGACGCGGTGTCCCAGTTCAGCCCCATCCCGTCCCAGTGTCCCCAGTTAGGACACAGAGCCCTGGTTCAGCTCCGTCCCATTCCC
CCAGAGCTCCCCCCGGGCGCTGCCGGTGCTCACGGGGGGCTTGGGGTTGTAGGGACGCCCCCCTCGGAGCCGCTCACCCCTCACGGGG
CCTCGGGTTGATTTGGGGCTGGGTTCGCCCTCGGGGCCGTTGTCCCTGCGCCCACGGGGACGGTGGCAGCAGGAGGGGGCAGGGGGC
AGCACAAATTTTCGGGTCCCTCCTGCTCCTTCCTCACTACACCCAGGTGGATCCTGCCTCTCCTCACCCCGTGGGCACCCCAAAATATCCC
CCCGTGCCCCCCGCGTCCCCCCCTCCCCGCCTCTTATGGGGTCGTTTCCCTCCCCGCACCAG**CAAGACCCCTCGGGGACGTTCGTCCAG**
**CTCCGCGTCAACCTGGTGCAGACCAACTGCAGGAAGAGGGCGCAGAGGACGCACAACTGCAAGGCGGTGGAGAACCGG**GTGAGATTT
GTGGGTTTGGCCCCAAAAACGACCCCGTGAACCCCCCACACTTTGGGTGGGCTTGGGGTGGGGGGGGGGGCAGCGCCGCTGACCCCGT
TGTGTCCCCAG**AGGCGGCCGGCCTGCCTGGCGTGCTACAAGTTTGACACCAGCGATGTCCCCAAAGTGCTGGACAAGTACCACAACTG**
**CGCGCCCAGCCACCACCTGGCCGTCAAG**GTGAGCTATGGGGGGGGGCTCTTGGGGGGGCTGCGGGGCACTCATGGGGGTCCCGGAGG
TGCCCCGGTGCCACCCCCCTCGCCCTCTGCCCCGCAG**GAGATAAAGCAGCGCGACGAGGCCGAGTGTAGGGCCGTGGAGGAGGCCGG**
**CAAGGCGCTGGATGCCCTCTACCTGCCCGGCATGTTCGCCTTCTCCAGAGCTTATCAAGCCTAGGGCGGCTGCCCCAAAACCACG**GTG
GGTACGGGGACGGCCCCCCCGGCCCCCCCCGGGCACCCACCTCCCTCCCCCGGGTGCCCCTAAACGGGGAGGTGCGGGTAGGGGGGG
CTCGTCCCGCAGCCAGCTTTCAGCTCCCCCCCTGTCCCCCTCTTTTTCCAG**GCCAGCCCTAAAGGATGCTGATCCGGGGCCAGCCCGGC**
**CCCCCGAGCTTGCTGCCGCCCCCCCAGCGCTGTGCAATGAAGGGAGGGGGCGTCCTGCAGGCGGCCCCCCCCCCCACCCCAAAACCC**
**CCACGCCTAGGCAGTGTCCGCACGCACCAGTAAACCCCAGCTCTGCCTCT**GCTGGTCTCCGCTCTCATTCCCACTCGGGGTTGCTGGGG
CGGGCTGGGCTCCACGTCCCCTCTCCTGTGGGTGCCCGGGGGGGGGCTCTGCTGAGGCTGTGACCCCCCCCGCACGCTGCCCCCGTGG
GTCTGGCACCCTGGCAGGCTCAGGAGGGATGTGGGATGCACCGGGACGCAGCACAAAGCAGCGGGGACCTCGAGGACAGCCCCACACC
TTTAATGCACAGCCCCATAACACCCCCCCCGCCCTGCAGCCCCCATCCCCACCGTGCCGGGGGGGTCGGGGACAGCTCCAAAATCCGCC
AGACGTTTGGATGAGCTGCTCCTCTGCTGCTGCGGCGGCGGTGGGGGGGACGGGGAGCCCGGGTACCCATGGGTGCCATGAGCTTGGG
ACCCCACGGAGCACAACGAGGCGGATGAAGGAGCCGGAGCGCAGTGGGATTTGGGCACCGCAGCAGCTTGGAGGCGAGGTCGGCCCCG

TGGCTCCTTGGGGGCGGCTGGAATTGGGATGGGGGCGCTCGGGGCTCCGGGACCGGGAGCCCTCAGAAGACGAAGGAGCCCGTGGGG
TCCGTGCGGACGCTGAGCGCCCGCTCCGCCTGGGCGATGGTGTCGTCGGCGCGCCGGCTGAGCTCGCGGCACTCCTGCAGCACCTCCC
CAAACTGCTTGTACGCCTCCTCGATGATGGAGCTGCGCCGGGGCGGCGGCGGCTCCCAAAAACTCGCCTGCACCCAAGGCTGGGCGGC
GCGGGGAGGCGAGGGACCGGGACCGGCACCCGGCGAACCGTCCAGGTCGCGGCACAGCTGGAAGAGCTCGCTGCCCCGACCCGAAAC
CCGCTCGCCGTCGATGGCCTTGAGGCCGGGCAGCGCCTCGGCCAGCGCGGCGCGGTAGGCGGCGGAGGCGGCGCAGACGGGGTTGCT
GAGCTGGCCCAGGGCGTCGCGCAGCCGCAGGCTCTCCAAGCGCCGCAAGCCGGCCAGGCAGCGCAGCTGCTGCAGGCTGCTCACCAG
GTTCCCGGCCAGGTTGAGGCTCTGGAGGTTCTCGCAGGAACCCAGCGGCTCCAGGCTGGAGACGCGGTTTCGGGAGAGGTTGAGGACG
GCCAGCTGCTTGAGGCCGGCCAGCGGGCCCAGCTGCGAGATGGAGTTGCCGGAGAGGTCGAGCCACTCCAGGTGGGCGCAGTCGCCCA
AGCAGCCCAGGTCGGCGATGCCGCGGCCCCGCAGGCGCAGCAGGAGGATGGAGTCGAGGGCGAACTGCCCGCTGCTGGCCTTCAGCA
GCTGCGCCGTGATCCGCAGCCCCGCGCCCTCCTCGCCCTTCTCCCCGTGCGCCTCCATCCGCGCCGTGCGCCCTGCGGGGACCCCGAG
GGTTGGCACCGGCACAGCCCCCCCAAGACCCCCCTATGGGGCTCAAATCCCCCCCGTGAAGCTCAGACCCCCCCCGTGGGACCCCCTCC
TGACCCCCCCGGGGCTCTCCGTGGGGTGCTCGGGGCAGGCGGTGGGGAGACACCGGGGACCCCCCCCCACCTCTCCAAGCACCGGGA
CCCCCCCCTGCGCGCTCACCGAACGGTGGCTCCTGGTGGCCCCCTCGGCTCCGCCTCCCGTTGCCACGGTGATGGAGGGGGAGGGGCA
CCGGGAGCAGCACCGGGACCGAAGGGCATCGGGGAGGGGGG

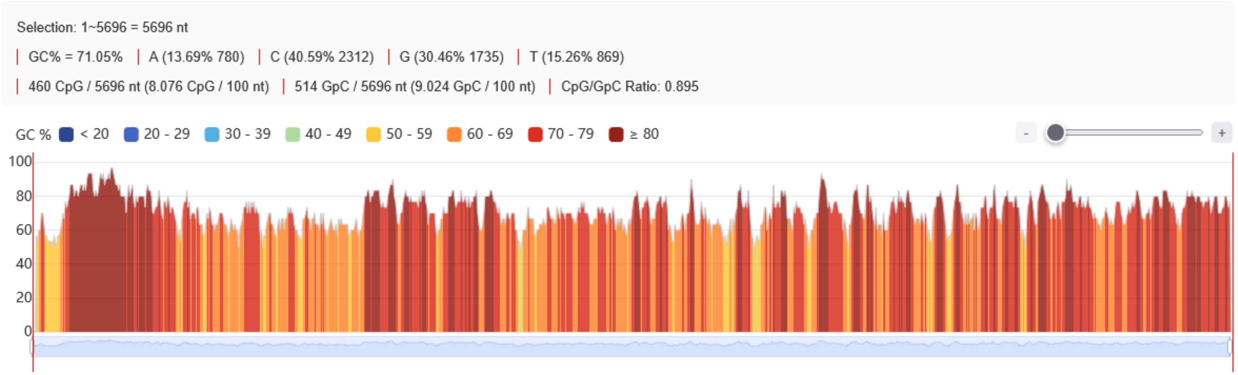

#### *Anas platyrhynchos RARRES2 gene*

>NC_092588.1:159231210-159233583 RARRES2 [organism=*Anas platyrhynchos*] [GeneID=119715860] [chromosome=2] (**2374 bp**)

**CCCGTAACCCCCCCCATGGGTGCGCCTCCTCCCGGGGGGGCGGAGCGGGGCCGTTCGGGGCCGTTTGGGACCGGAGAAGAAGCAGC**
**GGCAGCGGTGGTGGCGGTGGCGGTGGTGGCGGCGATGGGGCGGCTGCTGCTGGCCCTCGCCGTGGGCTTGGTGGCCGTGGTGGCCG**
**GTAGCCAGCCCCCCCTGCAGCGGCGCGTGGTGCGGGAGGTGCTCGAGTACTTCCACGGCCGGGGCTCCGTGCACTTCCTCTTCAGGGA**
**GCAATCCCTCGAGGGGGTGCAAGAGCGG**GTGAGTGCCCCGCGGGTACCGTTACCGGCACCGGGGGGGGGGGACCCTACCCGTGACCC
CGTGACCCCTGCGGGGGTCGTGGTGGGGAGCGCCGGGGGTTTGGGGGTGTCCCGGTGGTGCTGGCCGTGCCCGTTGGCACGGGGCAG
GGTGCGCCGGCGGGGTTCGGCTACTCATTAACCACGGCACCACCGGGAGCGGACTCGGGGACGCCGGGTCCCGGTGTCCCCGGGCAG
GACGCGGTGTCCGGGCTTGGCTCCGTCCCGTCCCAGTGTCCCCAGTTAGGACGTGGAGCCCCGGTTCAGCTCCGTCCCAACCCAGTGTC
CCCAGGCAGGGGTGTACCGGTTCGGCTCTATTCCATCCCAGTGTTCCCAGTTAGGACATGGAGCCCCGGTTCAGCTCCGTCCCAACCCGG
TGTCCCCTGTTAGGACACGGTGTCCCAGTTCAGCTCTGTCCCGTCCCAGTGTCCCCAGTTAGGACACGGAGCCCCGGTTTGGCTCCGTCC
CGTCCCAGTGTCCCCAGTTAGGACGCGGAGCCCTGGTTCGGCTCCATCCCAACCCGGTGTCCCCAGGCAGGGGTGTCCCAGTTTGGCCC
CGTCCCGTCCCAGTGTCCCCAGTTAGGACACGGAGCCCCAGTTCGGCTCCGTCCCGTCCCGGTGTCCCTGGGCAGGGGTGTCCCGGTTC
AGCTCTGTCCCGTCCCAGTGTCCCCAGTTAGGACACGGAGCCCCGGTTCAGCTCCGTCCCGTCCCGGTGTCCCCAGGCAGGACGCGATG
TCCAGGCTTGGATCCGTCCCGTCCCGGTGTCCCCAGTTAGGACGCGGTGTCCCAGTTCAGCCCCATCCCGTCCCAGTGTCCCCAGTTAGG
ACACAGAGCCCTGGTTCAGCTCCGTCCCATTCCCCCAGAGCTCCCCCCGGGCGCTGCCGGTGCTCACGGGGGGCTTGGGGTTGTAGGGA
CGCCCCCCTCGGAGCCGCTCACCCCTCACGGGGCCTCGGGTTGATTTGGGGCTGGGTTCGCCCTCGGGGCCGTTGTCCCTGCGCCCAC
GGGGACGGTGGCAGCAGGAGGGGGCAGGGGGCAGCACAAATTTTCGGGTCCCTCCTGCTCCTTCCTCACTACACCCAGGTGGATCCTGC
CTCTCCTCACCCCGTGGGCACCCCAAAATATCCCCCCGTGCCCCCCGCGTCCCCCCCTCCCCGCCTCTTATGGGGTCGTTTCCCTCCCCG
CACCAG**CAAGACCCCTCGGGGACGTTCGTCCAGCTCCGCGTCAACCTGGTGCAGACCAACTGCAGGAAGAGGGCGCAGAGGACGCAC**
**AACTGCAAGGCGGTGGAGAACCGG**GTGAGATTTGTGGGTTTGGCCCCAAAAACGACCCCGTGAACCCCCCACACTTTGGGTGGGCTTGG
GGTGGGGGGGGGGGCAGCGCCGCTGACCCCGTTGTGTCCCCAG**AGGCGGCCGGCCTGCCTGGCGTGCTACAAGTTTGACACCAGCGA**
**TGTCCCCAAAGTGCTGGACAAGTACCACAACTGCGCGCCCAGCCACCACCTGGCCGTCAAG**GTGAGCTATGGGGGGGGGCTCTTGGGG
GGGCTGCGGGGCACTCATGGGGGTCCCGGAGGTGCCCCGGTGCCACCCCCCTCGCCCTCTGCCCCGCAG**GAGATAAAGCAGCGCGAC**
**GAGGCCGAGTGTAGGGCCGTGGAGGAGGCCGGCAAGGCGCTGGATGCCCTCTACCTGCCCGGCATGTTCGCCTTCTCCAGAGCTTATC**
**AAGCCTAGGGCGGCTGCCCCAAAACCACG**GTGGGTACGGGGACGGCCCCCCCGGCCCCCCCCGGGCACCCACCTCCCTCCCCCGGGT
GCCCCTAAACGGGGAGGTGCGGGTAGGGGGGGCTCGTCCCGCAGCCAGCTTTCAGCTCCCCCCCTGTCCCCCTCTTTTTCCAG**GCCAGC**
**CCTAAAGGATGCTGATCCGGGGCCAGCCCGGCCCCCCGAGCTTGCTGCCGCCCCCCCAGCGCTGTGCAATGAAGGGAGGGGGCGTCC**

**TGCAGGCGGCCCCCCCCCCCACCCCAAAACCCCCACGCCTAGGCAGTGTCCGCACGCACCAGTAAACCCCAGCTCTGCCTCT**

#### GC Content Calculator

Selection: 1~2374 = 2374 nt

| GC% = 70.05% | A (13.1% 311) | C (36.44% 865) | G (33.61% 798) | T (16.85% 400)

| 182 CpG / 2374 nt (7.666 CpG / 100 nt) | 203 GpC / 2374 nt (8.551 GpC / 100 nt) | CpG/GpC Ratio: 0.897

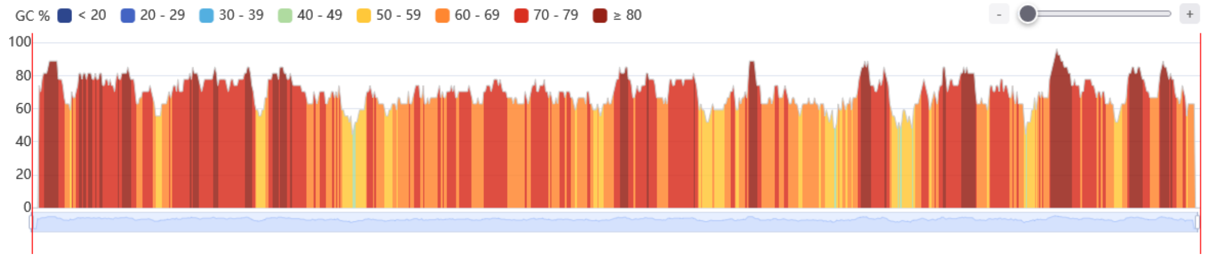

#### *Anas platyrhynchos RARRES2 mRNA*

>ref|XM_038174501.2|:1-808 PREDICTED: *Anas platyrhynchos* retinoic acid receptor responder 2 (RARRES2), mRNA (**808 bases**)

CCCGTAACCCCCCCC**ATG**GGTGCGCCTCCTCCCGGGGGGGCGGAGCGGGGCCGTTCGGGGCCGTTTGGGACCGGAGAAGAAGCAGCG
GCAGCGGTGGTGGCGGTGGCGGTGGTGGCGGCG**ATG**GGGCGGCTGCTGCTGGCCCTCGCCGTGGGCTTGGTGGCCGTGGTGGCCGGT
AGCCAGCCCCCCCTGCAGCGGCGCGTGGTGCGGGAGGTGCTCGAGTACTTCCACGGCCGGGGCTCCGTGCACTTCCTCTTCAGGGAGC
AATCCCTCGAGGGGGTGCAAGAGCGGCAAGACCCCTCGGGGACGTTCGTCCAGCTCCGCGTCAACCTGGTGCAGACCAACTGCAGGAAG
AGGGCGCAGAGGACGCACAACTGCAAGGCGGTGGAGAACCGGAGGCGGCCGGCCTGCCTGGCGTGCTACAAGTTTGACACCAGCGATG
TCCCCAAAGTGCTGGACAAGTACCACAACTGCGCGCCCAGCCACCACCTGGCCGTCAAGGAGATAAAGCAGCGCGACGAGGCCGAGTGT
AGGGCCGTGGAGGAGGCCGGCAAGGCGCTGGATGCCCTCTACCTGCCCGGCATGTTCGCCTTCTCCAGAGCTTATCAAGCC**TAG**GGCGG
CTGCCCCAAAACCACGGCCAGCCCTAAAGGATGCTGATCCGGGGCCAGCCCGGCCCCCCGAGCTTGCTGCCGCCCCCCCAGCGCTGTG
CAATGAAGGGAGGGGGCGTCCTGCAGGCGGCCCCCCCCCCCACCCCAAAACCCCCACGCCTAGGCAGTGTCCGCACGCACCAGTAAAC
CCCAGCTCTGCCTCT

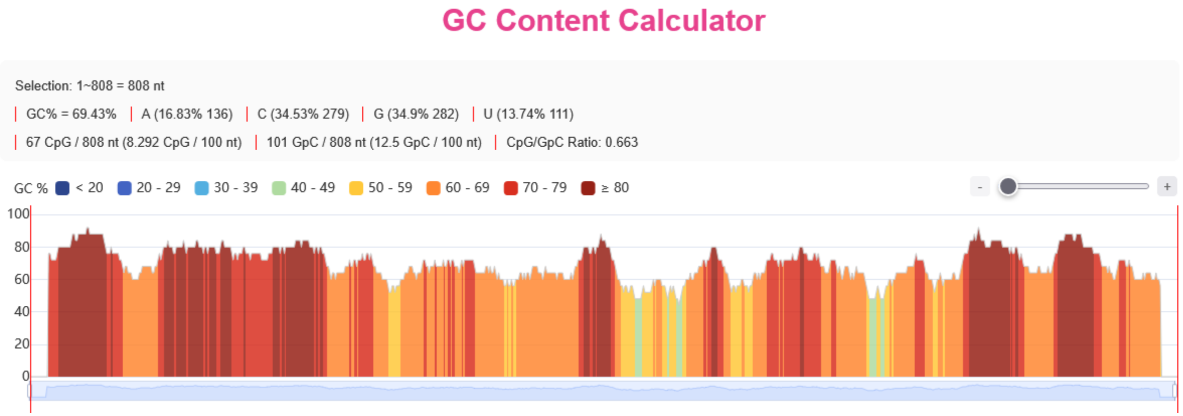

#### ***Additional data***

>ref|XP_038030429.2|:1-198 retinoic acid receptor responder protein 2 [*Anas platyrhynchos*] (**198 aa**)

MGAPPPGGAERGRSGPFGTGEEAAAAVVAVAVVAAMGRLLLALAVGLVAVVAGSQPPLQRRVVREVLEYFHGRGSVHFLFREQSLEGVQERQ
DPSGTFVQLRVNLVQTNCRKRAQRTHNCKAVENRRRPACLACYKFDTSDVPKVLDKYHNCAPSHHLAVKEIKQRDEAECRAVEEAGKALDALYL
PGMFAFSRAYQA

>ref|XM_038174501.2|:1-288 PREDICTED: *Anas platyrhynchos* retinoic acid receptor responder 2 (RARRES2), mRNA, **EXON1**

CCCGTAACCCCCCCCATGGGTGCGCCTCCTCCCGGGGGGGCGGAGCGGGGCCGTTCGGGGCCGTTTGGGACCGGAGAAGAAGCAGCG
GCAGCGGTGGTGGCGGTGGCGGTGGTGGCGGCGATGGGGCGGCTGCTGCTGGCCCTCGCCGTGGGCTTGGTGGCCGTGGTGGCCGGT
AGCCAGCCCCCCCTGCAGCGGCGCGTGGTGCGGGAGGTGCTCGAGTACTTCCACGGCCGGGGCTCCGTGCACTTCCTCTTCAGGGAGC
AATCCCTCGAGGGGGTGCAAGAGCGG

>ref|XM_038174501.2|:289-393 PREDICTED: *Anas platyrhynchos* retinoic acid receptor responder 2 (RARRES2), mRNA, **EXON2**

CAAGACCCCTCGGGGACGTTCGTCCAGCTCCGCGTCAACCTGGTGCAGACCAACTGCAGGAAGAGGGCGCAGAGGACGCACAACTGCAA
GGCGGTGGAGAACCGG

>ref|XM_038174501.2|:394-498 PREDICTED: *Anas platyrhynchos* retinoic acid receptor responder 2 (RARRES2), mRNA, **EXON3**

AGGCGGCCGGCCTGCCTGGCGTGCTACAAGTTTGACACCAGCGATGTCCCCAAAGTGCTGGACAAGTACCACAACTGCGCGCCCAGCCA
CCACCTGGCCGTCAAG

>ref|XM_038174501.2|:499-633 PREDICTED: *Anas platyrhynchos* retinoic acid receptor responder 2 (RARRES2), mRNA, **EXON4**

GAGATAAAGCAGCGCGACGAGGCCGAGTGTAGGGCCGTGGAGGAGGCCGGCAAGGCGCTGGATGCCCTCTACCTGCCCGGCATGTTCG
CCTTCTCCAGAGCTTATCAAGCCTAGGGCGGCTGCCCCAAAACCACG

>ref|XM_038174501.2|:634-808 PREDICTED: *Anas platyrhynchos* retinoic acid receptor responder 2 (RARRES2), mRNA, **EXON5**

GCCAGCCCTAAAGGATGCTGATCCGGGGCCAGCCCGGCCCCCCGAGCTTGCTGCCGCCCCCCCAGCGCTGTGCAATGAAGGGAGGGGG
CGTCCTGCAGGCGGCCCCCCCCCCCACCCCAAAACCCCCACGCCTAGGCAGTGTCCGCACGCACCAGTAAACCCCAGCTCTGCCTCT

### Supplementary material S5: NCBI datasets for the *RARRES2* gene in *Aythya fuligula*

The data are from the NCBI database https://www.ncbi.nlm.nih.gov/gene/116486876/ (visited on 2026-02-20). The five exons are shown in blue letters within the genomic sequences. Positions of the Start and Stop codons are underlined and highlighted in red and green, respectively. Guanines following the consensus sequence $G_{(2-7)}$-$N_{(1-7)}$-$G_{(2-7)}$-$N_{(1-7)}$-$G_{(2-7)}$-$N_{(1-7)}$-$G_{(2-7)}$ and potentially involved in G4 structures are underlined. Stretches of cytosines and guanines are highlighted in yellow and grey, respectively. The GC content of the sequences is given as obtained from the GC content calculator from vectorBuilder.com (https://en.vectorbuilder.com/tool/gc-content-calculator.html)

#### *Aythya fuligula RARRES2 gene and its flanking sequences*

>NC_045560.1:c536425-532637 *Aythya fuligula* isolate bAytFul2 chromosome 2, bAytFul2.pri, whole genome shotgun sequence

CCCCTGGGTACCCCCCGTACCCCTTTGGTACCCCCCAGAACCCCCCCGTTATTCCCCTGTTACCCCCCAATACCCCCTGGGTACCCCCCA
GTACCCCCCCAGTACTCTCCTGTTACCCCCCATTACCCCCCCATTACCCCCCAGTACCCCCAATTATTCCCCTGTTACCCCCCAATACCCCC
TGGGTACCCCCAGTTATCCCCCGTTACCCCCCCAGTACCCCTCAGTACCCCTCGGTACCCCCATTACCCCCCAGAACCCCCCCGTTATTCC
CCCGTTACCCCCCAATACCCCCTGGGTACCCCCCATTACCCCCCCCATTACCTCCCCAGTATCCCCCATTACCCCCCAGTACCCTCTGGTA
CCCCCCATTATTCCCCTGTTACCCCCCAATACCCCCTAGGTACCCCCCGGTACCCCCCCATTAACCCCTGTTACCCCCCCAGTACCTCCCC
GTTATTCCCCCATTACCCCCCAATACCCCCTGGGTACCCCCCAGTACCTCCCCGTAACTCCCCATTACATCCCCATTACCCCCTGGTACCC
CCTGGATACCCCCCGTTACCCCCCCATTACCCCCTGTTACCCTCCAGTACCCCCTAGGTACCCCCCATTACACCCACCATTACCCCCCATT
ACCCCCATTACCCCCCATTACCCCCCATTACCCCCCAGTACCCCCCACTACCCATTCGGCACCCCCAGTTACCCCCTGTTACCCCCTCCCT
ACTCCCCCATTACCCCCGTTACCCCCTCACTACCCCCCATTCCCCCCCCATTACCCCCCCTCACCCCCCTCCCCACCCCAAACCCTCCCCC
TCCCCCCCCCCCCCCCCCCCCCACCCCCTCCCCACCCCCCCTTTCCCACCCCGTCCCCGCTGCCCTCTCCCTCCCAGCCCCGCTCCGTG
ACCCCCCCAACCCCCCCCCCACCCCTCCCCATGGGTGCGCCTCCTCCCGGGGGGGCGGAGCGGGGGCCGTTTCGGGGCCGTTTCGGGA
CCGG**AGCAGCGGTGGTGGCGGTGGCGGTGGCGGCGATGGGGCGGCTGCTGCTGGCCCTGGCCGTGGGCTTGGTGGCCGTGGCGGCC**
**GCTAGCCAGCCCCCGCTGCAGCGGCGCGTGGTGCGGGAGGTGCTCGAGTACTTCCACGGCCGGGGGAACGTGCTCTTCCTCTTCAGGG**
**AGCAATCCCTCGAGGGGGTGCTCGAGCGG**GTGAGTGCCCCGTGGCTACCGCTACCGGCACCGTGGGATGGGGAGTGGGGGGGACGGG
GACCCTGCCCGTGACCCCGCGGGGGTCGTGCTGGGGAACCGCGGGGTGTGGGTAGGGGCTGGGGGTTGGGGGTGCCCCGCGGTGCCC
CGCGGTGTCCCGGTGGGGCCGGCCGTGCCCGTTGGCACGGGGCAGGGTGCGCTGGCGGGGCTCGGCTACTCATTAACCACGGCACCAC
CGGGAGCGGACACGGGGCAGGACGCGGTGGCCCAGTCCGGCTCCGTCCCGTCCCAGTGTCCCCAGTTAGGACGCGGAGCCCCGGTTCG
GCTCCGTCCCGTTCCCCCCGGAGCTCTCCCCCCCCCCCCGGGTGCTGCCCGGTGCTCACGGGGGTTTGGGGACCCTAGGGACGCCCCC
CTTGGGGCCGCTCACCCCTCACGGGGCCTCGGGTTGATTTGGGGCTGGGTTTGCCCTCGGGGCCGTTGTCCCTGCGCCCACGGGGACG
GTGGCAGCAGGAGGGGGCAGGGGGCGGTGGGAGGGGGCAGCACCAACTTTTCGGGTCCCTCCTGGTCCTTCCTCCCTGACCCAAGGCA

CCCAGGCGGATCCTGCCTCTCTCACCCCGTGGGCACCCCAAAATATCCCCCCAGCCAGCCGCCCGTGCCCCCCGTGTCCCCCTCCCTGC
CTCTTACGGGGTCGTTTCCCTCCCGCACCAG**CAAGACCCTTCGGGGACGTTCATCCAGCTCCGCGTCAACCTCGTGCAGACCAACTGCA**
**GGAAGAGGGCGCAGAGGACGCAGAACTGCAAGGCGGTGGAGAACCGG**GTGAGGTTTGCGGGTTTGTCCCCCCAAAACGGCCCCGCGA
ACCCCTTTTTGGGGCAGGCACGGGGCCGGCGGGGATCAGGGGTGAGCCGGGGGTGGGCTGGGGGCTTGGGGGGCAGCGCCGCTGACC
CCGTTGTGTCCCCAG**AGGAGGCCGGCCTGCCTGGCGTGCTACAAGTTTGACAACAGCGATGTCCCCAAGGTGCTGGACAAGTACCACA**
**ACTGCGCGCCCAGCCACCACCTGGCCGTCAAG**GTGAGCCGTGGGGGGGGGGGTTCTGGGGGGCTGCGGGGCACTCACAGGGGTCCCG
GAGGTGCCCCCCCCGGTGCCACCCCCTCGCCCTCTGCCCCGCAG**GAGATAAAGCAGCGCGACGAGGCCGAGTGCAGGGCCGTGGAGG**
**AGGCCGGCAAGTCGACGGATGCGCTCTACCTGCCCGGCATGTTCGCCTTCTCCAGAGCCTACCAGGCCTAGGGCGGCCGCCCCCCCGG**
**CCACG**GTGGGTACGGGGACGGCCCCCCCCCAAGGCACCCACCTCCCCCCGGGTGCCCCTGCCTGGGGTGGGGGGGCTCGTCCCGCAG
CCGGCTCTCAGCTCCCCCCCCCGTCCCCCTCTCTCTTTCCAG**GCGCCGCGTCCGCCAGCCCTAAAGGATGCTGATCCGGGGCCAGCCC**
**GGCCCCCCGAGCTTGCTGCCCCCCAGCGCTGTGCAATGAAGGGAGGGGGCGTCCTGCAGGCGGCCCCCACCCCCCCACACACCCCCC**
**CACGCCTAGGCAGTGTCCACATGCACCAGTAAACCCCAGCT**CTGCCTCTGCTGGTCTCCGCTCTCATTCCCACTCAGGGTTGCTGGGGC
GCACTGGGCTCCACATCCCCACTCCTGTGGGTGCCCGGGGGGGCTCTGCCGAAGCTGTCCCCCCCCCCCGCACGCTGCCCCCAGCCCG
GGGCACGCTCTGCTCCATGGGTCTTGCACCCTGGCATGCTCAGGAGGGATGTGGGATGCACCGGGACGCAGCACAAAGCAGCAGGGACC
TCGAGGACAGCCCCACACCTTTACTGCACAGCCCCGTGACACCCCTCCAGCCCCACCCGCAGCCCCCCACCCTGCAGCCCCCATCCCCA
CCTCGCAGCACGGCTCCTCCACCGTGCCGGGGGGGTCGGGGACAGCTCCAAAATCTGCCAGACGTGGAGGTGAGCAGCTCCTCTGCTGC
GGTGGGAGGGACGGGGAGCCCGGGTACCCATGGGTGCCGTGAGCTCGGGACCCTCCGGGATCTGCCCCAGGGTCTGAGGGCACGGAG
CACAACGAGGCGGATGAAGGAACCAGAGCGGAGTGGGGCTCGGGCACCGCAGCAGCCCGGAGGCGAGGTCGGCCCCGTGGCTCCTCG
GGGGCGGCTGGAATTGGGCCGGGGGCGCGCGGGGCTCCGGGACCAGGAGCACTCAGAAGACGAAGGAGCCGGGGTCCGCGCGGACG
CTCAGCGCCCGCTCCGCCTGGGCGATGGTGTCGTCGGCGCGCCGGCTGAGCTCGCGGCACTCCTGCAGCGCCTCCCCGAACTGCTTGT
AGGCCTCCTCGATGATGGAGCTGCGCCGGGGCGGCGGCGGCTCCCAAAAACTCGCCTGCACCCAGGGCTGGGCGGCGCGGGGCGGCG
CGGGGCCGGGGCCGGCACCCGGCGAACCGTCGAGGTCGCGGCAGAGCTGGAAGAGCTCGCTGCCCCGGCCCGACACCCGCTCGCCGT
CGATGGCCTTGAGGCCGGGCAGCGCCTCGGCCAGCGCGGCGCGGTAGGCGGCGGCGGCGGCGCAGACGGGGTTGC

### GC Content Calculator

Selection: 1~3789 = 3789 nt

| GC% = 71.31% | A (13.54% 513) | C (41.65% 1578) | G (29.66% 1124) | T (15.15% 574)

| 275 CpG / 3789 nt (7.258 CpG / 100 nt) | 334 GpC / 3789 nt (8.815 GpC / 100 nt) | CpG/GpC Ratio: 0.823

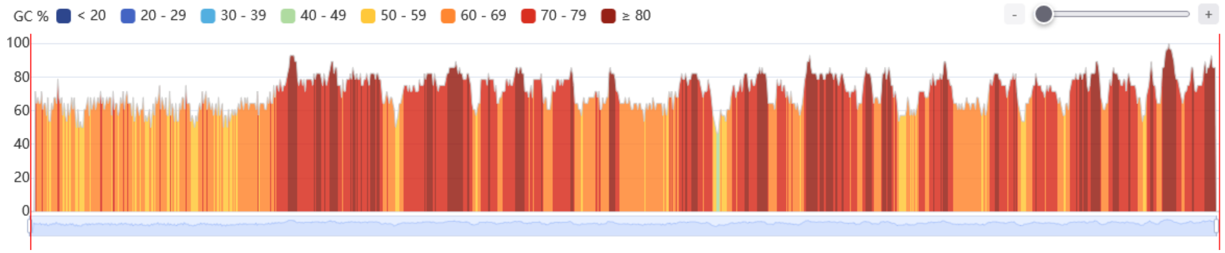

#### *Aythya fuligula RARRES2 gene (1789 bp)*

>NC_045560.1:c535425-533637 Aythya fuligula isolate bAytFul2 chromosome 2, bAytFul2.pri, whole genome shotgun sequence

**AGCAGCGGTGGTGGCGGTGGCGGTGGCGGCGATGGGGCGGCTGCTGCTGGCCCTGGCCGTGGGCTTGGTGGCCGTGGCGGCCGCTA**
**GCCAGCCCCCGCTGCAGCGGCGCGTGGTGCGGGAGGTGCTCGAGTACTTCCACGGCCGGGGGAACGTGCTCTTCCTCTTCAGGGAGC**
**AATCCCTCGAGGGGGTGCTCGAGCGG**GTGAGTGCCCCGTGGCTACCGCTACCGGCACCGTGGGATGGGGAGTGGGGGGGACGGGGAC
CCTGCCCGTGACCCCGCGGGGGTCGTGCTGGGGAACCGCGGGGTGTGGGTAGGGGCTGGGGGTTGGGGGTGCCCCGCGGTGCCCCGC
GGTGTCCCGGTGGGGCCGGCCGTGCCCGTTGGCACGGGGCAGGGTGCGCTGGCGGGGCTCGGCTACTCATTAACCACGGCACCACCG
GGAGCGGACACGGGGCAGGACGCGGTGGCCCAGTCCGGCTCCGTCCCGTCCCAGTGTCCCCAGTTAGGACGCGGAGCCCCGGTTCGGC
TCCGTCCCGTTCCCCCCGGAGCTCTCCCCCCCCCCCCGGGTGCTGCCCGGTGCTCACGGGGGTTTGGGGACCCTAGGGACGCCCCCCT
TGGGGCCGCTCACCCCTCACGGGGCCTCGGGTTGATTTGGGGCTGGGTTTGCCCTCGGGGCCGTTGTCCCTGCGCCCACGGGGACGGT
GGCAGCAGGAGGGGGCAGGGGGCGGTGGGAGGGGGCAGCACCAACTTTTCGGGTCCCTCCTGGTCCTTCCTCCCTGACCCAAGGCACC
CAGGCGGATCCTGCCTCTCTCACCCCGTGGGCACCCCAAAATATCCCCCCAGCCAGCCGCCCGTGCCCCCCGTGTCCCCCTCCCTGCCT
CTTACGGGGTCGTTTCCCTCCCGCACCAG**CAAGACCCTTCGGGGACGTTCATCCAGCTCCGCGTCAACCTCGTGCAGACCAACTGCAGG**
**AAGAGGGCGCAGAGGACGCAGAACTGCAAGGCGGTGGAGAACCGG**GTGAGGTTTGCGGGTTTGTCCCCCCAAAACGGCCCCGCGAAC
CCCTTTTTGGGGCAGGCACGGGGCCGGCGGGGATCAGGGGTGAGCCGGGGGTGGGCTGGGGGCTTGGGGGGCAGCGCCGCTGACCCC
GTTGTGTCCCCAG**AGGAGGCCGGCCTGCCTGGCGTGCTACAAGTTTGACAACAGCGATGTCCCCAAGGTGCTGGACAAGTACCACAAC**
**TGCGCGCCCAGCCACCACCTGGCCGTCAAG**GTGAGCCGTGGGGGGGGGGGTTCTGGGGGGCTGCGGGGCACTCACAGGGGTCCCGGA
GGTGCCCCCCCCGGTGCCACCCCCTCGCCCTCTGCCCCGCAG**GAGATAAAGCAGCGCGACGAGGCCGAGTGCAGGGCCGTGGAGGAG**
**GCCGGCAAGTCGACGGATGCGCTCTACCTGCCCGGCATGTTCGCCTTCTCCAGAGCCTACCAGGCCTAGGGCGGCCGCCCCCCCGGCC**
**ACG**GTGGGTACGGGGACGGCCCCCCCCCAAGGCACCCACCTCCCCCCGGGTGCCCCTGCCTGGGGTGGGGGGGCTCGTCCCGCAGCC
GGCTCTCAGCTCCCCCCCCCGTCCCCCTCTCTCTTTCCAG**GCGCCGCGTCCGCCAGCCCTAAAGGATGCTGATCCGGGGCCAGCCCGG**
**CCCCCCGAGCTTGCTGCCCCCCAGCGCTGTGCAATGAAGGGAGGGGGCGTCCTGCAGGCGGCCCCCACCCCCCCACACACCCCCCCA**
**CGCCTAGGCAGTGTCCACATGCACCAGTAAACCCCAGCT**

### GC Content Calculator

Selection: 1~1789 = 1789 nt

| GC% = 72.72% | A (12.47% 223) | C (36.22% 648) | G (36.5% 653) | T (14.81% 265)

| 148 CpG / 1789 nt (8.273 CpG / 100 nt) | 188 GpC / 1789 nt (10.509 GpC / 100 nt) | CpG/GpC Ratio: 0.787

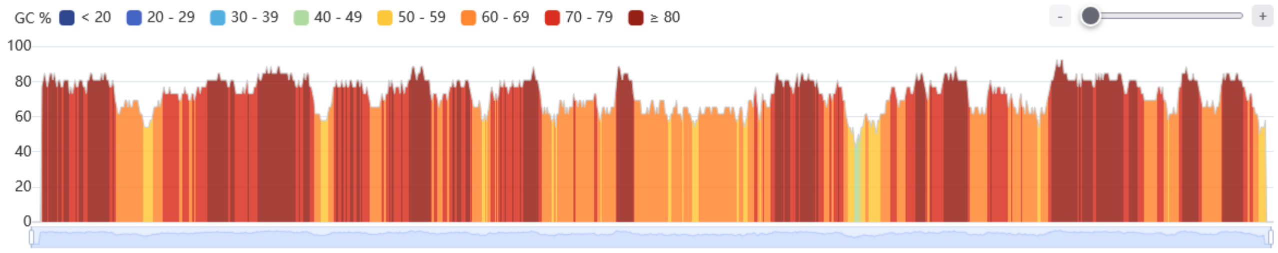

### ***Aythya fuligula RARRES2 mRNA***

>ref|XM_032183403.1|:1-719 PREDICTED: *Aythya fuligula* retinoic acid receptor responder 2 (RARRES2), mRNA (**719 bases**)

AGCAGCGGTGGTGGCGGTGGCGGTGGCGGCGATGGGGCGGCTGCTGCTGGCCCTGGCCGTGGGCTTGGTGGCCGTGGCGGCCGCTAG
CCAGCCCCCGCTGCAGCGGCGCGTGGTGCGGGAGGTGCTCGAGTACTTCCACGGCCGGGGGAACGTGCTCTTCCTCTTCAGGGAGCAAT
CCCTCGAGGGGGTGCTCGAGCGGCAAGACCCTTCGGGGACGTTCATCCAGCTCCGCGTCAACCTCGTGCAGACCAACTGCAGGAAGAGG
GCGCAGAGGACGCAGAACTGCAAGGCGGTGGAGAACCGGAGGAGGCCGGCCTGCCTGGCGTGCTACAAGTTTGACAACAGCGATGTCC
CCAAGGTGCTGGACAAGTACCACAACTGCGCGCCCAGCCACCACCTGGCCGTCAAGGAGATAAAGCAGCGCGACGAGGCCGAGTGCAGG
GCCGTGGAGGAGGCCGGCAAGTCGACGGATGCGCTCTACCTGCCCGGCATGTTCGCCTTCTCCAGAGCCTACCAGGCCTAGGGCGGCC
GCCCCCCCGGCCACGGCGCCGCGTCCGCCAGCCCTAAAGGATGCTGATCCGGGGCCAGCCCGGCCCCCCGAGCTTGCTGCCCCCCAGC
GCTGTGCAATGAAGGGAGGGGGCGTCCTGCAGGCGGCCCCCACCCCCCCACACACCCCCCCACGCCTAGGCAGTGTCCACATGCACCA
GTAAACCCCAGCT

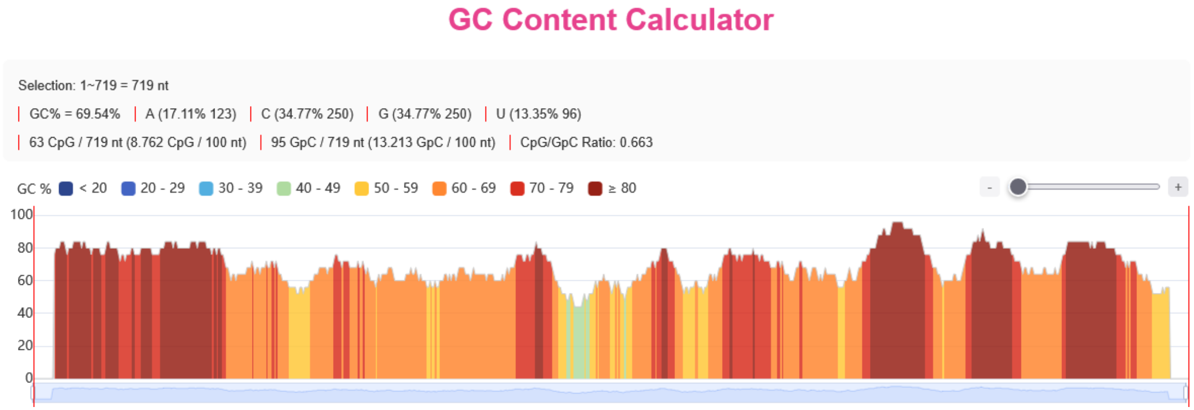

#### *Additional data*

>ref|XP_032039294.1|:1-163 retinoic acid receptor responder protein 2 [*Aythya fuligula*] (**163 aa**)

MGRLLLALAVGLVAVAAASQPPLQRRVVREVLEYFHGRGNVLFLFREQSLEGVLERQDPSGTFIQLRVNLVQTNCRKRAQRTQNCKAVENRRRP
ACLACYKFDNSDVPKVLDKYHNCAPSHHLAVKEIKQRDEAECRAVEEAGKSTDALYLPGMFAFSRAYQA

>ref|XM_032183403.1|:1-199 PREDICTED: *Aythya fuligula* retinoic acid receptor responder 2 (RARRES2), **EXON 1** (199 bp)

AGCAGCGGTGGTGGCGGTGGCGGTGGCGGCG**ATG**GGGCGGCTGCTGCTGGCCCTGGCCGTGGGCTTGGTGGCCGTGGCGGCCGCTAG
CCAGCCCCCGCTGCAGCGGCGCGTGGTGCGGGAGGTGCTCGAGTACTTCCACGGCCGGGGGAACGTGCTCTTCCTCTTCAGGGAGCAAT
CCCTCGAGGGGGTGCTCGAGCGG

>ref|XM_032183403.1|:200-304 PREDICTED: *Aythya fuligula* retinoic acid receptor responder 2 (RARRES2), **EXON 2** (105 bp)

CAAGACCCTTCGGGGACGTTCATCCAGCTCCGCGTCAACCTCGTGCAGACCAACTGCAGGAAGAGGGCGCAGAGGACGCAGAACTGCAA
GGCGGTGGAGAACCGG

>ref|XM_032183403.1|:305-409 PREDICTED: *Aythya fuligula* retinoic acid receptor responder 2 (RARRES2), **EXON 3** (105 bp)

AGGAGGCCGGCCTGCCTGGCGTGCTACAAGTTTGACAACAGCGATGTCCCCAAGGTGCTGGACAAGTACCACAACTGCGCGCCCAGCCA
CCACCTGGCCGTCAAG

>ref|XM_032183403.1|:410-545 PREDICTED: *Aythya fuligula* retinoic acid receptor responder 2 (RARRES2), **EXON 4** (136 bp)

GAGATAAAGCAGCGCGACGAGGCCGAGTGCAGGGCCGTGGAGGAGGCCGGCAAGTCGACGGATGCGCTCTACCTGCCCGGCATGTTCG
CCTTCTCCAGAGCCTACCAGGCC**TAG**GGCGGCCGCCCCCCCGGCCACG

>ref|XM_032183403.1|:546-719 PREDICTED: *Aythya fuligula* retinoic acid receptor responder 2 (RARRES2), **EXON 5** (174 bp)

GCGCCGCGTCCGCCAGCCCTAAAGGATGCTGATCCGGGGCCAGCCCGGCCCCCCGAGCTTGCTGCCCCCCAGCGCTGTGCAATGAAGG
GAGGGGGCGTCCTGCAGGCGGCCCCCACCCCCCCACACACCCCCCCACGCCTAGGCAGTGTCCACATGCACCAGTAAACCCCAGCT

### Supplementary Material S6: *RARRES2* gene and its flanking sequences in the female common duck Met4832

This sequence is 4049bp long and was called NanoSangerMet4832. The five exons are shown in blue letters. They are noted according to the ones described for *RARRES2* gene in *Anas platyrhynchos* in the NCBI database (see Supplementary Document 4). Positions of the Start and Stop codons are underlined and highlighted in red and green, respectively. The variants detected inside the coding sequence are highlighted in green (see Supplementary Table 3). The GC content of the sequences is given as obtained from the GC content calculator from vectorBuilder.com (https://en.vectorbuilder.com/tool/gc-content-calculator.html)

#### *NanoSangerMet4832 (4049bp)*

GNNACCCCCCCGTTAACCCCCGGTACCCCCCAGTACCCCCCAGAACCCCCCCGTTATTCCCCATTACCCCCCAATACCCCCTGGGTACCC
CCCAGTACCCCCCCACTACTCCCCATTACCCCCTCATTGCCCCCCAGTACCCCCAGTACCCCCCAGTACTCCCCTTTACCCCCATTACCCC
CTCATTGCCCCCCAGTACCCCCCATTATTCCCCATTACCCCCCAATAACTCCTGGGTGCCCCCGGGTACCCCCCCGTTATCCCCCTGTACC
CCCCCGGTACCCCTTGGTACCCCCATTCCCCCCTCAGACCCCCCGTTATTCCCCCGTTATCCCCCAACACCCCCTGGGTACCCCCCATTAC
CCCCCAGTACTCCCCATTACCCCCTGTTACCCCCCAGAACCCCCCCGTTATTCCCCATTATCCCCCAACACCCCCTGGGTACCCCCTGTTA
CCCCCCAGTACCTCCCCGTAACTCCCCATTACCCCCCCATTACCCCCTGGTACCCCTTCCCCTGTTTCCCCTCACTACCCCCCTGCTACCC
CCCCATTACCCCCCATTACTCCCCGTTACTCCCCAGTACCCCCCCACTACCCATTCGTTACCCCCCACTACCCCCCTGTTACCCCCCATTAC
CCCCCAGTACCCCCCATTACCCCCCATTACCCCCCACTACCCATTTGGTACCCCCGTTACCCCCTCACTACCCCCCCATTACCCCCATTAC
CCCCCCTCACTCCCCCCCGCACCCCCCCTCCACCTCTCCACCCCCCCCCACCCTCCCTTTCCCCCACCCCGTGCCCGCTGCCCTCCCGCT
CCCAACCCCCCCCCATAACCCC**CCCGTAACCCCCCCCCATGGGTGCGCCTCCTCCCGGGGGGCGGAGCGGGGCCGTTCGGGGCCGTTT**
**GGGACCGGAGAAGAAGCAGCGGCAGCGGTGGTGGCGGTGGCGGTGGTGGCGGCGATGGGGCGGCTGCTGCTGGCCCTCGCCGTGGG**
**CTTGGTGGCCGTGGTGGCCGGTAGCCAGCCCCCCCTGCAGCGGCGCGTGGTGCGGGAGGTGCTCGAGTACTTCCACGGCCGGGGCTC**
**CGTGCACTTCCTCTTCAGGGAGCAATCCCTCGAGGGGGTGCAAGAGCGG**GTGAGTGCCCCGCGGGTACCGTTACCGGCACCGGGGGG
GGGGGACCCTACCCGTGACCCGTGACCCCTGCGGGGGTCGTGGTGGGGAGCGCCGGGGGTTTGGGGGTGTCCCGGTGGTGCTGGCCG
TGCCCGTTGGCACGGGGCAGGGTGCGCCGGCGGGGTTCGGCTACTCATTAACCACGGCACCACCGGGAGTGGACTCGGGGACGCCGGG
TCCCGGTGTCCCCGGGCAGGACGCGGTGTCCCAGTTCAGCTCCGTCCTGTCCAGTGTCCCAGTTAGGACACGGAGTCCCGGTTCAGCTC
CGTCCCAACCCAGTGTCCCCAGGCAGGGGTGTACCGGTTCGGCTCTATCCCATCCCAGTGTTCCCAGTTAGGACGCGGAGTCCCGGTTCA
GCTCCGTCCCAGTGTTCCCAGTTAGGACGCGGAGCCCCGGTTCAGCTCCGTCCAGTGTTCCCAGTTAGGACGCGGAGCCCCGGTTCGGC
TCCGTCCCATCCCGGTGTCCCCAGTTAGGACGCGGAGCCCCAGTTCGGCTCCGTCCCAACCCAGTGTCCCCAGGCAGGGGTGTACCGGT
TCGGCTCTATCCCATCCCAGTGTTCCCAGTTAGGACGCGGAGCCCCAGTTCAGCTCCGTCCAGTGTTCCCAGTTAGGACGTGGAGCCCCG
GTTTGGCTCCGTCCCGTCCCAGTGTCCCCAGTTAGGACGTGGAGCCCCGGTTCGGCTCCGTCCAGCCCGGTGTCCCCAGGCAGGGGTGT
CCCAGTTCGGCCCCGTCCATCCCAGTGTCCCCAGTTAGGACACAGAGCCCTGGTTCGGCTCCGTCCCATTCCCCCGGAGCTCCCCCCGG

GCGCTGCCGGTGCTCACGGGGGTTTGGGGCCGTAGGGACGCCCCCCTTGGAGCCGCTCGCCCCTCACGGGGCCTCGGGTTGATTTGGG
GCTGGGTTTGCGCTCGGGGCCGTTGTCCCTGCGCCCACGGGGACGGGGCAGCAGGAGGGGGCAGGGGGCAGCACAACTTTTCGGGTCC
CTCCTGCTCCTTCCTCGCTACACCCAGGCGGATCCTGCCTCTCCTCACCCCGTGGGCACCCCAAAATATCCCCCCGTGCCCCCCGCGTCC
CCCCTCCCCGCCTCTTATGGGGTCGTTTCCCTCCCGCACCAG**CAAGACCCCTCGGGGACGTTCGTCCAGCTCCGCGTCAACCTGGTGCA**
**GACCAACTGCAGGAAGAGGGCGCAGAGGACGCACAACTGCAAGGCGGTGGAGAACCGG**GTGAGATTTATGGGTTTGGCCCCAAAAAC
GACCCCGTGAACCCCCCCCCCTTTTTGGGTGGGCTTGGGGGGGGGGGGGGGGCAGCGCCGCTGACCCGTTGTGTCCCCAG**AGGCGGC**
**CGGCCTGCCTGGCGTGCTACAAGTTTGACACCAGCGATGTCCCCAAAGTGCTGGACAAGTCCCACAACTGCGCGCCCAGCCACCACCT**
**GGCCGTCAAG**GTGAGCTATGGGGGGGGGCTCCTGGGGGGGCTGCGGGGCGCTCATGGGGGTCCCGGAGGTGCCCCGGTGCCACCCCC
CTCGCCCTCTGCCCCGCAG**GAGATAAAGCAGCGCGACGAGGCCGAGTGTAGGGCCGTGGAGGAGGCCGGCAAGGCGCTGGATGCCCT**
**CTACCTGCCCGGCATGTTCGCCTTCTCCAGAGCTTATCAGGCCTAGGGCGGCTGCCCCAAAACCACG**GTGGGTACGGGGACGGCCCCC
CGGCCCCCCCGGGCACCCACCTCCCTCCCCCGGGTGCCCCTAAACGGGGAGGTGCGGGCGGGGGCTCGTCCCGCAGCCAGCTTTCAGC
TCCCCCCTGTCCCCCTCTTTTCCAG**GCCAGCCCTAAAGGATGCTGATCCGGGGCCAGCCCGGCCCCCCGAGCTTGCTGCCGCCCCCCC**
**AGCGCTGTGCAATGAAGGGAGGGGGCGTCCTGCAGGCGGCCCCCCCCCACCCCCCAAAACCCACGCCTAGGCAGTGTCCGCATGCAC**
**CAGTAAACCCCAGCTCTGCCTCT**GCTGGTCTCCGCTCTCATTCCCACTCGGGGTTGCTGGGGAGGACTGGGCTCCACGTCCCCTCTCCTG
TGGGTGCCCGGGGGGGCTCTGCCGAGGCTGTGACCCCCCCTGCACGCTGCCCCCGTGGGTCTGGCACCCTGGCAGGCTCAGGAGGGAT
GTGGGATGCACCGGGACGCAGCACAAAGCAGCGGGGACCTCGAGGACAGCCCCACACCTTTAATGCACAGCCCCATAACACCCCCCCGC
CCTGCAGCCCCCATCCCCACCGTGCCGGGGGGGTCGGGGACAGCTCCAAAATCCGCCAGACGTTTGGATGAGCTGCTCCTCTGCTGCTG
CGGCGGCGGTGGGGGGGACGGGGAGCCCGGGTACCCATGGGTGCCATGAGCTTGGGACCCCACGGAGCACAACGAGGTGGATAAAGG
AGCCGGAGCGCAGTGGGATTCGGGCACCGCAGCAGCCCGGAGGCGAGGTCGGCCCCGTGGCTCCTCGGGGGTGGCTGGAATTGGGAT
GGGGGCGCTCGGGGCTCCGGGACCAGGAGCCTTCAGAAGACGAAGGAGCCCGTGGGGTCCGTGCGGACGCTGAGCGCCCGCTCCGCC
TGGGCGATGGTGTCGTCGGCGCGCCGGCTGAGCTCGCGGCACTCCTGCAGCACCTCCCCAAACTGCTTGTACGCCTCCTCGATGATGGA
GCTGCGCCGGGGCGGCGGCGGCTCCCAAAAACTCGCCTGCACCCAAGGCTGGGCGGCGCGGGGAGGCGCGGGACCGGGACCGGCAC
CCGGCGAACCGTCCAGGTCGCGGCACAGCTGGAAGAGCTCGCTGCCCCGACCCGAAACCCGCTCGCCGTCGATGGCCTTGAGGCCGGG
CAGCGCCTCGGCCAGCGCGGCGCGGTAGGCGGCGGAGGCGGCGCAGACGGGGTTGCTGAGC

### GC Content Calculator

Selection: 1~4049 = 4049 nt

| GC% = 69.57% | A (13.93% 564) | C (40.08% 1623) | G (29.46% 1193) | T (16.47% 667) | Degenerate Bases (0.06% 2)

| 292 CpG / 4049 nt (7.212 CpG / 100 nt) | 332 GpC / 4049 nt (8.2 GpC / 100 nt) | CpG/GpC Ratio: 0.88

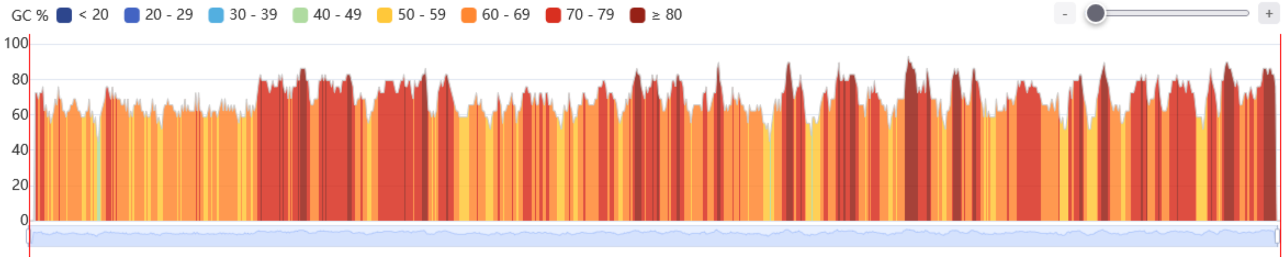

##### *RARRES2 gene in the female common duck Met4832 (2291bp)*

**CCCGTAACCCCCCCCCATGGGTGCGCCTCCTCCCGGGGGGCGGAGCGGGGCCGTTCGGGGCCGTTTGGGACCGGAGAAGAAGCAGC**
**GGCAGCGGTGGTGGCGGTGGCGGTGGTGGCGGCGATGGGGCGGCTGCTGCTGGCCCTCGCCGTGGGCTTGGTGGCCGTGGTGGCCG**
**GTAGCCAGCCCCCCCTGCAGCGGCGCGTGGTGCGGGAGGTGCTCGAGTACTTCCACGGCCGGGGCTCCGTGCACTTCCTCTTCAGGGA**
**GCAATCCCTCGAGGGGGTGCAAGAGCGG**GTGAGTGCCCCGCGGGTACCGTTACCGGCACCGGGGGGGGGGGACCCTACCCGTGACCC
GTGACCCCTGCGGGGGTCGTGGTGGGGAGCGCCGGGGGTTTGGGGGTGTCCCGGTGGTGCTGGCCGTGCCCGTTGGCACGGGGCAGG
GTGCGCCGGCGGGGTTCGGCTACTCATTAACCACGGCACCACCGGGAGTGGACTCGGGGACGCCGGGTCCCGGTGTCCCCGGGCAGGA
CGCGGTGTCCCAGTTCAGCTCCGTCCTGTCCAGTGTCCCAGTTAGGACACGGAGTCCCGGTTCAGCTCCGTCCCAACCCAGTGTCCCCAG
GCAGGGGTGTACCGGTTCGGCTCTATCCCATCCCAGTGTTCCCAGTTAGGACGCGGAGTCCCGGTTCAGCTCCGTCCCAGTGTTCCCAGT
TAGGACGCGGAGCCCCGGTTCAGCTCCGTCCAGTGTTCCCAGTTAGGACGCGGAGCCCCGGTTCGGCTCCGTCCCATCCCGGTGTCCCC
AGTTAGGACGCGGAGCCCCAGTTCGGCTCCGTCCCAACCCAGTGTCCCCAGGCAGGGGTGTACCGGTTCGGCTCTATCCCATCCCAGTG
TTCCCAGTTAGGACGCGGAGCCCCAGTTCAGCTCCGTCCAGTGTTCCCAGTTAGGACGTGGAGCCCCGGTTTGGCTCCGTCCCGTCCCAG
TGTCCCCAGTTAGGACGTGGAGCCCCGGTTCGGCTCCGTCCAGCCCGGTGTCCCCAGGCAGGGGTGTCCCAGTTCGGCCCCGTCCATCC
CAGTGTCCCCAGTTAGGACACAGAGCCCTGGTTCGGCTCCGTCCCATTCCCCCGGAGCTCCCCCCGGGCGCTGCCGGTGCTCACGGGGG
TTTGGGGCCGTAGGGACGCCCCCCTTGGAGCCGCTCGCCCCTCACGGGGCCTCGGGTTGATTTGGGGCTGGGTTTGCGCTCGGGGCCG
TTGTCCCTGCGCCCACGGGGACGGGGCAGCAGGAGGGGGCAGGGGGCAGCACAACTTTTCGGGTCCCTCCTGCTCCTTCCTCGCTACAC
CCAGGCGGATCCTGCCTCTCCTCACCCCGTGGGCACCCCAAAATATCCCCCCGTGCCCCCCGCGTCCCCCCTCCCCGCCTCTTATGGGG
TCGTTTCCCTCCCGCACCAG**CAAGACCCCTCGGGGACGTTCGTCCAGCTCCGCGTCAACCTGGTGCAGACCAACTGCAGGAAGAGGGC**
**GCAGAGGACGCACAACTGCAAGGCGGTGGAGAACCGG**GTGAGATTTATGGGTTTGGCCCCAAAAACGACCCCGTGAACCCCCCCCCCT
TTTTGGGTGGGCTTGGGGGGGGGGGGGGGGCAGCGCCGCTGACCCGTTGTGTCCCCAG**AGGCGGCCGGCCTGCCTGGCGTGCTACAA**
**GTTTGACACCAGCGATGTCCCCAAAGTGCTGGACAAGTCCCACAACTGCGCGCCCAGCCACCACCTGGCCGTCAAG**GTGAGCTATGGG
GGGGGGCTCCTGGGGGGGCTGCGGGGCGCTCATGGGGGTCCCGGAGGTGCCCCGGTGCCACCCCCCTCGCCCTCTGCCCCGCAG**GAG**
**ATAAAGCAGCGCGACGAGGCCGAGTGTAGGGCCGTGGAGGAGGCCGGCAAGGCGCTGGATGCCCTCTACCTGCCCGGCATGTTCGCC**
**TTCTCCAGAGCTTATCAGGCCTAGGGCGGCTGCCCCAAAACCACG**GTGGGTACGGGGACGGCCCCCCGGCCCCCCCGGGCACCCACCT
CCCTCCCCCGGGTGCCCCTAAACGGGGAGGTGCGGGCGGGGGCTCGTCCCGCAGCCAGCTTTCAGCTCCCCCCTGTCCCCCTCTTTTCC
AG**GCCAGCCCTAAAGGATGCTGATCCGGGGCCAGCCCGGCCCCCCGAGCTTGCTGCCGCCCCCCCAGCGCTGTGCAATGAAGGGAGG**
**GGGCGTCCTGCAGGCGGCCCCCCCCCACCCCCCAAAACCCACGCCTAGGCAGTGTCCGCATGCACCAGTAAACCCCAGCTCTGCCTCT**

### GC Content Calculator

Selection: 1~2291 = 2291 nt

| GC% = 70.19% | A (13.01% 298) | C (36.05% 826) | G (34.13% 782) | T (16.8% 385)

| 184 CpG / 2291 nt (8.031 CpG / 100 nt) | 208 GpC / 2291 nt (9.079 GpC / 100 nt) | CpG/GpC Ratio: 0.885

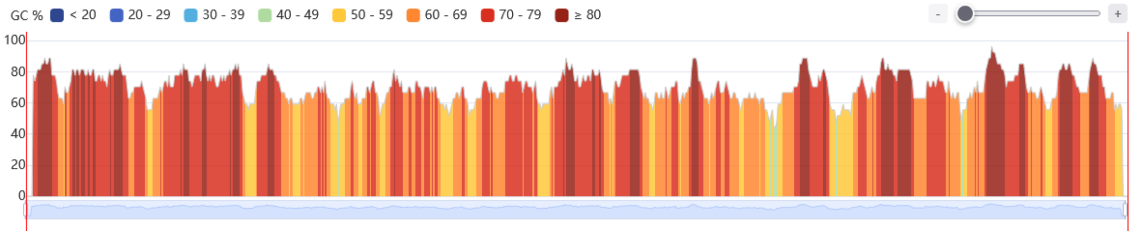

### Supplementary Material S7: *RARRES2* gene and its flanking sequences in the male Muscovy duck Met7301 (*Cairina moschata*)

This sequence is 2665 bp long and was called NanoSangerMet7301. The five exons are shown in blue letters. They are noted according to the ones described for *RARRES2* gene in *Aythya fuligula* in the NCBI database (see Supplementary Material 5). Positions of the Start and Stop codons are underlined and highlighted in red and green letters, respectively. The variants detected inside the coding sequence are highlighted in green (see Supplementary Table 4). Guanines following the consensus sequence $G_{(2-7)}$-$N_{(1-7)}$-$G_{(2-7)}$-$N_{(1-7)}$-$G_{(2-7)}$-$N_{(1-7)}$-$G_{(2-7)}$ and potentially involved in G4 structures are underlined. Stretches of cytosines and guanines are highlighted in yellow and grey, respectively. The GC content of the sequences is given as obtained from the GC content calculator from vectorBuilder.com (https://en.vectorbuilder.com/tool/gc-content-calculator.html)

#### *NanoSangerMet7301 (2665 bp)*

GGCGGGGCCGGGCCGGGCGGTACAGGGGGCGCCGGGCGGGGGGGCCACGCCCCCGTTAACCCCCGATACCCCCCGGTAACCCCCCC
GGTACCCCCCCAGTACCCCCCATTACTCCCCAGTACCCCCCAGTATCCCCCGTTATTCCCCTGTTACCCCCCAATACCCCCTGGGTACCCC
CCGTTATCCGCCGGTACCCCCTGGGTACCCCCCGGTACCCCTTGGTACCCCCGTTCCCCCCCCAGAACCCCCCGTTATTCCCCCGTTACC
CCCCAATACCCCCTGGGTACCCCCCGGTACCCCCAGTACCTCCCCATAACTCCCCGTTACGCCCCCATTACCCCCTGGTACCCCTTGGATA
CCCCCTGGTACCCCCCCATCCCCCCCATTACCCCCACTACCTATTCGGTACCCCCCGTTACCCCCCCGTTACCCCCTCTCTACCCCCCCAT
TACCCCCATTACCCCCTCACTACCCCCCCAATTACCCCCCGTTACCCCCCCTCGCCCCACGCCCCACCCCAAACCCTCTCCCTTCCCCCCC
TCCCCTCCCCATCCCCTCCCCGTTTCCCCGTGCCCGTCCCGTGCCCGCTGCCCTCTCGCTCCCAGCCCCCGCCGTGACCCCCCCCCCCC
CCCCCCCGGGGGCGCCTCCTCCCGGGGGGGCGGAGCGGGGCCGTCCGGCACCGGA**GCAGCGGCGGTGGCGGTGGCGGCGATGCGG**
**CTGCTGCTGCTGGCCCTCGCCGTGGGCTTGGTGGCCGTGGCGGCCGGTAGCCAGCCCCCGCTGCAGCGGCGCGTGGTGCGGGACGTG**
**CTGGAGTACTTCCACGGCCGGGGCAGCGTGCTCTTCCTCTTCAAGGAGCACTCCCTCGAGGGGGCCGTCGAGCGG**GTGAGTGCCCCGT
GGGTGCCGCCACCGGCACCGGGAGGGGGACCCCTGCCCGTGACCCCCGTGACCCCGCGGGGTTCGTGCGGGGAACCGTGGGGAACCG
CGGGCACGGAGGCGGCTGGGGGTTGGGGGTGCCCCGCGGTGCCCCGGTGGTGCTGGCCGTGCCCGTTGGCATGGGGCAGGGTGCGCT
GGCGGGGCTCGGCTACTCATTAACCACAGCACCACCGGGAGTGGACACCGGGGCCGCTGTCCCCGGGCAGGACGCGGTGTCCCGGTTC
GGCTCCGTCCCGTCCCAGTGTCCCCAGTTAGGACGCGGAGCCCCGGTTCGGCTCCGTCCCGTTCCCCCGGAGCTCCCCCCGGGCGCTG
CCGGTGCTCACGGGGGTTTGGGGGCCGTAGGGACGCCCCCCTTGGAGCCGCTCGCCCCTCACGGGGCCTCGGGTTGATTTGGGGCTGG
GTTTGCGCTCGGGGCCGTTGTCCCTGCGCCCACGGGGACGGGGGCAGCAGGAGGGGCAGGGGGCGGTGGGACGGGGCAGCACAAACT
TTTCGCGTCCCTCCTGATCCTTCCTCGCTGCACCCGGGCGCATCCTGCCTCTCCTCACCCCGTGGGCACCCCAAAATATCCCCCCAGCCA
GCCGCCCGTGCCCCCCGGTCCCCCCTCCCCGCTCCTCACGGGGCCGTTTCCCTCCCGCACCAG**CAAGACCCGTCGGGGACGTTCGTCC**
**AGCTCCGCATCAACCTCGTGCAGACCAACTGCAGGAAGAGGGCGCAGAGGACGCAGAACTGCAAGGCGCTGGAGAACCGG**GTGAGGC

GGGGGCCGTGCCCCCACAAACGGCCCCGTCAGCCCCTCTTCGGGGCCGGCTCGGGGCCAGGGGTGGGCTGGGGGCCGGGGGGCAGC
GCCGCTGACCCCGTTGCGTCCCCAG**AGGAGGCCGGCCTGCCTGGCGTGCTACAAGTTCGACAACAGCGATGTCCCCAAGGTGCTGGAC**
**AAGTACCACAACTGCGGGCCCAGCCACCACCTGGCCGTCAAG**GTGAGCCGTCCCTCGGGGGGTGGGGGGGGCACTCGCAGGCGTCCC
GGGGGGGCCGCGGTGCCAACCCCTCGCCCTCTGCCCCGCAGG**AGATAAAGCAGCGCGACGAGGCCGAGTGCAGGGCCGTGGAGGAG**
**GCCGGCAAGTCGATGGATGCCCTGTACCTGCCCGGCATGTTCGCCTTCTCCAGAGCTTATCAGGCCTAGGGCGGCCGCCCCCCG**CCCA
CGGTGGGTACGGGGACGGTCCCCGGGCACCCCCCTCCCCCGGGTGCCCGTGGTGGTGCGGGCGGGGGGCTCGCCCCTGCCAGCTCTC
AGCTCCCCCCCGTCCCCCTCTCTCTCCAGCCCAGCCGT**CGCCGCGTCCGCCAGCCCTGAAGGATGCTGATCCGGGGCCAGCCCGGCCC**
**CCCGAGCTTGCTGCCCCCCAGCGCTGCGCAATGAAGGGAGGGGGCGTCCTGCAGGTGCCCCCCCCCACGCCCCCCCCACGCCTAGGC**
**AGTGTCCGCATGCACCAGTAAACCCCAGCT**CTGCCTCTGCTGGTCTCCGCTCTCATTCCCACTCGGGGTTGCTGGGGTGGACTCTGCTCC
ATGTCCCCCCTCCTATGGGTGCCTGGGGGGGCTCTGCCGAGGCTGTCACCCCCCCCTGCACGCTGCCCCCAGCCCGGGGCACGCTCTG
CTCCGTGGGTCTGGCACCCTGGCAGGCTCAGGAGGGATGTGGGATGCACCGGGACGCAGCACAAAGCAGCGGGGACCTCGAGGAGAGC
AGCACGCCTTTACTGCACAGCCC

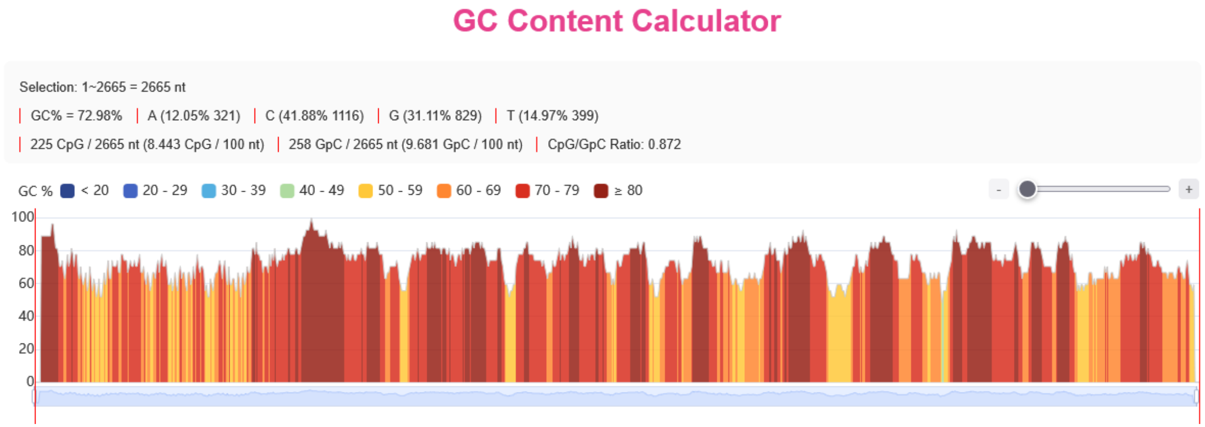

##### *RARRES2 gene in the male Muscovy duck Met7301 (1723 bp)*

**AGCAGCGGCGGTGGCGGTGGCGGCGATGCGGCTGCTGCTGCTGGCCCTCGCCGTGGGCTTGGTGGCCGTGGCGGCCGGTAGCCAGCC**
**CCCGCTGCAGCGGCGCGTGGTGCGGGACGTGCTGGAGTACTTCCACGGCCGGGGCAGCGTGCTCTTCCTCTTCAAGGAGCACTCCCTC**
**GAGGGGGCCGTCGAGCGG**GTGAGTGCCCCGTGGGTGCCGCCACCGGCACCGGGAGGGGGACCCCCTGCCCGTGACCCCCGTGACCCCG
CGGGGTTCGTGCGGGGAACCGTGGGGAACCGCGGGCACGGAGGCGGCTGGGGGTTGGGGGTGCCCCGCGGTGCCCCGGTGGTGCTG
GCCGTGCCCGTTGGCATGGGGCAGGGTGCGCTGGCGGGGCTCGGCTACTCATTAACCACAGCACCACCGGGAGTGGACACCGGGGCCG
CTGTCCCCGGGCAGGACGCGGTGTCCCGGTTCGGCTCCGTCCCGTCCCAGTGTCCCCAGTTAGGACGCGGAGCCCCGGTTCGGCTCCG
TCCCGTTCCCCCGGAGCTCCCCCCGGGCGCTGCCGGTGCTCACGGGGGTTTGGGGGCCGTAGGGACGCCCCCCTTGGAGCCGCTCGCC
CCTCACGGGGCCTCGGGTTGATTTGGGGCTGGGTTTGCGCTCGGGGCCGTTGTCCCTGCGCCCACGGGGACGGGGGCAGCAGGAGGG
GCAGGGGGCGGTGGGACGGGGCAGCACAAACTTTTCGCGTCCCTCCTGATCCTTCCTCGCTGCACCCGGGCGCATCCTGCCTCTCCTCA
CCCCGTGGGCACCCCAAAATATCCCCCCAGCCAGCCGCCCGTGCCCCCCGGTCCCCCCTCCCCGCTCCTCACGGGGCCGTTTCCCTCCC
GCACCAG**CAAGACCCGTCGGGGACGTTCGTCCAGCTCCGCATCAACCTCGTGCAGACCAACTGCAGGAAGAGGGCGCAGAGGACGCA**
**GAACTGCAAGGCGCTGGAGAACCGG**GTGAGGCGGGGGCCGTGCCCCCACAAACGGCCCCGTCAGCCCCTCTTCGGGGCCGGCTCGGG
GCCAGGGGTGGGCTGGGGGCCGGGGGGCAGCGCCGCTGACCCCGTTGCGTCCCCAG**AGGAGGCCGGCCTGCCTGGCGTGCTACAAGT**
**TCGACAACAGCGATGTCCCCAAGGTGCTGGACAAGTACCACAACTGCGGGCCCAGCCACCACCTGGCCGTCAAG**GTGAGCCGTCCCTC
GGGGGGTGGGGGGGGCACTCGCAGGCGTCCCGGGGGGGCCGCGGTGCCAACCCCTCGCCCTCTGCCCCGCAG**GAGATAAAGCAGCG**
**CGACGAGGCCGAGTGCAGGGCCGTGGAGGAGGCCGGCAAGTCGATGGATGCCCTGTACCTGCCCGGCATGTTCGCCTTCTCCAGAGC**
**TTATCAGGCCTAGGGCGGCCGCCCCCCGCCCACG**GTGGGTACGGGGACGGTCCCCGGGCACCCCCCTCCCCCGGGTGCCCGTGGTGG
TGCGGGCGGGGGGCTCGCCCCTGCCAGCTCTCAGCTCCCCCCCGTCCCCCTCTCTCTCCAGCCCA**GCCGTCGCCGCGTCCGCCAGCCC**
**TGAAGGATGCTGATCCGGGGCCAGCCCGGCCCCCCGAGCTTGCTGCCCCCCAGCGCTGCGCAATGAAGGGAGGGGGCGTCCTGCAGG**
**TGCCCCCCCCCACGCCCCCCCCACGCCTAGGCAGTGTCCGCATGCACCAGTAAACCCCAGCT**

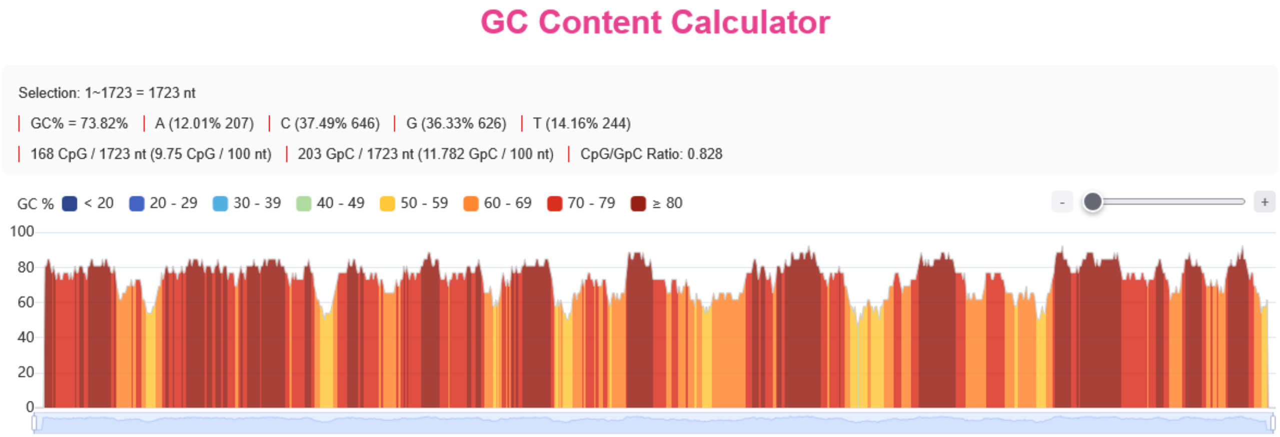


#### ***RARRES2 mRNA in the male Muscovy duck Met7301 (Cairina moschata)*** *(**710 bases**)*

AGCAGCGGCGGTGGCGGTGGCGGCG**ATG**CGGCTGCTGCTGCTGGCCCTCGCCGTGGGCTTGGTGGCCGTGGCGGCCGGTAGCCAGCC
CCCGCTGCAGCGGCGCGTGGTGCGGGACGTGCTGGAGTACTTCCACGGCCGGGGCAGCGTGCTCTTCCTCTTCAAGGAGCACTCCCTCG
AGGGGGCCGTCGAGCGGCAAGACCCGTCGGGGACGTTCGTCCAGCTCCGCATCAACCTCGTGCAGACCAACTGCAGGAAGAGGGCGCA
GAGGACGCAGAACTGCAAGGCGCTGGAGAACCGGAGGAGGCCGGCCTGCCTGGCGTGCTACAAGTTCGACAACAGCGATGTCCCCAAG
GTGCTGGACAAGTACCACAACTGCGGGCCCAGCCACCACCTGGCCGTCAAGGAGATAAAGCAGCGCGACGAGGCCGAGTGCAGGGCCG
TGGAGGAGGCCGGCAAGTCGATGGATGCCCTGTACCTGCCCGGCATGTTCGCCTTCTCCAGAGCTTATCAGGCC**TAG**GGCGGCCGCCCC
CCGCCCACGGCCGTCGCCGCGTCCGCCAGCCCTGAAGGATGCTGATCCGGGGCCAGCCCGGCCCCCCGAGCTTGCTGCCCCCCAGCGC
TGCGCAATGAAGGGAGGGGGCGTCCTGCAGGTGCCCCCCCCCACGCCCCCCCCACGCCTAGGCAGTGTCCGCATGCACCAGTAAACCC
CAGCT

#### ***Protein sequence in the male Muscovy duck Met7301 (Cairina moschata)***

MRLLLLALAVGLVAVAAGSQPPLQRRVVRDVLEYFHGRGSVLFLFKEHSLEGAVERQDPSGTFVQLRINLVQTNCRKRAQRTQNCKALENRRRP
ACLACYKFDNSDVPKVLDKYHNCGPSHHLAVKEIKQRDEAECRAVEEAGKSMDALYLPGMFAFSRAYQA

### Supplementary Material S8: NCBI datasets for the *RARRES2* gene in *Gallus gallus*

The data are from the NCBI database, visited on 2026-02-20, https://www.ncbi.nlm.nih.gov/gene/?term=Gallus+gallus+RARRES2. The five exons are shown in blue letters within the genomic sequences. Positions of the Start and Stop codons are indicated and highlighted in red and green, respectively. Guanines following the consensus sequence $G_{(2-7)}$-$N_{(1-7)}$-$G_{(2-7)}$-$N_{(1-7)}$-$G_{(2-7)}$-$N_{(1-7)}$-$G_{(2-7)}$ and potentially involved in G4 structures are underlined. Stretches of cytosines and guanines are highlighted in yellow and grey, respectively.The GC content of the sequences is given as obtained from the GC content calculator from vectorBuilder.com (https://en.vectorbuilder.com/tool/gc-content-calculator.html).

#### *Gallus gallus RARRES2 gene and its flanking sequences*

>NC_052533.1:445815-449549 *Gallus gallus* isolate bGalGal1 chromosome 2, bGalGal1.mat.broiler.GRCg7b, whole genome shotgun sequence

ATGAAGGATGCAAGCATTTCCCCAGCAGCAGGAGCGAGGCCTTGTGCTGTTCCTGGATTTCCCTGCTTGCTTTTTCTCCCCCTCAGAGAGC
AGAGGAGGGGTCCGTCAGGGGTTGGCACTGAGCTGCTCTGGAGGTATTTGGACAATGCTTGTCTGTGCATGGTGTAACTCCCGTGTTGCC
CTGTGTGGAGCCAGGGTTGCACTCAATGCTGGAGCCAGTGATGCTGCTGGGTCCCCACCTTGCCCTGTAAACCCTTCCCAATCCCCACAG
CCCCCCATGGGTGCTCTCTGATGAGTTTATGGCCTCGTACTGTGATGCCCCATCCCTGGAGGCATTCAGGGCCAGGCTGGATGTGGCTCT
GGGCAGCCTGGGCTGCTGGTTGGCGACCCTGCACATAGCAGGGGGTTGGAAATGGATGAGCATTGTGGGCCTTTGCAACCCAGGCCCTT
CTATGATTCTGCTGTGGTGCCCAACCTGCACACAGTGCTGGAAGGAAGCACTGCTGCCTCGGAAACAAACCCAGCCCTTTCAGTCCAGAAA
AACTCTATGGAAAGCAGCCAAAAGCAGAGAAAAACTGTGAGCCATGGGTGTGCTTGGAATGGCAGAACCCAGAAAGTGCCCCAGGAGTGC
CAGCCCTGCGCACTGCTGCTTGCAGGGCTCCTGGGGGTGGGGGGCTTTGGGCTGTTGTTTACCATCCCATCCCCGCCGTGGGGCTCGGG
ATGGGGGCCCCCAGCAGCCCCAGAGCCATCGCTGCTCTGCTGCCTGAGGACAGATCTCTGCTCTGCCTCTGCTCCCTTTCACCTCTCCCC
ACCGGGCTTTGCTGTGCTGGGGATGGAGCTGCCGATGCCGACGAGGTCAAGGCTGCCGCCATCCATCCCCATGCGCCTCCGGCCACCAC
TGTGGCCCCTCCTCTGTGGGGGCTGTGCACGGCTGTCCGGCGGGCGGAAAGGGGCAGTTCCCAGGAAATTGGTTAATGAGAGACCAAAA
TCAACAAGCAGT**AGTGGGCAGCAGGCTGGCCGGGCCGCGCAGTGGGGATGAAGCTGCTGCTGGGCATCGCCGTGGCCGTGCTGGCGT**
**TGGCAGACGCCGGGCAGAGCCCTCTGCAGCGGCGCGTGGTGAAGGATGTGCTGGACTACTTCCACAGCCGCAGCAACGTCCAGTTCCT**
**CTTTAGGGAGCAGTCGGTGGAAGGGGCCGTCGAGAGA**GTGAGTGCTGGGGGGGGGCACGGGGACCCCCGTCTTGCTCCAGGGTGGCT
GTGGAATTGTGTGGGGTGAGGGGCACGCTGTCACCGAATGGGGGCACAGTGGGTGGCGTGGTGTCACTGCTGGGGATGCAGAGCACCA
CGGGTCCCCCTGGGCCAGCACGGTGGTGCCAGCTGGCACGGCATGGGGCTCAGCTACTCATTAACCATAGTGTGGGTAGGACTGAACAG
TGGCCGGTGCCCTGCTGTCCCCTGGCAGGACACGGCGTCCCGTTCCTGTCCCCTCCCCAGCAGGGAGCTGGGGACTGTGGGGTGGGTTT
ATACTGAGAGCTGGGGGCCTCGCTGCAGAGCCTGGGGTTGCTTTTTGGGGCTGGAGTCACTTTTTGGGGCTGGAGTCCCTCTATTCCTAC

TCCTGGTCCTGCTGGCACTCTGGGGCTGGGTTTGGTGCCATCTTGTCCTTGCCCATCCCAAGGCACTGCAGCAGCTCCTCGCTCCGTGCG
GACACCGATAATCCTGCGATCAGCCCTGGTGAGCCGGGCACGGCCCCCAGCCCATCCCCCCACACCTCTCATGGGACATTTCCCCTGCG
CCAG**GTGGACTCATCGGGGACGTTCGTCCAGCTGCACCTTAACCTCGCACAGACGGCATGCAGGAAGCAGGCACAGAGGAAACAGAA**
**CTGCAGGATCATGGAGAACAGG**GTGAGGTGGGGGCTGCGCCCCCCGAGCCAGCACCCCATCCCCAGACATAGGGACAGGGTGGTCTCA
CCCCTTCTCCCTCCCTCCTGCCCCCGGTTGCTGTGCGCCCGTCCTCTCCAGCAGGGCTGATGGTGCTGGGGGTGATGAGACACGGCCATG
CCTGGCTCCAGGGGTGTGGGGGACGTCCCCGGGGCTGGTGGTGGGGGCCGGATGCTGGGACTGGTGGTGATGGCCGCGTTGCCTTTGC
AG**AGGAAGCCAGTCTGCTTGGCCTGCTACAAGTTTGACAGCAGCGATGTCCCCAAGGTGCTGGACAAGTACTACAACTGTGGCCCCAG**
**CCACCACCTGGCCATGAAG**GTGAGCTGTCCCCGGGGGGGGCTCAGCTCTAAGAGGTGCTCTGGGAGCTGGCACGTCCCACAGTGGTGC
CAGCGTCTGTGCTCTGCCCTGCAG**GACATCAAGCACCGTGACGAGGCTGAGTGCAGGGCTGTGGAGGAGGCCGGCAAGATGAGTGAT**
**GTCCTCTATCTGCCAGGCATGTTTGCTTTCTCCAAGGGGCTGCCAGCCTAGGTGCCCACACACA**GTAAGTCGCACCTGGGATGATCTTCT
GGGGTGAGCATGGGGAGCTGCAGGCAATGGATTCCTCCTGCAAACAGCCCTCAG**CACCCCCTGTCCCCTCTCCGCAGTCCAGCGGCCGC**
**TGCATCCCCAGCCCAGGAGGAGGATGCTGGCCTGGGGCCCCCCAACCCCCAGCTTGCTGCCCCCCAGCGCTGTGCAGTGAAGGGAAG**
**GTCGTCCCGCAGTGCCCCCCGGCTCCTGGCAGTGTCTGCATGCACCATTAAACCCCAGCTCTGCCTCTG**TTTCTCTGCTTCATTCTCACC
CAGGATCCCTGTGCGCAGGGCAACGGGGTGGGCTCCAACCGCCCTTCTGTGCCACCCCCAGCCCGAGCCACGCTCCACTCTGTGGGCAC
ACTGGTGGGCTCAGGAGGAGGGATGGGGATGTGCAGGGGCTCAGCACAAAGCATCAAAGACCTCAGGGATGGCACATTTACTGCACAGC
TGCTCTCCGGCAGCAGGACCCTGTGACCCCCCTCGGTCCCCACACGCCACCCTCAGGTCCGCAGCCCTCTTTGCAGCACGGTTGCTTGG
GTCAGTTCCAAAACCTGCGAGTGTTGGTGCGAGGGCAGGAGTCCATTGCCACATCCCAGGTCCCCACGGAGCCCCCGAGCCGGGAACCC
CCAGGGGTCCGCCGTGCACACACGGGGATGGGGCCGGAGCGGAGCGGGGCGGAGCAGAACAGCCGCCTCGGTGGCTTTGGGTTGATC
AGAAGACGTAGGATCCGGGGTCGGCGCGCCCGCTCAGCGCCCGCTCAGCCTGCGCAATGGTGTCGTCGGCACGCCGGCCCAACTCGCG
GCACTCCCGCAGCGCCTCGCCGAACTGCCGGTACGCCTCCTCCACGATGGAGCTGCGGCGCAGCGGCGGCGGCTCCCAGAAGCCCGCC
TGCACCCAGGGCTGAGCGGCGCGCGGCGCTGCGGGGCCGGGGCCGTGTCCCAGCGAGCTGTCGAGGTCCTGGCACAGCTGGAAGAGC
TCGCTGCCGCGCCCCGACACGCGCTCGCCGTCGATGTCCCGCAGGCCGGGCAGCAGCTCGGGCAGCGCGGCGCGGTAGGCGGCGGTG
GCACACACGGGGTTGCTGAGCTGGCCCAGCGCGTCGCGCAGCCGCAGGCTCTCCAAACGCCGCAGGCCGGCCAGGCAGCGCAGCTGCT
GCAGGCTGCTCACCTGGTTGCCCGCCAGGTTGAGGCTCTGCAGGCTCTCGCAGGAGCTCAGCGGCTCCAGGCTGGAGATGCGGTTGCGC
GAGAGGTTG

### GC Content Calculator

Selection: 1~3735 = 3735 nt

| GC% = 65.09% | A (16.31% 609) | C (31.67% 1183) | G (33.41% 1248) | T (18.61% 695)

| 187 CpG / 3735 nt (5.007 CpG / 100 nt) | 423 GpC / 3735 nt (11.325 GpC / 100 nt) | CpG/GpC Ratio: 0.442

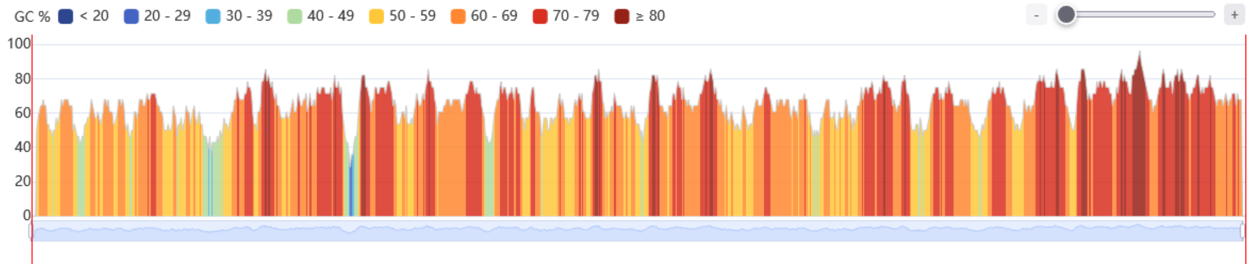

#### *Gallus gallus RARRES2 gene (1735 bp)*

**AGTGGGCAGCAGGCTGGCCGGGCCGCGCAGTGGGGATGAAGCTGCTGCTGGGCATCGCCGTGGCCGTGCTGGCGTTGGCAGACGCCG**
**GGCAGAGCCCTCTGCAGCGGCGCGTGGTGAAGGATGTGCTGGACTACTTCCACAGCCGCAGCAACGTCCAGTTCCTCTTTAGGGAGCA**
**GTCGGTGGAAGGGGCCGTCGAGAGA**GTGAGTGCTGGGGGGGGGCACGGGGACCCCCGTCTTGCTCCAGGGTGGCTGTGGAATTGTGT
GGGGTGAGGGGCACGCTGTCACCGAATGGGGGCACAGTGGGTGGCGTGGTGTCACTGCTGGGGATGCAGAGCACCACGGGTCCCCCTG
GGCCAGCACGGTGGTGCCAGCTGGCACGGCATGGGGCTCAGCTACTCATTAACCATAGTGTGGGTAGGACTGAACAGTGGCCGGTGCCC
TGCTGTCCCCTGGCAGGACACGGCGTCCCGTTCCTGTCCCCTCCCCAGCAGGGAGCTGGGGACTGTGGGGTGGGTTTATACTGAGAGCT
GGGGGCCTCGCTGCAGAGCCTGGGGTTGCTTTTTGGGGCTGGAGTCACTTTTTGGGGCTGGAGTCCCTCTATTCCTACTCCTGGTCCTGC
TGGCACTCTGGGGCTGGGTTTGGTGCCATCTTGTCCTTGCCCATCCCAAGGCACTGCAGCAGCTCCTCGCTCCGTGCGGACACCGATAAT
CCTGCGATCAGCCCTGGTGAGCCGGGCACGGCCCCCAGCCCATCCCCCCACACCTCTCATGGGACATTTCCCCTGCGCCAG**GTGGACTC**
**ATCGGGGACGTTCGTCCAGCTGCACCTTAACCTCGCACAGACGGCATGCAGGAAGCAGGCACAGAGGAAACAGAACTGCAGGATCAT**
**GGAGAACAGG**GTGAGGTGGGGGCTGCGCCCCCCGAGCCAGCACCCCATCCCCAGACATAGGGACAGGGTGGTCTCACCCCTTCTCCCT
CCCTCCTGCCCCGGTTGCTGTGCGCCCGTCCTCTCCAGCAGGGCTGATGGTGCTGGGGGTGATGAGACACGGCCATGCCTGGCTCCAGG
GGTGTGGGGGACGTCCCCGGGGCTGGTGGTGGGGGCCGGATGCTGGGACTGGTGGTGATGGCCGCGTTGCCTTTGCAG**AGGAAGCCA**
**GTCTGCTTGGCCTGCTACAAGTTTGACAGCAGCGATGTCCCCAAGGTGCTGGACAAGTACTACAACTGTGGCCCCAGCCACCACCTGGC**
**CATGAAG**GTGAGCTGTCCCCGGGGGGGGCTCAGCTCTAAGAGGTGCTCTGGGAGCTGGCACGTCCCACAGTGGTGCCAGCGTCTGTGCT
CTGCCCTGCAG**GACATCAAGCACCGTGACGAGGCTGAGTGCAGGGCTGTGGAGGAGGCCGGCAAGATGAGTGATGTCCTCTATCTGCC**
**AGGCATGTTTGCTTTCTCCAAGGGGCTGCCAGCCTAGGTGCCCACACACA**GTAAGTCGCACCTGGGATGATCTTCTGGGGTGAGCATGG
GGAGCTGCAGGCAATGGATTCCTCCTGCAAACAGCCCTCAG**CACCCCCTGTCCCCTCTCCGCAGTCCAGCGGCCGCTGCATCCCCAGCC**
**CAGGAGGAGGATGCTGGCCTGGGGCCCCCCAACCCCCAGCTTGCTGCCCCCCAGCGCTGTGCAGTGAAGGGAAGGTCGTCCCGCAGT**
**GCCCCCCGGCTCCTGGCAGTGTCTGCATGCACCATTAAACCCCAGCTCTGCCTCTG**

### GC Content Calculator

Selection: 1~1735 = 1735 nt

| GC% = 65.01% | A (15.91% 276) | C (30.72% 533) | G (34.29% 595) | T (19.08% 331)

| 69 CpG / 1735 nt (3.977 CpG / 100 nt) | 177 GpC / 1735 nt (10.202 GpC / 100 nt) | CpG/GpC Ratio: 0.39

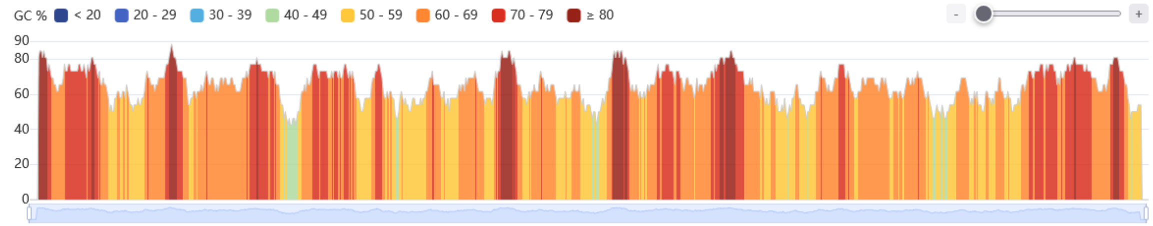

#### *Gallus gallus RARRES2 mRNAs*

>NM_001277476.2 RARRES2 [organism=Gallus gallus] [GeneID=420366] [transcript=1] (**728 bases**)

AGTGGGCAGCAGGCTGGCCGGGCCGCGCAGTGGGG**ATG**AAGCTGCTGCTGGGCATCGCCGTGGCCGTGCTGGCGTTGGCAGACGCCG
GGCAGAGCCCTCTGCAGCGGCGCGTGGTGAAGGATGTGCTGGACTACTTCCACAGCCGCAGCAACGTCCAGTTCCTCTTTAGGGAGCAG
TCGGTGGAAGGGGCCGTCGAGAGAGTGGACTCATCGGGGACGTTCGTCCAGCTGCACCTTAACCTCGCACAGACGGCATGCAGGAAGCA
GGCACAGAGGAAACAGAACTGCAGGATCATGGAGAACAGGAGGAAGCCAGTCTGCTTGGCCTGCTACAAGTTTGACAGCAGCGATGTCCC
CAAGGTGCTGGACAAGTACTACAACTGTGGCCCCAGCCACCACCTGGCCATGAAGGACATCAAGCACCGTGACGAGGCTGAGTGCAGGG
CTGTGGAGGAGGCCGGCAAGATGAGTGATGTCCTCTATCTGCCAGGCATGTTTGCTTTCTCCAAGGGGCTGCCAGCC**TAG**GTGCCCACAC
ACACACCCCCTGTCCCCTCTCCGCAGTCCAGCGGCCGCTGCATCCCCAGCCCAGGAGGAGGATGCTGGCCTGGGGCCCCCCAACCCCCA
GCTTGCTGCCCCCCAGCGCTGTGCAGTGAAGGGAAGGTCGTCCCGCAGTGCCCCCCGGCTCCTGGCAGTGTCTGCATGCACCATTAAAC
CCCAGCTCTGCCTCTG

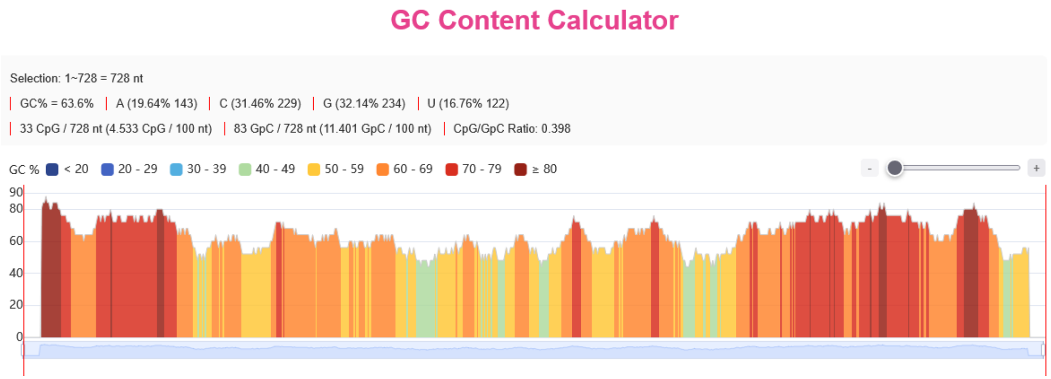

>NM_001277477.2 RARRES2 [organism=Gallus gallus] [GeneID=420366] [transcript=2] (**705 bases**)

AGTGGGCAGCAGGCTGGCCGGGCCGCGCAGTGGGG**ATG**AAGCTGCTGCTGGGCATCGCCGTGGCCGTGCTGGCGTTGGCAGACGCCG
GGCAGAGCCCTCTGCAGCGGCGCGTGGTGAAGGATGTGCTGGACTACTTCCACAGCCGCAGCAACGTCCAGTTCCTCTTTAGGGAGCAG
TCGGTGGAAGGGGCCGTCGAGAGAGTGGACTCATCGGGGACGTTCGTCCAGCTGCACCTTAACCTCGCACAGACGGCATGCAGGAAGCA
GGCACAGAGGAAACAGAACTGCAGGATCATGGAGAACAGGAGGAAGCCAGTCTGCTTGGCCTGCTACAAGTTTGACAGCAGCGATGTCCC
CAAGGTGCTGGACAAGTACTACAACTGTGGCCCCAGCCACCACCTGGCCATGAAGGACATCAAGCACCGTGACGAGGCTGAGTGCAGGG
CTGTGGAGGAGGCCGGCAAGATGAGTGATGTCCTCTATCTGCCAGGCATGTTTGCTTTCTCCAAGGGGCTGCCAGCC**TAG**GTGCCCACAC
ACATCCAGCGGCCGCTGCATCCCCAGCCCAGGAGGAGGATGCTGGCCTGGGGCCCCCCAACCCCCAGCTTGCTGCCCCCCAGCGCTGT
GCAGTGAAGGGAAGGTCGTCCCGCAGTGCCCCCCGGCTCCTGGCAGTGTCTGCATGCACCATTAAACCCCAGCTCTGCCTCTG

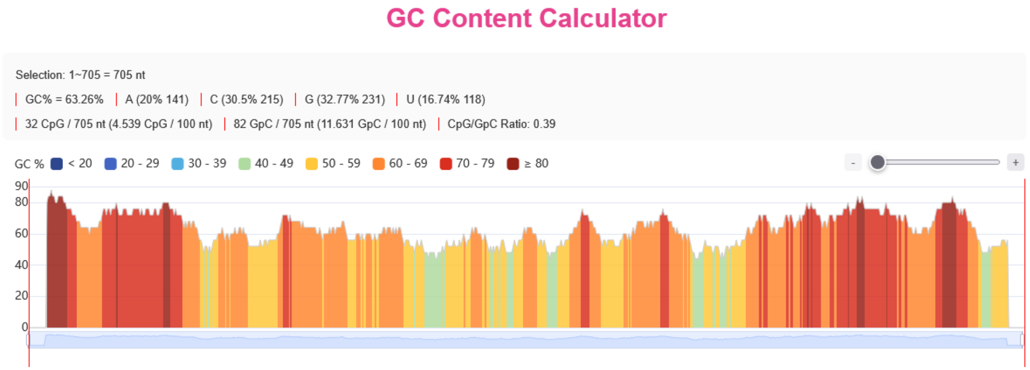

***Additional data***

>NP_001264405.1 RARRES2 [organism=Gallus gallus] [GeneID=420366] (**162 aa)**

MKLLLGIAVAVLALADAGQSPLQRRVVKDVLDYFHSRSNVQFLFREQSVEGAVERVDSSGTFVQLHLNLAQTACRKQAQRKQNCRIMENRRKPV
CLACYKFDSSDVPKVLDKYYNCGPSHHLAMKDIKHRDEAECRAVEEAGKMSDVLYLPGMFAFSKGLPA

>NP_001264406.1 RARRES2 [organism=Gallus gallus] [GeneID=420366] (**162 aa)**

MKLLLGIAVAVLALADAGQSPLQRRVVKDVLDYFHSRSNVQFLFREQSVEGAVERVDSSGTFVQLHLNLAQTACRKQAQRKQNCRIMENRRKPV
CLACYKFDSSDVPKVLDKYYNCGPSHHLAMKDIKHRDEAECRAVEEAGKMSDVLYLPGMFAFSKGLPA

>ref|NM_001277476.2|:1-200 Gallus gallus retinoic acid receptor responder (tazarotene induced) 2 (RARRES2), transcript variant 1, **EXON1**

AGTGGGCAGCAGGCTGGCCGGGCCGCGCAGTGGGG**ATG**AAGCTGCTGCTGGGCATCGCCGTGGCCGTGCTGGCGTTGGCAGACGCCG
GGCAGAGCCCTCTGCAGCGGCGCGTGGTGAAGGATGTGCTGGACTACTTCCACAGCCGCAGCAACGTCCAGTTCCTCTTTAGGGAGCAG
TCGGTGGAAGGGGCCGTCGAGAGA

>ref|NM_001277476.2|:201-305 Gallus gallus retinoic acid receptor responder (tazarotene induced) 2 (RARRES2), transcript variant 1, **EXON2**

GTGGACTCATCGGGGACGTTCGTCCAGCTGCACCTTAACCTCGCACAGACGGCATGCAGGAAGCAGGCACAGAGGAAACAGAACTGCAG
GATCATGGAGAACAGG

>ref|NM_001277476.2|:306-410 Gallus gallus retinoic acid receptor responder (tazarotene induced) 2 (RARRES2), transcript variant 1, **EXON3**

AGGAAGCCAGTCTGCTTGGCCTGCTACAAGTTTGACAGCAGCGATGTCCCCAAGGTGCTGGACAAGTACTACAACTGTGGCCCCAGCCAC
CACCTGGCCATGAAG

>ref|NM_001277476.2|:411-537 Gallus gallus retinoic acid receptor responder (tazarotene induced) 2 (RARRES2), transcript variant 1, **EXON4**

GACATCAAGCACCGTGACGAGGCTGAGTGCAGGGCTGTGGAGGAGGCCGGCAAGATGAGTGATGTCCTCTATCTGCCAGGCATGTTTGCT
TTCTCCAAGGGGCTGCCAGCC**TAG**GTGCCCACACACA

>ref|NM_001277476.2|:538-728 Gallus gallus retinoic acid receptor responder (tazarotene induced) 2 (RARRES2), transcript variant 1, **EXON5**

CACCCCCTGTCCCCTCTCCGCAGTCCAGCGGCCGCTGCATCCCCAGCCCAGGAGGAGGATGCTGGCCTGGGGCCCCCCAACCCCCAGC
TTGCTGCCCCCCAGCGCTGTGCAGTGAAGGGAAGGTCGTCCCGCAGTGCCCCCCGGCTCCTGGCAGTGTCTGCATGCACCATTAAACCC
CAGCTCTGCCTCTG

### Supplementary Material S9: *RARRES2* mRNA and protein sequences in four avian species; *Gallus gallus*, *Anas platyrhynchos*, *Aythya fuligula*, and *Cairina moschata*

Positions of the Start and Stop codons are underlined and highlighted in red and green, respectively. In *Anas platyrhynchos,* the predicted initiation codon annotated in the NCBI database is in orange letters whereas the one used for mRNA and protein comparisons is underlined and in red letters.

>NM_001277477.2 RARRES2 [organism=Gallus gallus] [GeneID=420366] [transcript=2]

AGTGGGCAGCAGGCTGGCCGGGCCGCGCAGTGGGG**ATG**AAGCTGCTGCTGGGCATCGCCGTGGCCGTGCTGGCGTTGGCAGACGCCG
GGCAGAGCCCTCTGCAGCGGCGCGTGGTGAAGGATGTGCTGGACTACTTCCACAGCCGCAGCAACGTCCAGTTCCTCTTTAGGGAGCAG
TCGGTGGAAGGGGCCGTCGAGAGAGTGGACTCATCGGGGACGTTCGTCCAGCTGCACCTTAACCTCGCACAGACGGCATGCAGGAAGCA
GGCACAGAGGAAACAGAACTGCAGGATCATGGAGAACAGGAGGAAGCCAGTCTGCTTGGCCTGCTACAAGTTTGACAGCAGCGATGTCCC
CAAGGTGCTGGACAAGTACTACAACTGTGGCCCCAGCCACCACCTGGCCATGAAGGACATCAAGCACCGTGACGAGGCTGAGTGCAGGG
CTGTGGAGGAGGCCGGCAAGATGAGTGATGTCCTCTATCTGCCAGGCATGTTTGCTTTCTCCAAGGGGCTGCCAGCC**TAG**GTGCCCACAC
ACATCCAGCGGCCGCTGCATCCCCAGCCCAGGAGGAGGATGCTGGCCTGGGGCCCCCCAACCCCCAGCTTGCTGCCCCCCAGCGCTGT
GCAGTGAAGGGAAGGTCGTCCCGCAGTGCCCCCCGGCTCCTGGCAGTGTCTGCATGCACCATTAAACCCCAGCTCTGCCTCTG

>ref|XM_038174501.2|:1-808 PREDICTED: *Anas platyrhynchos* retinoic acid receptor responder 2 (RARRES2), mRNA

CCCGTAACCCCCCCC**ATG**GGTGCGCCTCCTCCCGGGGGGGCGGAGCGGGGCCGTTCGGGGCCGTTTGGGACCGGAGAAGAAGCAGCG
GCAGCGGTGGTGGCGGTGGCGGTGGTGGCGGCG**ATG**GGGCGGCTGCTGCTGGCCCTCGCCGTGGGCTTGGTGGCCGTGGTGGCCGGT
AGCCAGCCCCCCCTGCAGCGGCGCGTGGTGCGGGAGGTGCTCGAGTACTTCCACGGCCGGGGCTCCGTGCACTTCCTCTTCAGGGAGC
AATCCCTCGAGGGGGTGCAAGAGCGGCAAGACCCCTCGGGGACGTTCGTCCAGCTCCGCGTCAACCTGGTGCAGACCAACTGCAGGAAG
AGGGCGCAGAGGACGCACAACTGCAAGGCGGTGGAGAACCGGAGGCGGCCGGCCTGCCTGGCGTGCTACAAGTTTGACACCAGCGATG
TCCCCAAAGTGCTGGACAAGTACCACAACTGCGCGCCCAGCCACCACCTGGCCGTCAAGGAGATAAAGCAGCGCGACGAGGCCGAGTGT
AGGGCCGTGGAGGAGGCCGGCAAGGCGCTGGATGCCCTCTACCTGCCCGGCATGTTCGCCTTCTCCAGAGCTTATCAAGCC**TAG**GGCGG
CTGCCCCAAAACCACGGCCAGCCCTAAAGGATGCTGATCCGGGGCCAGCCCGGCCCCCCGAGCTTGCTGCCGCCCCCCCAGCGCTGTG
CAATGAAGGGAGGGGGCGTCCTGCAGGCGGCCCCCCCCCCCACCCCAAAACCCCCACGCCTAGGCAGTGTCCGCACGCACCAGTAAAC
CCCAGCTCTGCCTCT

>ref|XM_032183403.1|:1-719 PREDICTED: *Aythya fuligula* retinoic acid receptor responder 2 (RARRES2), mRNA

AGCAGCGGTGGTGGCGGTGGCGGTGGCGGCG**ATG**GGGCGGCTGCTGCTGGCCCTGGCCGTGGGCTTGGTGGCCGTGGCGGCCGCTAG
CCAGCCCCCGCTGCAGCGGCGCGTGGTGCGGGAGGTGCTCGAGTACTTCCACGGCCGGGGGAACGTGCTCTTCCTCTTCAGGGAGCAAT
CCCTCGAGGGGGTGCTCGAGCGGCAAGACCCTTCGGGGACGTTCATCCAGCTCCGCGTCAACCTCGTGCAGACCAACTGCAGGAAGAGG
GCGCAGAGGACGCAGAACTGCAAGGCGGTGGAGAACCGGAGGAGGCCGGCCTGCCTGGCGTGCTACAAGTTTGACAACAGCGATGTCC
CCAAGGTGCTGGACAAGTACCACAACTGCGCGCCCAGCCACCACCTGGCCGTCAAGGAGATAAAGCAGCGCGACGAGGCCGAGTGCAGG
GCCGTGGAGGAGGCCGGCAAGTCGACGGATGCGCTCTACCTGCCCGGCATGTTCGCCTTCTCCAGAGCCTACCAGGCC**TAG**GGCGGCC
GCCCCCCCGGCCACGGCGCCGCGTCCGCCAGCCCTAAAGGATGCTGATCCGGGGCCAGCCCGGCCCCCCGAGCTTGCTGCCCCCCAGC
GCTGTGCAATGAAGGGAGGGGGCGTCCTGCAGGCGGCCCCCACCCCCCCACACACCCCCCCACGCCTAGGCAGTGTCCACATGCACCA
GTAAACCCCAGCT

**_RARRES2_ mRNA in the male Muscovy duck Met7301 (_Cairina moschata_)**

AGCAGCGGCGGTGGCGGTGGCGGCG**ATG**CGGCTGCTGCTGCTGGCCCTCGCCGTGGGCTTGGTGGCCGTGGCGGCCGGTAGCCAGCC
CCCGCTGCAGCGGCGCGTGGTGCGGGACGTGCTGGAGTACTTCCACGGCCGGGGCAGCGTGCTCTTCCTCTTCAAGGAGCACTCCCTCG
AGGGGGCCGTCGAGCGGCAAGACCCGTCGGGGACGTTCGTCCAGCTCCGCATCAACCTCGTGCAGACCAACTGCAGGAAGAGGGCGCA
GAGGACGCAGAACTGCAAGGCGCTGGAGAACCGGAGGAGGCCGGCCTGCCTGGCGTGCTACAAGTTCGACAACAGCGATGTCCCCAAG
GTGCTGGACAAGTACCACAACTGCGGGCCCAGCCACCACCTGGCCGTCAAGGAGATAAAGCAGCGCGACGAGGCCGAGTGCAGGGCCG
TGGAGGAGGCCGGCAAGTCGATGGATGCCCTGTACCTGCCCGGCATGTTCGCCTTCTCCAGAGCTTATCAGGCC**TAG**GGCGGCCGCCCC
CCGCCCACGGCCGTCGCCGCGTCCGCCAGCCCTGAAGGATGCTGATCCGGGGCCAGCCCGGCCCCCCGAGCTTGCTGCCCCCCAGCGC
TGCGCAATGAAGGGAGGGGGCGTCCTGCAGGTGCCCCCCCCCACGCCCCCCCCACGCCTAGGCAGTGTCCGCATGCACCAGTAAACCC
CAGCT

>NP_001264405.1 RARRES2 [organism=Gallus gallus] [GeneID=420366] (**162 aa)**

MKLLLGIAVAVLALADAGQSPLQRRVVKDVLDYFHSRSNVQFLFREQSVEGAVERVDSSGTFVQLHLNLAQTACRKQAQRKQNCRIMENRRKPV
CLACYKFDSSDVPKVLDKYYNCGPSHHLAMKDIKHRDEAECRAVEEAGKMSDVLYLPGMFAFSKGLPA

>ref|XP_038030429.2|:1-198 retinoic acid receptor responder protein 2 [*Anas platyrhynchos*] (**198 aa**)

MGAPPPGGAERGRSGPFGTGEEAAAAVVAVAVVAAMGRLLLALAVGLVAVVAGSQPPLQRRVVREVLEYFHGRGSVHFLFREQSLEGVQERQ
DPSGTFVQLRVNLVQTNCRKRAQRTHNCKAVENRRRPACLACYKFDTSDVPKVLDKYHNCAPSHHLAVKEIKQRDEAECRAVEEAGKALDALYL
PGMFAFSRAYQA

>ref|XP_032039294.1|:1-163 retinoic acid receptor responder protein 2 [*Aythya fuligula*] (**163 aa**)

MGRLLLALAVGLVAVAAASQPPLQRRVVREVLEYFHGRGNVLFLFREQSLEGVLERQDPSGTFIQLRVNLVQTNCRKRAQRTQNCKAVENRRRP
ACLACYKFDNSDVPKVLDKYHNCAPSHHLAVKEIKQRDEAECRAVEEAGKSTDALYLPGMFAFSRAYQA

**Protein sequence in the male Muscovy duck Met7301 (*Cairina moschata*)** (**163 aa**)

MRLLLLALAVGLVAVAAGSQPPLQRRVVRDVLEYFHGRGSVLFLFKEHSLEGAVERQDPSGTFVQLRINLVQTNCRKRAQRTQNCKALENRRRP
ACLACYKFDNSDVPKVLDKYHNCGPSHHLAVKEIKQRDEAECRAVEEAGKSMDALYLPGMFAFSRAYQA

### Supplementary Material S10: Presence of a long sequence containing repeated cytosine stretches in the region upstream of the *RARRES2* gene, observed in ducks and absent in chicken

For each of the four species, Exon 1 is shown in blue letters and the Start codon (ATG) is underlined and highlighted in red. Stretches of cytosines and guanines are highlighted in yellow and grey, respectively.

>ref|NC_052533.1|:445498-447034 ***Gallus gallus*** isolate bGalGal1 chromosome 2, bGalGal1.mat.broiler.GRCg7b, whole genome shotgun sequence

CTTATACCCCATATATTATTAGGCATCGATGCTGTTCCATCATTAGCCCCCAAGCTATGGGACCAAGGGACGGGAACTCCTGACCTGGATA
GAAGTACCTGAGGGTACACATACAGAGAGTTGGCTAAAGATCAGTCCTTGGCTGATGATGCCATGAGGTCCCCGTCAGCCTCCTCTTCTCT
GGGTCGAGATTTTATAAAGACTTGCTTTAAAAAAAGGTTTGCCTGACTTATTTCTATCACATCAGCAGTTAAAATAAGTCAGCCCATTTGTTTC
CTTACAGTCCAGCTGTGTGCACAGTGGCATGCTTCTCCGGGATGAAGGATGCAAGCATTTCCCCAGCAGCAGGAGCGAGGCCTTGTGCTG
TTCCTGGATTTCCCTGCTTGCTTTTTCTCCCCCTCAGAGAGCAGAGGAGGGGTCCGTCAGGGGTTGGCACTGAGCTGCTCTGGAGGTATTT
GGACAATGCTTGTCTGTGCATGGTGTAACTCCCGTGTTGCCCTGTGTGGAGCCAGGGTTGCACTCAATGCTGGAGCCAGTGATGCTGCTG
GGTCCCCACCTTGCCCTGTAAACCCTTCCCAATCCCCACAGCCCCCCATGGGTGCTCTCTGATGAGTTTATGGCCTCGTACTGTGATGCCC
CATCCCTGGAGGCATTCAGGGCCAGGCTGGATGTGGCTCTGGGCAGCCTGGGCTGCTGGTTGGCGACCCTGCACATAGCAGGGGGTTGG
AAATGGATGAGCATTGTGGGCCTTTGCAACCCAGGCCCTTCTATGATTCTGCTGTGGTGCCCAACCTGCACACAGTGCTGGAAGGAAGCAC
TGCTGCCTCGGAAACAAACCCAGCCCTTTCAGTCCAGAAAAACTCTATGGAAAGCAGCCAAAAGCAGAGAAAAACTGTGAGCCATGGGTGT
GCTTGGAATGGCAGAACCCAGAAAGTGCCCCAGGAGTGCCAGCCCTGCGCACTGCTGCTTGCAGGGCTCCTGGGGGTGGGGGGCTTTG
GGCTGTTGTTTACCATCCCATCCCCGCCGTGGGGCTCGGGATGGGGGCCCCCAGCAGCCCCAGAGCCATCGCTGCTCTGCTGCCTGAGG
ACAGATCTCTGCTCTGCCTCTGCTCCCTTTCACCTCTCCCCACCGGGCTTTGCTGTGCTGGGGATGGAGCTGCCGATGCCGACGAGGTCA
AGGCTGCCGCCATCCATCCCCATGCGCCTCCGGCCACCACTGTGGCCCCTCCTCTGTGGGGGCTGTGCACGGCTGTCCGGCGGGCGGA
AAGGGGCAGTTCCCAGGAAATTGGTTAATGAGAGACCAAAATCAACAAGCAGT**AGTGGGCAGCAGGCTGGCCGGGCCGCGCAGTGGGGA**
**TGAAGCTGCTGCTGGGCATCGCCGTGGCCGTGCTGGCGTTGGCAGACGCCGGGCAGAGCCCTCTGCAGCGGCGCGTGGTGAAGGATG**
**TGCTGGACTACTTCCACAGCCGCAGCAACGTCCAGTTCCTCTTTAGGGAGCAGTCGGTGGAAGGGGCCGTCGAGAGA**

Length upstream the initiation codon (ATG): 1352 nt ; **GC% = 57.32%**
A (19.6% 265) **C (28.25% 382)** G (29.07% 393) T (23.08% 312)

>ref|NC_092588.1|:159230096-159231299 ***Anas platyrhynchos*** isolate ZD024472 breed Pekin duck chromosome 2, IASCAAS_PekinDuck_T2T, whole genome shotgun sequence

GCCCGCCGCGGGGGCTGCTGGGAGTTGTAGTTCCCGCCCGCCCGCCCGCCACAGCACTTCCGGGTCACCCTCCCCAACCCAGGGGCGG
GCCGGAAGTAGCGCGCGGCACCATAGAGCGCGCGGCTAGAGCGGCGCTACCATAGAGTTGCCCGATGTGTGCTAGAGCGCCCCCTGCC
GGCCCCCTCAGTCCTCCCCCGTTACCCCCCCGTTAACCCCCGGTACCCCCCAGTACCCCCCAGAACCCCCCCGTTATTCCCCCATTACCC
CCCAATACCCCCTGGGTACCCCCCAGTACCCCCCCACTACTCCCCATTACCCCCTCATTGCCCCCCAGTACCCCCCAGTACCCCCCAGTA
CCCCCCAGTACTCCCCTTTACCCCCCATTACCCCCTCATTGCCCCCCAGTACCCCCCATTATTCCCCCGTTACCCCCCAATAACTCCTGGG
TGCCCCCGGGTACCCCCCCGTTATCCCCCTGTACCCCCCCGGGACCCCTCGGTACCCCCATTCCCCCCCCAGATCCCCCCCGTTATTCCC
CCATTATCCCCCAATACCTCCTGGGTACCCCCCGTTACCCCCCAGTACCTCCCCGTAACTCCCCATTACGCCCCCATTACCCCCTGGTACC
CCTTGGATACCCCCCAGTACCCCCCCATTACCCCCCGTTACCCCCCGGTACCCCCCCATTACCCCCCGTTACTCCCTGTTACCCCCCTATT
ACCCCCCACTACCCATTCGGTACCCCCCGGTACCCCCCCAATACCCCTCAGTACCCCCCATTACCCCCCGGTACCCCCCTGTTATCCCCTC
ACTACCCCCCTGCTACCCCCCCATTACCCCCCATTACTCCCCGTTACTCCCCAGTACCCCCCCACTACCCATTCGTTACCCCCCACTACCC
CCCTGTTACCCCCCATTACCCCCCAGTACCCCCCATTACCCCCCATTACCCCCCACTACCCATTTGGTACCCCCGTTACCCCCTCACTACC
CCCCCATTATCCCCATTACCCCCCCTCACTCCCCACCCCCCCCCTCCACCCCCCCTCCCCACCCCCCTTTCCCCCACCCCGTGCCCGCCG
CCCTCCCGCTCCCAACCCCCCCCCGTAACCCC**CCCGTAACCCCCCCCATGGGTGCGCCTCCTCCCGGGGGGGCGGAGCGGGGCCGTTC**
**GGGGCCGTTTGGGACCGGAGAAGAAGCAGCGGCAGCGGTGGTGGCGGTGGCGGTGGTGGCGGCGATGGGGCGGCTGCTGCTGGCCC**
**TCGCCGTGGGCTTGGTGGCCGTGGTGGCCGGTAGCCAGCCCCCCCTGCAGCGGCGCGTGGTGCGGGAGGTGCTCGAGTACTTCCACG**
**GCCGGGGCTCCGTGCACTTCCTCTTCAGGGAGCAATCCCTCGAGGGGGTGCAAGAGCGG**

Length upstream the initiation codon (ATG): 1234 nt ; **GC% = 68.31%**
A (14.59% 180) **C (52.51% 648)** G (15.8% 195) T (17.1% 211)

>ref|NC_045560.1|:c536868-535229 ***Aythya fuligula*** isolate bAytFul2 chromosome 2, bAytFul2.pri, whole genome shotgun sequence

CTGGGAGTTGTAGTTCTCGCCCGCCCGCCCGCCACAGCACTTCCGGGTCACCGCGTGACCCGCGGCGGCACCCCCCCTGCCCTCCGAG
GGGCGGGCCGGAAGTAGCGCGCGGTACCATAGAGCGCACGGCTAGAGCGGCGCTACCATCGAGTTGCCCGCTGTGTGCTAGAGCGCCC
CCTGCCGGCCCCCGCAGTCCTCCCCCGTTACCCCCCCCGGGCGGTACCGGGGGCGCCGAGCCCCTGCCCCTGCCCCTGCCCCTGCCCG
GGCGGGGGGGCGACCCCCAGTACCCCCCCGTTAACCCCCGGTACCCCCCGGTAACCCCCCCGGTACCCCCCAGTACCCCCTAGGTGCC
CCCCAGTAACCCCCAGCACCCCCCCGTTATTCCCCGGTGCCCCCCGGTACACCCCAGTACCCCCCGTTATTCCCCCATTACCCCCCCATA
CCCCCTGGGTACCCCCCGTACCCCTTTGGTACCCCCCAGAACCCCCCCGTTATTCCCCTGTTACCCCCCAATACCCCCTGGGTACCCCCC
AGTACCCCCCCAGTACTCTCCTGTTACCCCCCATTACCCCCCCATTACCCCCCAGTACCCCCAATTATTCCCCTGTTACCCCCCAATACCCC
CTGGGTACCCCCAGTTATCCCCCGTTACCCCCCCAGTACCCCTCAGTACCCCTCGGTACCCCCATTACCCCCCAGAACCCCCCCGTTATTC

CCCCGTTACCCCCCAATACCCCCTGGGTACCCCCCATTACCCCCCCCATTACCTCCCCAGTATCCCCCATTACCCCCCAGTACCCTCTGGT
ACCCCCCATTATTCCCCTGTTACCCCCCAATACCCCCTAGGTACCCCCCGGTACCCCCCCATTAACCCCTGTTACCCCCCCAGTACCTCCC
CGTTATTCCCCCATTACCCCCCAATACCCCCTGGGTACCCCCCAGTACCTCCCCGTAACTCCCCATTACATCCCCATTACCCCCTGGTACC
CCCTGGATACCCCCCGTTACCCCCCCATTACCCCCTGTTACCCTCCAGTACCCCCTAGGTACCCCCCATTACACCCACCATTACCCCCCAT
TACCCCCATTACCCCCCATTACCCCCCATTACCCCCCAGTACCCCCCACTACCCATTCGGCACCCCCAGTTACCCCCTGTTACCCCCTCCC
TACTCCCCCATTACCCCCGTTACCCCCTCACTACCCCCCATTCCCCCCCCATTACCCCCCCTCACCCCCCTCCCCACCCCAAACCCTCCCC
CTCCCCCCCCCCCCCCCCCCCCCACCCCCTCCCCACCCCCCCTTTCCCACCCCGTCCCCGCTGCCCTCTCCCTCCCAGCCCCGCTCCGT
GACCCCCCCAACCCCCCCCCCACCCCTCCCCATGGGTGCGCCTCCTCCCGGGGGGGCGGAGCGGGGGCCGTTTCGGGGCCGTTTCGG
GACCGG**AGCAGCGGTGGTGGCGGTGGCGGTGGCGGCGATGGGGCGGCTGCTGCTGGCCCTGGCCGTGGGCTTGGTGGCCGTGGCGG**
**CCGCTAGCCAGCCCCCGCTGCAGCGGCGCGTGGTGCGGGAGGTGCTCGAGTACTTCCACGGCCGGGGGAACGTGCTCTTCCTCTTCAG**
**GGAGCAATCCCTCGAGGGGGTGCTCGAGCGG**

Length upstream the initiation codon (ATG): 1474 nt ; **GC% = 69.13%**
A (14.11% 208) **C (53.12% 783)** G (16.01% 236) T (16.76% 247)

#### NanoSangerMet7301 (*Cairina moschata*)

GGCGGGGCCGGGCCGGGCGGTACAGGGGGCGCCGGGCGGGGGGGCCACGCCCCCGTTAACCCCCGATACCCCCCGGTAACCCCCCC
GGTACCCCCCCAGTACCCCCCATTACTCCCCAGTACCCCCCAGTATCCCCCGTTATTCCCCTGTTACCCCCCAATACCCCCTGGGTACCCC
CCGTTATCCGCCGGTACCCCCTGGGTACCCCCCGGTACCCCTTGGTACCCCCGTTCCCCCCCCAGAACCCCCCGTTATTCCCCCGTTACC
CCCCAATACCCCCTGGGTACCCCCCGGTACCCCCAGTACCTCCCCATAACTCCCCGTTACGCCCCCATTACCCCCTGGTACCCCTTGGATA
CCCCCTGGTACCCCCCCATCCCCCCCATTACCCCCACTACCTATTCGGTACCCCCCGTTACCCCCCCGTTACCCCCTCTCTACCCCCCCAT
TACCCCCATTACCCCCTCACTACCCCCCCAATTACCCCCCGTTACCCCCCCTCGCCCCACGCCCCACCCCAAACCCTCTCCCTTCCCCCCC
TCCCCTCCCCATCCCCTCCCCGTTTCCCCGTGCCCGTCCCGTGCCCGCTGCCCTCTCGCTCCCAGCCCCCGCCGTGACCCCCCCCCCCC
CCCCCCCGGGGGCGCCTCCTCCCGGGGGGGCGGAGCGGGGCCGTCCGGCACCGGA**GCAGCGGCGGTGGCGGTGGCGGCGATGCGG**
**CTGCTGCTGCTGGCCCTCGCCGTGGGCTTGGTGGCCGTGGCGGCCGGTAGCCAGCCCCCGCTGCAGCGGCGCGTGGTGCGGGACGTG**
**CTGGAGTACTTCCACGGCCGGGGCAGCGTGCTCTTCCTCTTCAAGGAGCACTCCCTCGAGGGGGCCGTCGAGCGG**

Length upstream the initiation codon (ATG): 708 nt ; **GC% = 72.74%**
A (11.72% 83) **C (53.81% 381)** G (18.93% 134) T (15.54% 110)
